# Repopulated Myeloid Cells Ultimately Lose Their Capacity to Intervene Against Entrenched Limbic Proteinopathy

**DOI:** 10.64898/2026.12.06.771669

**Authors:** Muslim Abbas, Pooja C. Salgar, Jani J. Coni, Jhanvi R. Jhaveri, Victoria G. Mistretta, Benjamin G. Lochie, Lingxiao Lu, Reese E. Landes, Kelli T. Jancay, Vivek S. Basudkar, Vivek R. Singh, Lauren A. O’Donnell, Jun Chen, Kelvin C. Luk, Xiaoming Hu, Rehana K. Leak

**Author notes:** Correspondence Rehana K. Leak, Ph.D. 418C Mellon Hall 913 Bluff Street Graduate School of Pharmaceutical Sciences Duquesne University Pittsburgh, PA 15219.

## Abstract

**Background:** Transient CSF1R antagonism depletes mononuclear phagocytes followed by repopulation/rejuvenation of myeloid cells, including microglia. However, it is unclear if boosting microgliogenesis serves as a therapeutic intervention when initiated *after* neurological deficits appear in animal models. The objective was to evaluate transient CSF1R inhibition with PLX5622 after behavior deficits and proteinopathic aggregates emerge in the preformed fibril (PFF) model of limbic alpha-synucleinopathy.

**Methods:** Control or PLX5622 chow was fed for 12 days to 13-month-old mice, five months following PBS or PFF infusions in the caudal olfactory bulb. Six weeks or five months after drug withdrawal, brains were harvested for microscopic, biochemical, flow-cytometric, and Sholl analyses. Published single-cell RNA-seq datasets on murine PLX5622 treatment or human alpha-synucleinopathies were reanalyzed for markers of senescence. Based on that analysis, human and murine olfactory bulb samples were probed for the lysosomal damage marker, galectin-3.

**Results:** Inclusions harboring phosphorylated alpha-synuclein or the autophagy adaptor p62 in PFF mice were diminished six weeks after PLX5622 withdrawal. However, repopulated Iba1+ cells displayed thicker, less complex ramifications, and the beneficial effects of PLX5622 in PFF mice faded five months after withdrawal, by 18.5 months of age. Transient PLX5622 exposure failed to boost Tmem119+ cell engulfment of PFFs or suppress the PFF-induced biochemical insolubility of alpha-synuclein and p62. By 18.5 months of age, PFF infusions elicited neurotoxicity in PLX5622-fed mice. Reanalysis of single-cell RNA-sequencing data in PLX5622-fed mice suggested upregulation of select senescence transcripts (*e.g.*, *Cdkn1a*, *Cdkn2a*) within microglia. In human single-cell RNA-sequencing data, Parkinson’s disease also upregulated senescence transcripts in microglia. Bulk RNA-sequencing of human olfactory bulbs revealed correlations between *LGALS3* transcripts encoding galectin-3 and markers of autophagy and senescence. In olfactory bulb extracts, patients with Lewy body disease displayed a tendency toward upregulation of galectin-3 protein. Ectopic, fluorescent PFFs and endogenous (phosphorylated) alpha-synuclein aggregates both colocalized with galectin-3 in murine myeloid cells. However, PLX5622 treatment failed to suppress the PFF-induced surge in Iba1+ cells housing galectin-3.

**Conclusion:** Myelodepletion/repletion is a short-lived intervention after alpha-synucleinopathy becomes engrained in the limbic forebrain, rendering the dysmorphic microglia/macrophages unable to sustain proteostasis with aging and/or the passage of time.

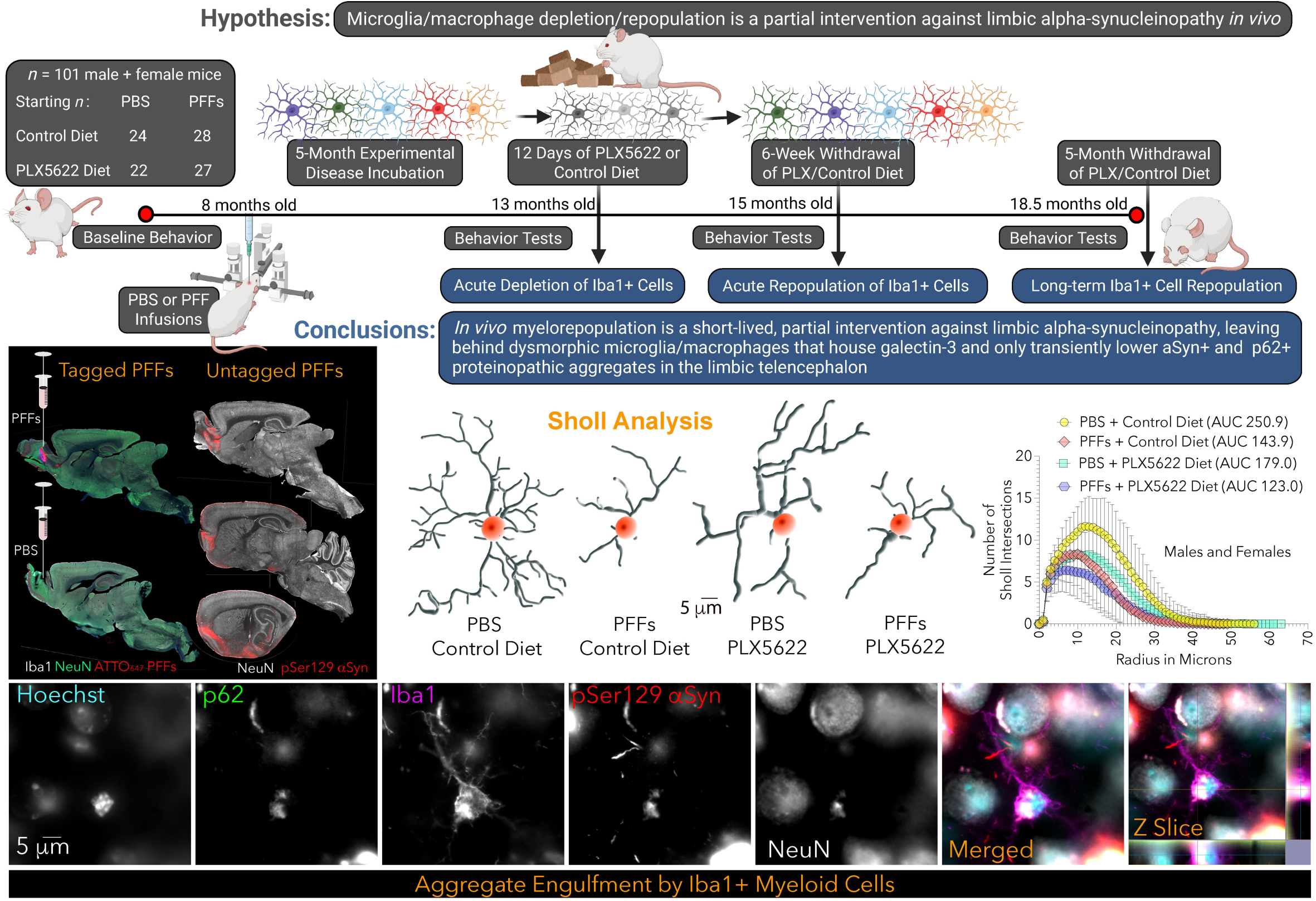

## Introduction

Microglia are the most abundant immune cells residing in the central nervous system,^1^ with critical roles in antigen presentation, cytokine secretion, sculpture of synaptic circuitry, and engulfment of debris.^2–7^ Among the glial compartments, microglia are particularly sensitive to neurological disease.^8^ However, it is still debated whether microglia decelerate or accelerate neurodegenerative diseases, or if they exert no *net* effect.^7,9–17^ Lewy body disorders are associated with reactive microglia, and rodent models of α-synuclein (αSyn) overexpression or aggregation intensify signs of microglial reactivity.^18,19^ In Parkinson’s disease, neurons and microglia both house αSyn in the anterior olfactory nuclei (AON) of the human olfactory bulb (OB).^20^ As the hallmark inclusions in Lewy body disease are of neuronal origin, these histologic data suggest that human OB microglia can engulf αSyn aggregates. Preclinical models support this interpretation, as neurons have been observed to release αSyn into the extracellular space to stimulate toll-like receptors on microglia,^21,22^ which may then engulf and digest αSyn.^23,24^ On the other hand, microglia are not able to fully intercept and prevent the spread of αSyn aggregates in Lewy body disease. Thus, functional saturation of the microglial niche could permit the escape of αSyn aggregates from anterior olfactory structures into caudal aspects of the limbic telencephalon (piriform and entorhinal cortices, cortical amygdalae, and hippocampi), thereby inducing nonmotor deficits in memory and affect.^25–33^ To avoid this fate, the objective of the present study was to jumpstart microgliogenesis *after* behavior deficits surface in an animal model of limbic-centered α-synucleinopathy. As patients do not typically seek treatment until neurological deficits emerge and they gain awareness of the underlying physical condition, the identification of pharmacologic interventions is as important as recommending disease-preventing strategies.

Pharmacologic antagonism of the colony-stimulating factor 1 receptor (CSF1R) is frequently used to partially deplete myeloid cells (microglia and macrophages) from the central nervous system, whereas withdrawal permits vigorous proliferation of remaining myeloid cells.^34–39^ Many models of neurologic diseases are therefore alleviated by withdrawal of pharmacologic CSF1R blockade, and the ensuing repopulation of microglia is believed to rejuvenate the aging nervous system.^34,35,37,38,40–49^ However, most studies have not evaluated the therapeutic potential of CSF1R blockade after behavior deficits arise and histopathological hallmarks become engrained in animal models of neurologic disease. For example, we administered the orally bioavailable CSF1R antagonist PLX5622 as prophylaxis for 14 days to 18-month-old mice, having commenced the dietary treatment seven days *before* infusing preformed fibrils (PFFs) made of αSyn into the OB/AON.^50^ Seven weeks after drug withdrawal, we noted ∼85 % reduction of αSyn aggregates in males.^50^ In that study, mice were followed for a short duration, to avoid the age-related attrition of older mice after PFF infusions (see Figure 1c in Mason *et al.*^51^). To address these gaps, the present study tested if depleting and repopulating myeloid cells with transient PLX5622 exposure rescues mice for the long term—after α-synucleinopathic lesions appear in the limbic forebrain. We hypothesized that (i) transient PLX5622 partially alleviates limbic α-synucleinopathy even when delivered *as late as* five months after PFFs, and (ii) the improvement in proteostatic handling lasts for *at least* five months after drug withdrawal, until the mice reach 18.5 months of age.

**Figure 1:**
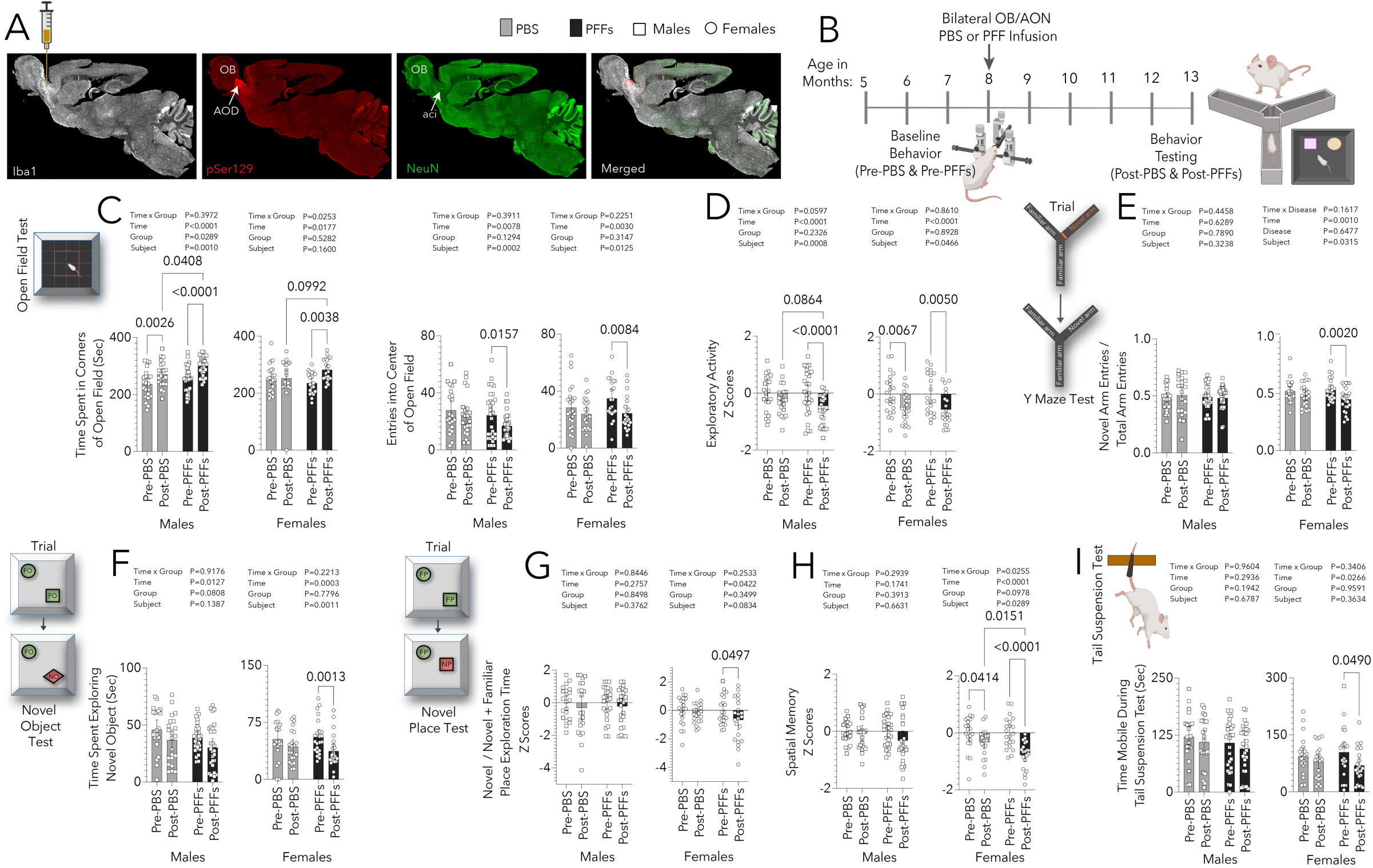
Behavior Testing Before and After PFF Infusions. Nontransgenic, genetically outbred CD1 mice of both sexes were infused bilaterally in the OB/AON with 5 μg PFFs in 1 μL PBS or an equivalent volume of PBS at eight months of age. Behavior tests were performed starting three months before infusing PBS/PFFs and four or five months thereafter. The time between the surgery and the specific test was kept constant across animals. The starting *n* was 101 mice. For premature deaths and exclusion criteria, see Methods and **Table S1**. The final behavior *n* thus equaled 20-22 PBS males, 25-29 PFF males, 21-23 PBS females, and 21-24 PFF females. (**A**) The stereotaxic infusion epicenter was verified with immunostaining for microglia (Iba1), Lewy-like pathology (pSer129 αSyn; rabbit mAb EPY1536Y), and neuronal nuclei (NeuN) four weeks after surgery, in mice used for surgical practice. (**B**) Timeline of the behavior testing. (**C**) Time spent in the corners and the number of entries into the center of an open arena. (**D**) Integrative *z* scores were calculated for exploratory activity in the open field test and Y-maze forced alternation test. (**E**) Number of entries into the novel arm, as a function of total arm entries in the Y maze. (**F**) Time spent exploring an unfamiliar object in the novel object recognition test, 24 hours after the familiarization trial. (**G**) *Z* scores of novel place exploration ratio and (**H**) integrative *z* scores for spatial reference memory were calculated from novel place and novel object recognition tests and forced alternations in the Y maze (see Methods). (**I**) Time spent mobile during the tail suspension test. Data were analyzed by repeated measures, two-way ANOVA/Bonferroni and graphed as scatterplot bar graphs with means ± 95% confidence intervals. *p* values ≤ 0.1000 are shown and the alpha threshold for statistical significance equaled 0.0500. **Figures S1-S2** show the full ANOVA tables on all raw and ratio behavior data, along with sums of squares and degrees of freedom. BioRender illustrations were used with permission in **B** and **I**. Intrabulbar anterior commissure, aci; dorsal subdivision of anterior olfactory nucleus, AOD; olfactory bulb, OB.

After PFF infusions in the murine OB/AON, αSyn aggregates emerge in an arc along the ventral paleo- and archicortices, as we have shown in wildtype CD1 mice,^50–54^ wildtype Sprague-Dawley rats,^55^ and wildtype or *shiverer* C57BL/6J mice.^56^ Similarly, PFF infusions in the primate OB seed predominantly limbic Lewy-like pathology.^57^ PFF-induced aggregates in our *in vivo* model stain for phosphorylated αSyn (pSer129) and ubiquitin, bind the amyloid dye Proteostat, and are insoluble in the nonionic surfactant Triton X100.^50–54,56^ By four to six weeks after PFF infusions, characteristic skein-like aggregates become relatively dense in the AON complex, where pSer129 αSyn+ signal is higher than baseline staining in the adjacent OB (see Figures 7b of Clark *et al.*^56^ and Figure 10a of Mason *et al.*^51^) or in the AON of PBS mice. This selective vulnerability of the AON to Lewy-related pathologies vis-à-vis the OB is also evident in humans (*e.g.*, Fig. 3a,e of^58^ and^59–63^). In our *in vivo* model, however, neuron loss is absent or modest in 16 brain regions, as late as 6 or 10.5 months after PFF exposure.^51^ Thus, we believe that protein aggregation (perhaps in combination with mild neuronal atrophy or degeneration) drives the modest behavior deficits in this model, via toxic gain or loss of function of αSyn while it oligomerizes and precipitates into filamentous assemblies. Notably, human neurodegeneration does not need to be severe (∼30 %) before the early motor deficits of Parkinson’s disease are expressed.^64^ These features of our model thus offered the advantage of testing if PLX5622 intercedes against Lewy-like pathologies *after* α-synucleinopathic lesions and behavior deficits emerge—without severe, irreversible neurodegeneration.

## Materials and Methods

### Animals and Treatment Groups

The genetically outbred, nontransgenic CD1 mouse stock, which has similar patterns of genetic variability as wild-caught mice,^65^ was used in the present study. Mice of both sexes were bred in the Duquesne University vivarium but refreshed at regular intervals with CD1 male breeders from Charles River (Wilmington, MA) to prevent in-house genetic drift in the offspring used here. Male mice were housed singly to avoid the notable aggression in CD1 mice,^66^ whereas female mice were housed in groups of two to four per cage. Mice were given *ad libitum* access to food and water and housed in a 12-hour light/dark cycle. Procedures were performed after obtaining approval from the IACUC committee at Duquesne University.

We performed baseline behavior testing on a total of 101 mice (53 male and 48 female mice) that were randomized them into the following groups: PBS/control diet (24 total; 12 male and 12 female), PFF/control diet (28 total; 15 male and 13 female), PBS/PLX5622 (22 total; 11 male and 11 female), PFF/PLX5622 (27 total; 15 male and 12 female). **Table S1** shows a flowchart of the experimental timeline and exclusions due to untimely deaths. Additional exclusion criteria are described under Statistical Analyses.

### PFF Preparation

Recombinant, wild-type mouse αSyn monomers and PFFs were synthesized in the Luk lab at the University of Pennsylvania, as described.^67–69^ These PFFs contain, on average, 0.11 picograms of lipopolysaccharides per microgram protein (Recombinant Factor C test, Lonza). For flow cytometric analyses of PFF engulfment capacities, we used ATTO_647_ fluorescent dye-conjugated PFFs from StressMarq (SPR-324-A647N), as before.^56^ Untagged and ATTO-tagged PFFs were sonicated in a water bath (Branson Ultrasonics Corporation, M1800) in 0.5 mL tubes for one hour prior to infusions, as described.^52,54,70^ Using our sonication protocol, PFFs are shortened to 35.2 nm as the median length and 39.8 nm as the average length (calculated from transmission electron micrographs in Figure 3 of our prior report^54^).

### Stereotaxic Brain Surgeries

Male (*n* = 30) and female (*n* = 25) mice were bilaterally infused with 5 µg PFFs in 1 µL of phosphate-buffered saline (PBS) under 2.5 to 3 % isoflurane anesthesia. Forty-five mice (22 males and 23 females) were infused in parallel with an equivalent volume of PBS. After stabilizing the skull in the stereotaxic frame (Kopf Instruments), a small scalp incision was made to expose the skull. Coordinates to target the bulbar anterior olfactory nucleus (OB/AON) were positioned at +4.0 mm anteroposterior, ±1.0 mm mediolateral, and −3.0 mm ventral to Bregma (from top of the skull rather than dura mater). These coordinates were empirically determined after consulting Franklin and Paxinos’ stereotaxic atlas, which describes the genetically inbred, C57BL/6J mouse strain, weighing 26 to 35 grams at three months of age.^71^

The skull was drilled at the marked coordinates with a handheld micromotor (Stoelting, 51449). Infusates were delivered using a gastight syringe (Hamilton Company, 80085) attached to a motorized injection pump (Stoelting, 53311) at a rate of 0.25 µL per minute. A three-minute rest period was implemented prior to needle retraction, to minimize ascending diffusion of the infusate.

In a separate, sex-balanced cohort of forty CD1 mice (four months old), fluorescent ATTO_647_PFFs (0.53 µg in 1 µL) or an equivalent volume of PBS were infused bilaterally in the OB/AON at the abovementioned stereotaxic coordinates, as well as in ventral and posterior subdivisions of the AON, at +2.5 mm anteroposterior, ±1.0 mm mediolateral, and −4.0 mm ventral from Bregma, for flow cytometric analyses of PFF engulfment capacity (PBS + control diet *n* =12; ATTO-PFFs + control diet *n* = 14; ATTO-PFFs + PLX5622 *n* = 14).

Two additional CD1 cohorts (*n* = 4 PBS and 4 PFF sex-balanced mice at three months of age and *n* = 8 PFF-infused female mice at thirteen months of age) were used to practice precise stereotaxic surgeries and test galectin-3 immunoreactivity in aggregate-engulfing myeloid cells. The three-month-old males were infused bilaterally, as described above, in the OB/AON with 0.26 µg ATTO_647_ PFFs in 1 µL PBS or with 1 µL PBS and euthanized 72 hours later (used in **Figures 10A** and **10Bi-ii**). The 13-month-old mice were infused in the OB/AON with 5 µg (untagged) PFFs in 1 µL PBS and euthanized four weeks later (used in **Figure 10C-D**). Buprenorphine was injected subcutaneously at the end of each surgery, and lidocaine was applied to the incision site for the following three days.

### Behavior Testing

Behavior tests related to baseline levels of anxiety, affect, and cognition were conducted starting three months before stereotaxic surgeries. Behavior tests were repeated at three timepoints: (i) between four and five months after PBS or PFF infusions (*i.e.*, prior to myeloid cell depletion with 12 days of dietary PLX5622 administration), (ii) five to six weeks after PLX5622 withdrawal (acute repopulation stage), and (iii) four to five months after PLX5622 withdrawal (long-term repopulation stage). For consistency, all behavior tests were performed on individual mice in the same sequence and timeframe for each specific test following the brain surgeries. All mice were acclimatized to the testing environs for 30 minutes before commencing the tests. The following behavior tests were prerecorded using an overhead camera and analyzed with ANYmaze software in a blinded manner (Stoelting, Version 7.4):

#### Open Field Test

The open field test was performed as described.^56^ In this test, thigmotaxis and anxiety-like behavior are calculated by avoidance of exploration of the center of an open arena.^72–76^ Briefly, each mouse was placed in the center of the field (2 ft. length × 2 ft. width × 1.5 ft. height) for eight minutes. Anxiety-related and hyperactive behaviors were analyzed by measuring the distance traveled, speed, and time spent in the corner and central squares (the central area is 888.6 cm^2^) in ANY-maze. Between tests, the arena was cleaned with Quatricide disinfectant, followed by 70 % ethanol and then water to disperse odors.

#### Y Maze Forced Alternation Test

Spatial reference memory was tested by entries made into and the time spent exploring a previously-blocked arm of a Y maze.^77,78^ Working memory was tested by spontaneous alternations in all three arms.^77,79^ In the five-minute trial, the mouse was placed in the corner of one arm of the maze (each arm is 35 cm long × 6 cm wide × 26 cm high), while facing the wall. The mouse was allowed to explore two arms of the maze, while the third arm was blocked. After a 30-minute rest period, mice were retested for five minutes in the Y maze, with all arms open. The latency, time spent, and entries in the novel and familiar arms were analyzed in ANY-maze. Additionally, we also analyzed the time spent by mice in the center area of the Y maze. Novel arm entries were calculated as a fraction of total arm entries, to control for differences in spontaneous locomotion.

#### Novel Object and Novel Place Recognition Tests

These spatial memory tests were also adapted from our prior work.^51^ Preference for exploration of a newly encountered, non-appetitive object (or place) was measured as a fraction of total exploration of novel plus familiar objects (or places).^80,81^ The test was performed in three trials for three consecutive days. On the first day, mice were placed in the testing arena with two similar objects (two acrylic cups of the same design) for 15 minutes, during the familiarization phase. For long-term memory retrieval, mice were placed on the following day in the same arena, with one familiar and one novel object (a cup of different shape, size, and texture) for five minutes. For novel place recognition, mice were placed in the same arena for five minutes on the third day, with two familiar objects, one of which was affixed at a novel location. The time spent exploring novel objects and places, and the total exploration time, were analyzed in ANY-maze. Mice were scored as exploring the object or place if both the head and body entered the novel object or place zone (defined as within 700 cm^2^ of the novel object or within 350 cm^2^ of the novel place). Exploration ratios were calculated with the following formula: (time spent exploring novel object or place) / (total exploration time). The denominator was defined as the time spent exploring both the novel object (or place) *and* the familiar object (or place).

#### Tail Suspension Test

For assessment of depressive-like behavior, mice were subjected to the tail suspension test,^82,83^ in which mice were suspended in the air for six minutes, four centimeters above the ground. The tail was covered with a small plastic tube (to prevent the mouse from clinging to the tail to pull itself up) and attached to a 17 cm-long adhesive tape, which was then affixed to a bar (8.3 cm) extending horizontally from a vertical rod. The setup was surrounded by black walls to avoid distractions. During the test, no part of the mouse could reach the walls or rod. Mobility and immobility times and the number of immobile and mobile episodes were recorded using standard sensitivity settings in ANY-maze. This setting is recommended by Stoelting to detect high-frequency movements and exclude low-frequency movements (*e.g.*, swinging, drifting).

### *Z* Scoring

*Z* scores were calculated as described,^84^ using the following formula: *z* score = (value for individual mouse − average value of the control group) / (standard deviation of the control group). In these calculations, the sex-matched baseline (Pre-PBS and Pre-PFF) group for PBS or PFF mice was designated as the control group.

For exploratory activity *z* scores, individual scores were calculated for the number of central area entries and the time spent in the central area of the open field, and the time spent in the central area of the Y maze (where the mouse is not surrounded by walls). The average of these three parameters was defined as the integrated exploratory activity **Figures 1D/S2F**, based on Guilloux *et al.*^84^ Similarly, for spatial memory, individual *z* scores were calculated for the novel place exploration ratio, time spent exploring the novel object, and the number of entries into the novel arm as a fraction of total arm entries in the Y maze. The average of these latter three parameters was defined as spatial memory in **Figures 1H/S2E**.

### Peroral Delivery of the CSF1R Antagonist

The orally bioavailable^47^ colony-stimulating factor 1 receptor (CSF1R) blocker, PLX5622, was purchased from Chemgood, LLC., and incorporated into the AIN-76 diet by Research Diet, Inc., at 1200 mg/kg chow. Five months after PFF/PBS infusions, PLX5622 chow was administered *ad libitum* for 12 consecutive days. The control groups were given the control AIN-76 diet without PLX5622. On the 12th day of administration, 24 mice were euthanized (*n* = 6 sex- and age-balanced mice per group), and six weeks after withdrawal of PLX5622, another 24 mice were euthanized (*n* = 6 sex- and age-balanced mice per group). The remaining 46 mice were euthanized five months after withdrawal of PLX5622 for the long-term repopulation study (**Table S1**). Changes in bodyweight over time are graphed in **Figure S12G**.

For flow cytometric analyses of ATTO_647_ PFF engulfment by microglia, mice were administered control diet or 1200 ppm PLX5622 chow *ad libitum* for 12 consecutive days. Six weeks after PLX5622 withdrawal, mice were infused with ATTO_647_ PFFs, as described above, and euthanized on the following day, as detailed below.

### Cardiac Perfusions, Microdissections, and Tissue Harvest

All mice were perfused through the left ventricle of the heart with ice-cold normal saline containing heparin (20 U/mL, Sigma-Aldrich, H3393-250KU). The brain was extracted along with the OB and bisected along the midline. Within five minutes following termination of the perfusion, the left hemisphere was immersed in 4 % formaldehyde in 0.1 M phosphate buffer (pH 7.4) for 10 days, followed by 30 % sucrose in 10 mM PBS for a minimum of two days. The left hemisphere was then sliced into 40-micron sagittal sections on a freezing, sliding microtome (Rankin, Model 680) and stored at −20 °C in cryoprotectant.^85^

The OB/AON and the piriform cortex and amygdala were dissected from the right hemisphere within five minutes following termination of the ice-cold saline perfusion, frozen on dry ice, and stored at −80 °C. Tissue dissections were thawed, weighed, and sonicated in lysis buffer containing 1% Triton X100 (Cell Signaling Technology, 9803S), 1% protease inhibitor (Sigma-Aldrich, P8340), 1 mM phenylmethylsulfonyl fluoride (Sigma-Aldrich, P7626), and phosphatase inhibitor cocktail (2 mM imidazole, 1 mM sodium fluoride, and 1 mM sodium orthovanadate) at the following volume/weight ratios: 20 µL buffer for every milligram of OB/AON tissues and 25 µL buffer per milligram piriform cortex plus amygdala tissues. Tissues were homogenized with a probe sonicator with one second on and one second off, 20-30 repetitions (Misonix Inc., Model XL 2020), as described.^56^

### Sequential Extraction of Triton X100-Insoluble Fraction

First, 300 µL of unprepped lysates of the piriform cortex plus amygdala or the OB/AON (see above) were diluted in 500 µL of cell lysis buffer containing 1 % Triton X100, 1 % protease inhibitor, 1 mM phenylmethylsulfonyl fluoride, and phosphatase inhibitor cocktail (2 mM imidazole, 1 mM sodium fluoride, and 1 mM sodium orthovanadate) in Tris-buffered saline (TBS; pH 7.4). This diluted lysate was ultracentrifuged (Sorvall mX 120+ Micro-Ultracentrifuge with the S55-A2 fixed angle rotor; Thermo Fisher Scientific, 45865) at 100,000 *× g* for 30 minutes (acceleration: 9, deceleration: 9).

The supernatant was collected as the soluble fraction, and the Triton X100-insoluble pellet was resuspended in 800 µL of the same lysis buffer and rehomogenized with the aforementioned Misonix sonicator. The resulting suspension was recentrifuged at 100,000 *× g* for 30 minutes, and the supernatant was collected as the wash fraction. The insoluble pellet was then resuspended and homogenized in the same cell lysis buffer with 2 % sodium dodecyl sulfate (SDS) and designated as the Triton X100-insoluble fraction.

Protein concentrations were calculated by the Nanodrop One C spectrophotometer (Model NanoDrop One C, Thermo Fisher Scientific), to prepare equivalent concentrations of total protein for the immunoblotting procedures described below.

### SDS-PAGE and Immunoblotting

β-mercaptoethanol was added to Laemmli buffer (BioRad, 1610747) or protein loading buffer (LICOR, 928-40004) at a 1:9 ratio, and the latter mixture was then added to homogenized tissue lysates (all at equivalent protein concentrations, see above) at a volume/volume ratio of 1:3. Lysates with equivalent protein concentrations were loaded in identical volumes per lane onto 10 or 12 % acrylamide gels and run at 75 volts through the stacking gel and at 100 volts through the resolving gel. Insoluble and soluble fraction lysates were run at 75 volts throughout both gel fractions. Proteins were transferred to PVDF-FL membranes (IPFL0010, Millipore) at 0.17 amperes for one hour. After air-drying the membranes, the REVERT 700 Total Protein Stain (LICOR Biosciences, 926-11011) was applied for 90 seconds. Membranes were washed twice for 30 seconds each, and the Total Protein stain was scanned on an Odyssey M imager (LICOR Biosciences). The Total Protein stain was then removed from the PVDF-FL blots with 0.1 M sodium hydroxide and 30 % methanol in distilled water for 11 minutes. For probing αSyn, membranes were fixed in a fixative solution (0.01 % glutaraldehyde and 4 % formaldehyde in TBS) for 15 minutes on a rocker, before applying the REVERT 700 Total Protein Stain, as above.

After destaining, membranes were washed in TBS and then incubated in LICOR TBS-block solution (LICOR Biosciences, 927-60001) for one hour at room temperature. Primary antibody incubations were performed overnight on a rocker at 4 °C, and secondary antibody incubations were performed on the following day for one hour at room temperature. Antibody solutions were prepared as one part TBS in three parts of LICOR TBS-block solution, with 0.1 % Tween-20 (Research Products International, P20370). Antibody details are in **Table S2**. Membranes were washed thrice for ten minutes each in the TBS-Tween (TBS-T) solution after primary and secondary antibody incubations.

Membranes were rescanned on the Odyssey M imager, and fluorescent bands were quantified using Empiria Studio (Version 2.2; LICOR) or Image Studio (Version 5.2; LICOR). All results shown are expressed as a fraction of the Total Protein stain to control for minor loading variations across lanes.

Immunoblotting was used to analyze levels of pSer129 αSyn and pan αSyn in Triton X100-insoluble fractions of the piriform cortex plus amygdala, in separate two-way ANOVAs for each of the three stages (**Fig. 2C-D/S3E-I**, **5B/S10A-F**, **S17A, 8C-E/S20**). All samples from the three stages were rerun together for three-way ANOVAs (**Fig. 5F/S15B** and **8F/S15A**). For the soluble αSyn fraction, blots are shown for male mice of all three stages, but the quantification is only shown for the acute repopulation stage (**Fig. S17B**), due to high variation, low sample size, and no changes with PLX5622.

**Figure 2:**
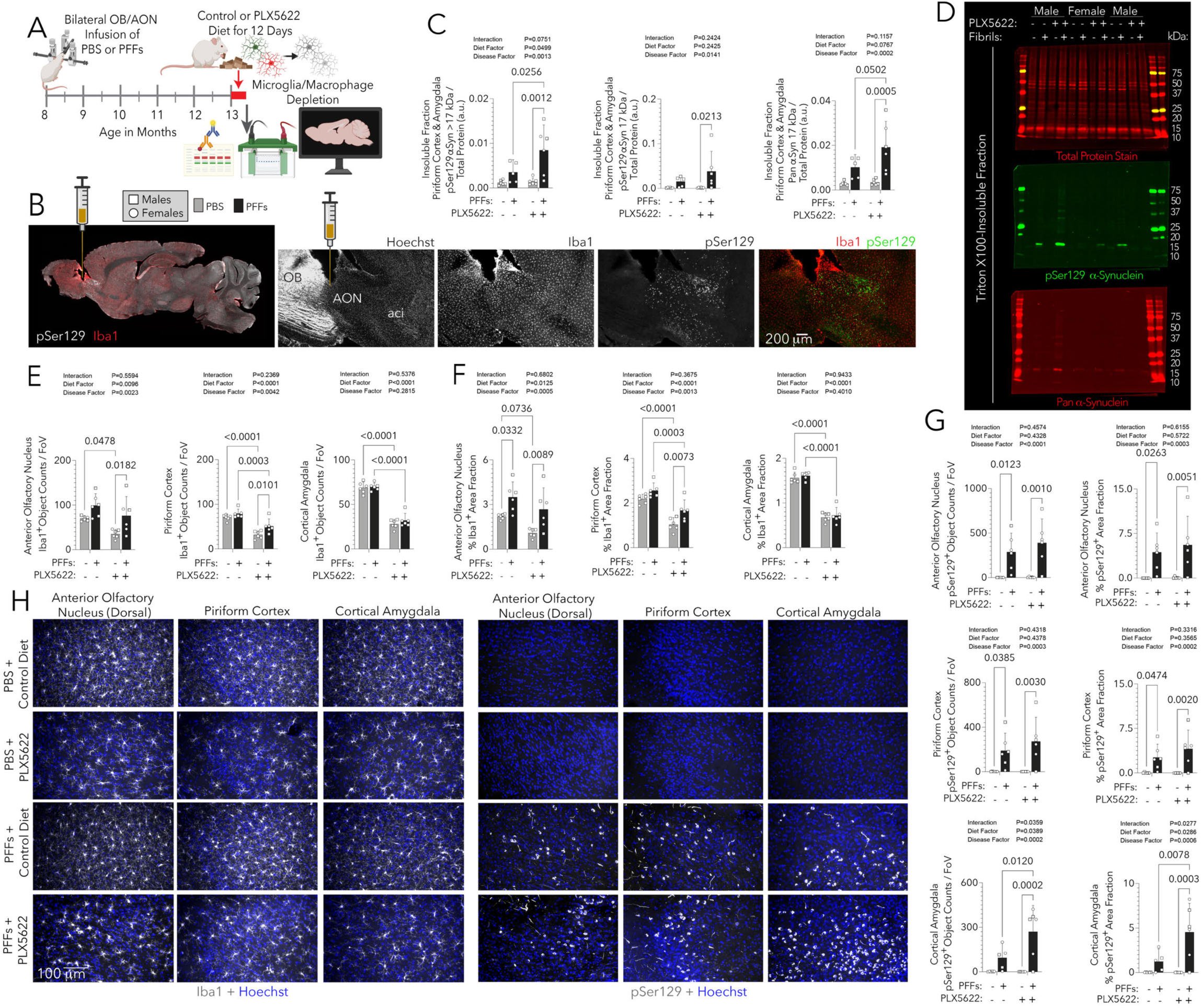
Twelve Days of Microglia/Macrophage Depletion Initiated Five Months After PFF Infusions Acutely Worsen α-Synucleinopathy. CD1 mice were bilaterally infused in the OB/AON with 5 μg PFFs in 1 μL PBS or 1 μL PBS. Five months later, mice were fed control or PLX5622 (1200 ppm) chow for 12 days and euthanized immediately thereafter (*n* = 6 sex-balanced mice per group out of 24 total; timeline in **A**), at 13.5 months of age. For premature deaths and exclusion criteria, see Methods and **Table S1**. (**B**) Sagittal brain sections were stained for phosphorylated (pSer129; rabbit mAb EPY1536Y) αSyn, microglia (Iba1), and all nuclei (Hoechst). (**C-D**) Ultracentrifugation and sequential extraction of insoluble αSyn in piriform cortex and cortical amygdala tissues, followed by SDS-PAGE and immunoblotting with antibodies against pSer129 αSyn (rabbit mAb EPY1536Y) and pan αSyn (mouse Clone Syn1). The signal of the ∼17 kDa band and bands of higher molecular mass were measured separately and expressed as a fraction of the loading control (REVERT Total Protein; all immunoblots of this run are in **Figure S3**). (**E-H**) Images captured at the same camera and software settings on an Olympus IX73 microscope were subjected to Deep Learning (cellSens Dimension; Olympus/Evident) to measure Hoechst+, pSer129 αSyn+ (mAb EPY1536Y), and Iba1+ cellular object counts and % area fractions per 20× field of view (FoV) in three sections/mouse, in the dorsal subdivisions of the AON, the piriform cortex, and the posteromedial cortical amygdala (27 images per mouse). Representative images of Iba1+ or pSer129+ objects (grayscale) were merged with a pan-nuclear stain (Hoechst; pseudocolored blue) in panel **H**. Data were analyzed by two-way ANOVA/Bonferroni and graphed as scatterplot bar graphs with means ± 95% confidence intervals. *p* values ≤ 0.1000 are shown and the alpha threshold for statistical significance equaled 0.0500. Full ANOVA tables with sums of squares and degrees of freedom are in **Figures S3-S5**. Intrabulbar anterior commissure, aci; anterior olfactory nucleus, AON; olfactory bulb, OB.

### Immunohistochemistry

Sagittal sections of the left hemisphere were removed from cryoprotectant and washed thrice using 0.01 % Triton X100 in 10 mM PBS (pH 7.4; PBS-T). Antigen retrieval^86^ was performed in 10 mM sodium citrate buffer (pH 8.5) for 15 minutes at 83 °C. Sections were washed six times for three minutes each in 10 mM PBS and then incubated in LICOR PBS-block solution (LICOR; 927-70001) for one hour on a rocker. Primary antibodies were diluted in one part 10 mM PBS and three parts LICOR PBS block solution with 0.3 % Triton X100, overnight at 4° C on a rocker. The following day, secondary antibodies and Hoechst 33258 (3.33 µg bisbenzimide/mL; Sigma-Aldrich, B1155) were added to the same diluent and applied to the tissue slices after three 10-minute washes with PBS-T. The sections were incubated in the latter solution at room temperature for one hour on a rocker and then washed three times with PBS-T for ten minutes each, mounted on glass slides, and coverslipped with Krystalon (Sigma-Aldrich, 64969-71). For every immunostaining run, negative controls were exposed to all the same solutions without any primary antibodies, to visualize background binding by the secondary antibodies. Antibody details are in **Table S2**.

### Microscopy and Image Analysis

All immunostained tissue-mounted slides were scanned on the Odyssey M (LICOR Biosciences) at five-micron resolution. For higher magnification, we used an epifluorescence IX73 or IX83 microscope (Evident/Olympus) with a Hamamatsu Orca-Spark (12-bit) or Orca-Flash (16-bit) digital CMOS camera, respectively. Images or *z* stacks were acquired using 4×, 20×, 40×, or 100*×* (oil) objectives through the DAPI, GFP, RFP, Cy5, and Cy7 filters. The 800 nm/Cy7 channel was visualized with an X-Cite Xylis light source (Excelitas Technology, XT720S). Exposure times and all camera, light source, and software settings were kept constant across experimental groups; similarly, when images were exported as TIFFs, intensity scaling settings were kept consistent across groups. Additional z-stack confocal images were acquired using a Ti_2_ Eclipse inverted A1r confocal microscope with a Nikon A1plus camera, using 20×, 40× (oil), or 60× (oil) objectives through the DAPI, FITC, TRITC, and Cy5 filters, while maintaining constant gain and LUTs settings across groups.

For morphometric analysis of Iba1+ objects, we acquired three confocal z stacks per mouse (72 in total), centered in the dorsal subdivisions of the AON (designated as the AOD), under oil immersion at 40*×*. The confocal z stacks were captured at a step size of 0.5 microns through the entire tissue thickness (∼9 to10 microns following complete tissue drying and coverslipping in Krystalon). Z stacks were then analyzed in Imaris (Version 10.2.0, Oxford Instruments) using the filament option. Eight microglia containing a full Hoechst+ nucleus in the center of the field of view were analyzed in each z stack (8 microglia *×* 3 z stacks per mouse *×* 24 mice *=* 576 total) in Imaris. All microglia were analyzed individually, by selecting a region of interest with microglial somata in the center. Using the filament option, the tree autopath algorithm was selected, and a starting point was generated from the microglial somata. The thinnest diameter of the processes was fixed at 0.8 µm to avoid the creation of false loops. The Imaris software generated seed points on the processes according to the seed point threshold, which was consistently kept in the same range for all microglia. Incorrect or non-connecting seed points were removed manually by focusing up and down through z stacks. The machine learning option in Imaris was not used, as the manually checked seed points were found to be more accurate. All data were exported, including Sholl intersections crossed at one-micron intervals. **Figure S14** includes our analyses of individual Iba1+ cells, where each cell is the statistical unit, because this method is traditional in the literature. However, our interpretations emphasize figures illustrating average values per mouse, such that each statistical unit is an individual mouse as the *independent* biological replicate—not an individual cell.

To quantify Hoechst+, NeuN+, Iba1+, pSer129 αSyn+, and p62+ objects, three 20*×* images were acquired per anatomical site for each animal (3084 images in total), by two blinded observers. Regional boundaries were identified with the stereotaxic brain atlas,^71^ using cytoarchitectonic details such as cellular packing densities and the shapes of white matter tracts. Images were centered in the following brain regions: (i) Dorsal subdivisions of the AON (defined by Franklin and Paxinos^71^ as the AOD and AOE in plates 108-112, located ∼0.84 mm to 1.32 mm lateral to midline), (ii) piriform or primary olfactory cortex (sagittal plates 127-132, located ∼3.12 mm to 3.72 mm lateral to midline), (iii) posteromedial cortical amygdala (PMCo in sagittal plates 120-127, located ∼2.28 mm to 3.12 mm lateral to midline), and (iv) CA1 of the ventral hippocampus (sagittal plates 127-130, located ∼3.12 mm to 3.44 mm lateral to midline).

Following our previous protocol,^50,56^ cellular object quantification was performed with TruAI^TM^ Deep Learning in cellSens Dimension software (Evident/Olympus, V 4.2.1). Neural networks were trained for each marker by tracing target objects in six to ten representative images across each cohort, purposefully including batches stained on different days, to account for changes in baseline/background staining intensities. The hand-annotated images were used to train the Neural Network to identify each marker and create a similarity index. When similarity indices reached between 0.70 and 0.93 after a minimum of 5000 iterations, that Neural Network was applied to new images (*i.e.*, in addition to the original training images) for validation by a human observer. After the accuracy of each Neural Network was confirmed, all images were processed in batch mode, using the cellSens software to generate an .xlsx file for each image. The object counts per field of view, average size, % area fraction, and mean gray (fluorescence) intensity were analyzed. Average values for all parameters across the three images per animal were consolidated into a single .xlsx file using the following script in R (Version 2024.12.1+563): https://github.com/RachelClarkDUQ/RC_Cuprizone-Shiverer-Paper?tab=readme-ov-file#rc_cuprizone-shiverer-paper). For the NeuN marker, we divided cells into five-micron bucket sizes for each mouse with another R script (at the same GitHub link as above). Object counts per field of view were thus plotted in frequency distributions as a function of object areas in square microns, and areas under the curve (AUC) were calculated.

Galectin-3 and Iba1 colabeling was quantified in the same cohort of mice, in three z stack images of the dorsal AON per mouse (*n* = 24 mice; 72 z stacks in total). Confocal images were captured under oil immersion at 40*×* at the same camera and exposure settings across all mice and subjected to manual quantification of the number of Iba1+ cells containing galectin-3 and the total Iba1+ cell counts, in Imaris Viewer (11.0.1, Oxford Instruments). Manual quantification of Iba1+ and pSer129 αSyn+ colabeling was performed using z stacks acquired at 40× (at the same camera and exposure settings across all mice) in the cortical amygdala of the acute repopulation cohort (*n* = 24). The number of Iba1+ cells housing pSer129 αSyn+ objects within cellular boundaries and the total Iba1+ cell counts were thus calculated per field of view in two nonoverlapping images per section, in two sections per mouse (four z stacks per mouse; 96 photomicrographs in total).

### Flow Cytometric Analyses and Gating Strategy

After cardiac perfusions with ice-cold normal saline (to flush out the circulating immune cell pool from the lumens of CNS blood vessels), brains were extracted with the OBs attached and cerebella removed. Brain tissue was processed for flow cytometry as we previously reported.^50,87,88^ Brain tissues were passed through a 70-micron nylon mesh strainer (Falcon, 352350) to generate a suspension in Dulbecco’s PBS (DPBS) without calcium or magnesium (Corning, 21-031-CV). Three milliliters of 90 % Percoll (Cytiva, 17089101) in PBS were added to 7 milliliters of the brain suspension and gently mixed in a 15-mL conical tube. Two milliliters of Percoll (70 % in DPBS) were then added to the bottom of the conical tube to create an interface and centrifuged without braking (Eppendorf, 5810 R; acceleration: 1, brake: 0) at 800 *× g* (∼1900 rpm) for 20 minutes at 4 °C. Myelin debris was removed from the top layer, and cells were collected from the Percoll interface. The cell suspension was then mixed in 0.84 % ammonium chloride (Acros organics, 12125-02-9) and incubated for 10 minutes at 37 °C to lyse red blood cells. After addition of DPBS to dilute the ammonium chloride, the cell suspension was recentrifuged for five minutes under the same conditions. The supernatant was removed and the cell pellet was resuspended in an antibody solution prepared in 3 % heat-inactivated fetal bovine serum (FBS; R&D systems, S11550) in DPBS, for 30 minutes at room temperature. Lastly, the samples were centrifuged at 1500 rpm with a high brake (Eppendorf, 5810 R; acceleration: 9, brake: 9) and resuspended in 3 % FBS in DPBS for analysis on an ATTUNE flow cytometer (Invitrogen, Attune Nxt; Attune Cytometric Software v5.3.0).

Fluorescence-minus-one (FMO) and unstained controls were used to gate targeted markers in each experiment (**Fig. S13A-E**). Antibody details are in **Table S2**. To identify microglia that engulfed fluorescent (ATTO_647_) PFFs, 1 × 10^5^ events were analyzed per mouse brain through the main gate. All singlets were then gated for CD45^+^CD11b^+^ cells. The latter, colabeled cells were gated in turn for TMEM119^+^ATTO_647_^+^ cells. Cells positive for four (CD45^+^CD11b^+^TMEM119^+^ATTO^+^) markers were defined as microglia that had engulfed ATTO_647_ PFFs. Cells positive for CD45, CD11b, and ATTO_647_, but negative for TMEM119 were defined as CNS macrophages that had engulfed ATTO_647_ PFFs. The number of microglia that engulfed ATTO_647_ PFFs compared to the total number of ATTO_647_ PFFs+ events (excluding debris) was also calculated.

### RNA Sequencing Analyses in Mice Treated with PLX5622 and Human Lewy Body Disease

#### Homo Sapiens Bulk RNA Sequencing Analysis of Lewy Body Disorders

Our previously generated bulk human RNA sequencing data [Gene Expression Omnibus (GEO) accession number GSE297212] were mined for (i) markers of senescence using curated, functional gene sets recommended by SenNet^89^ and (ii) markers of autophagy-related processes (lysosomal biogenesis and autophagy activation)^90^ (listed in **Table S3**). Demographic information is in **Table S4** and detailed in our four previous reports on the same human dataset.^52,53,55,56^ Demographic information is also available online on the NIH NeuroBioBank portal under the same deidentified ID numbers. Images of the brain tissue dissections are included in Figure S11 of Miner *et al.*^53^

#### Mus Musculus Single-Cell Analysis During and After PLX5622

Raw count matrix data were retrieved from GEO accession number GSE150169, based on the work of Zhan and colleagues on the impact of PLX5622 on the microglial transcriptome.^91^ Three groups were analyzed: control mice, ‘Day 0’ mice euthanized immediately following 14 days of PLX5622 diet, and ‘Day 2’ mice euthanized two days after withdrawal of PLX5622, administered for 14 days (*n* = 3 per group; 9 mice in total). Analyses were performed using the Seurat package (v5.5)^92^ in R (v4.6.0). In total, 25,691 cells were analyzed after quality control filtering. Thus, cells with (1) UMI counts above 20,000 or below 500, (2) less than 200 genes, and (3) greater than 10 % mitochondrial genes were removed. Cell type identities were assigned using the SingleR package (2.14.0)^93^ and all cells not labeled as microglia or macrophages were removed. Data were normalized by log transformation using Seurat’s NormalizeData function. For dimensionality reduction, principal component analyses were applied to the scaled data. Genes associated with principal components (ranging from 14 to 18 in number) were used for further analysis and clusters were formed with the FindClusters function. Uniform manifold approximation and projection (UMAP) plots were prepared using Seurat 5.5 built-in functions ‘DimPlot’ and ‘FeaturePlot.’ Volcano plots were constructed from differentially expressed genes (DEGs) using the FindMarkers function, with the log_2_ fold-change threshold set at one and the Bonferroni-adjusted, two-sided Wilcoxon’s rank-sum test adjusted *p* value set below 0.05. Functional gene sets used for the *Mus musculus* RNA analyses are based on the curated SenNet^89^ list in **Table S3**.

#### Homo sapiens Single-cell RNA Sequencing Analysis of Lewy Body Disorders

For single-cell datasets GSE202210 and GSE178146, data processing was performed using the Seurat package (v5.0.3) in R (v4.3.2).^94^ Quality control was applied to remove low-quality cells based on the following criteria: (1) fewer than 200 or more than 8000 expressed genes, and (2) mitochondrial RNA content greater than 5 %. After quality control, total-count normalization and log-transformation were performed. The filtered count matrices were further normalized, and mitochondrial contamination was corrected using the SCTransform function. To address batch effects, the Harmony package (v1.2.0) was applied. Dimensionality reduction was carried out using principal component analyses on the scaled data, followed by clustering with the FindClusters function. For visualization and improved interpretation of clustering results, non-linear dimensionality reduction was performed using UMAP. For defining human myeloid cell subclusters, we referred to Sun *et al.*, for homeostatic microglia genes such as *P2RY12*, *CSF1R*, and *TMEM119*.^95^ Reactive microglia were defined as expressing genes associated with inflammation (*e.g.*, *IL1B, CCL3,* and *CCL5*) or disease-associated genes (*e.g.*, *SPP1* and *GPNMB*).^95^ DEGs were identified using the FindAllMarkers (or FindMarkers) function and applying the two-sided Wilcoxon rank-sum test. Genes were defined as DEGs if they exhibited a log_2_ fold-change greater than 0.25 or less than –0.25, with a Bonferroni-adjusted *p* value less than 0.05. The AUCell R package (v1.24.0) was used to evaluate the activity of gene sets in the scRNA-seq data,^96^ with functional genes pulled from SenNet^89^ recommendations and the curated autophagy-related genes^90^ of **Table S3**.

### Statistical Analyses

Three-way ANOVAs and the Bonferroni *post hoc* test were performed in SPSS (Version 29.0.2.0 (20) IBM Statistics). The remaining graphs were analyzed using GraphPad Prism (Version 11.0.0 (93)). The alpha threshold for statistical significance was set at 0.050 in SPSS and 0.0500 in Prism. When contrasting only two groups, Student’s *t* test was used for bell-shaped data distributions (with Welch’s correction if heteroscedastic) and the Mann-Whitney *U* test for non-Gaussian data distributions. Otherwise, data in the scatterplot bar graphs were analyzed by an ordinary two-way ANOVA followed by Bonferroni’s *post hoc* correction for multiple comparisons in Prism, with exception of the longitudinal behavior data, which were analyzed by a repeated-measures two-way ANOVA and Bonferroni test in Prism. Principal component analyses were run in Prism using standardized data scaled to have a mean of zero and a standard deviation of one. Spearman or Pearson correlations were analyzed in Prism.

Statistical testing in all graphs was two-sided. The scatterplot bar graphs depict each animal as the statistical unit, along with the mean and 95 % confidence intervals. In cases where statistical outliers were identified *post hoc* by the Rout test in Prism (Q = 1%), data were graphed both in the presence and absence of outliers in our supplementary files (follow gray arrows between graphs that show datapoints before and after Rout outlier exclusion). In Sholl analyses, Iba1+ cells were analyzed first as individual statistical units and then averaged to yield one number per animal. Although both types of Sholl graphs were included for sake of tradition, our main conclusions rest on the ANOVAs in which each statistical unit is one mouse as the independent biological replicate.

Mice were excluded from image/video analyses according to the following *a priori* criteria: 1) Untimely deaths, 2) failure to complete the behavior test (*e.g.*, the tape failed to hold the mouse in place for the duration of the tail suspension test), 2) errors in video recording (*e.g.*, not recorded at the proper angle), 3) mouse-tracking errors by ANYmaze (*e.g.*, the software tracker stays at the same point as the mouse continues to move), and 4) shredding of brain regions of interest during tissue processing. One male and one female mouse from the long-term repopulation stage were not quantified in immunoblotting measurements of p62 or αSyn, because the entire volume of the PFFs was not delivered by the infusion pump into the hemisphere designated for biochemical analyses. Only mice for which we had data for both baseline and five months post-surgery were analyzed in **Figures 1** and **S1-S2** by the repeated measures two-way ANOVA.

Imaging and video analyses were executed blinded to experimental groups wherever feasible (except for immunoblotting, wherein samples had been loaded in predetermined orders). All main ANOVA effects and intervariable interactions are shown above respective graphs in the main figures. The full ANOVA tables, along with F values, degrees of freedom, residuals, and sums of squares are included as supplemental content for all graphs. In addition, the supplemental files show all full-length immunoblots and not only the representative cases.

## Results

### PFF infusions impede exploratory activity in male mice and weaken spatial memory in females

Established behavior tests were used to evaluate exploratory activity and spatial reference memory at baseline (before surgery) and four to five months after PBS or PFFs were infused in the OB/AON of eight-month-old mice (**Fig. 1A-B**). Four months later, PFF-infused male mice spent more time in the corners of an open arena compared to PBS-infused, sex-matched controls and compared to their presurgical baseline values (**Fig. 1C/S1F**). *N.B.*, the respective supplemental figure number is noted after the letter of each main figure. Full ANOVA tables for the behavior tests, including all non-normalized behavior data, are thus illustrated in **Figures S1-2**.

Four months after PFF infusions, mice of both sexes entered the central zone of the open arena less frequently compared to baseline (**Fig. 1C/S1G**). Similarly, PFF-infused (but not PBS-infused) male mice spent less time in the center of the Y maze, where they are not surrounded by walls, four months post-surgery compared to presurgical baseline values (**Fig. S1B**). Thus, integrative *z* scores were calculated for exploratory parameters across open field and Y-maze tests (**Fig. 1D/S2F**), as described in Guillioux *et al.*^84^ Four to five months after stereotaxic surgeries, PFF-infused males exhibited exploratory deficits relative to their presurgical behavior (**Fig. 1D/S2F**). In contrast, female exploratory activity was sensitive to the postsurgical passage of time (and/or aging) and not to the PFF infusions (**Fig. 1D/S2F**).

For spatial reference memory, we counted the number of entries into the novel arm of the Y maze, but no statistically significant changes were noted four months post-surgery compared to baseline or PBS control values (**Fig. S1C**). To control for intersubject exploratory/locomotor behavior differences, the number of entries in the novel arm were expressed as a fraction of total arm entries (novel + familiar) for each mouse (**Fig. 1E/S1A**). According to these ratio data, female PFF-infused mice made fewer entries into the novel arm after surgeries, compared to baseline values. Similarly, female PFF-infused mice spent less time contacting a novel object (**Fig. 1F/S2B**) and demonstrated lower novel place exploration ratios five months post-surgery, compared to presurgical baseline values (see *z* transformations in **Fig. 1G/S2D** from raw scores in **Fig. S2C**). The novel object exploration ratios were not changed with respect to either PBS or baseline values in males or females (**Fig. S2A**). According to integrative *z* score calculations across novel arm entries and novel object/place exploration, female PFF-infused mice displayed impaired spatial reference memory compared to PBS-infused, sex-matched counterparts and compared to their baseline values (**Fig. 1H/S2E**). No robust change in these memory indices was noted for male PFF-infused mice compared to baseline or PBS controls (**Fig. 1H/S2E**).

During the tail suspension test, PFF but not PBS female mice showed less mobility five months post-surgery compared to baseline (**Fig. 1I/S1E**). In summary, PFFs targeted to dorsal subdivisions of the retrobulbar AON modestly suppressed exploratory behavior in males and spatial memory in females. In addition, PFFs induced potential signs of depressive-like behavior^82,83^ during the suspension of female mice.

### Short-term administration of CSF1R inhibitor acutely worsens amygdaloid Lewy-like pathologies

Others have shown that high expression of αSyn, without neuronal loss per se, can stimulate CNS myeloid cell reactivity and initiate pro-inflammatory cascades.^18^ Intrastriatal PFF infusions are known to provoke microgliosis prior to degeneration of nigrostriatal efferents.^19,97^ Five months after PFF infusions in the OB/AON, an increase in Iba1+ cell densities was noted in the dorsal subdivisions of the AON, alongside dense pSer129 αSyn+ aggregates (**Fig. 2B**, also see **2H, 2F/S4A, S4F, S5A**). Having confirmed behavioral decline in **Figure 1** (**Fig. S1-S2**), the CSF1R inhibitor PLX5622 was added to chow for 12 days to partially deplete myeloid cells, commencing at 13 months of age (**Fig. 2A**). During the 12-day dietary exposure period, female mice consumed less PLX5622 chow compared to control chow and compared to the PLX5622-fed males (**Fig. S5C**). Notably, males but not females responded to PFF infusions with suppression of food intake under control dietary conditions (**Fig. S5D**).

As expected, Iba1 levels were partially suppressed in the OB/AON and in piriform cortex and amygdala tissues on the 12^th^ day of PLX5622 administration, without impact on NeuN expression (**Fig. S3A-D**). Deep Learning analyses revealed that the myeloid cell-depleting effect of PLX5622 varied regionally, as Iba1+ cell densities were not lowered at the epicenter of PFF infusion in the AON, but were depleted by PLX5622 in the piriform cortex and cortical amygdala in both PBS and PFF mice (**Fig. 2E-F/S4A, S4E-F, S5A,** and **Fig. 2H**). In addition, PFF infusions induced microgliosis (defined as an increase in Iba1+ cell densities) in the AON and piriform cortex, but not the cortical amygdala, according to the main effects of the experimental disease in the ANOVA tables of **Figures 2E** (**S4A, S4E, S5A**) and **2F** (**S4A, S4F, S5A**). In the piriform cortex, there were main effects of the experimental disease and PLX5622 diet on Iba1+ cell sphericity, but the pairwise comparisons were not statistically significant (**Fig. S4F**). Similarly, no sphericity changes were observed in the AON (**Fig. S4B**) or cortical amygdala (**Fig. S5A**). In the AON, Iba1+ cell bodies hypertrophied after PFF infusions, irrespective of dietary conditions (**Fig. S4B**).

To assess the insolubility of αSyn in the limbic forebrain, we used ultracentrifugation-based fractionation of piriform cortex and amygdala tissues in the nonionic surfactant Triton X100, followed by SDS-PAGE/immunoblotting. Increases in pSer129 αSyn, pan αSyn, and phosphorylated/pan αSyn levels were elicited by PFFs in PLX5622-fed mice (**Fig. 2C-D/S3E-I**). Although αSyn runs at 17 kDa in SDS-PAGE,^98,99^ dim bands of higher molecular mass were also observed in the PFF-infused mouse samples, consistent with prior work.^50,55,56^ Administration of PLX5622 for 12 days increased the latter, slowly migrating (>17 kDa) forms of pSer129 αSyn, suggesting that CSF1R inhibition boosted αSyn aggregate insolubility (**Fig. 2C/S3H-I**).

Deep Learning analyses revealed higher pSer129 αSyn+ aggregate counts per field of view in PFF compared to PBS mice, in the dorsal AON and piriform cortex, irrespective of dietary conditions (**Fig. 2G-H/S4D, S4G**). In the cortical amygdala, 12 days of CSF1R antagonism increased the number and % area fraction of pSer129+ inclusions (**Fig. 2G-H/S5B**). Unlike the piriform cortex and AON, the amygdala had failed to respond to PFF infusions with an increase in Iba1+ cell densities in control or PLX5622 dietary conditions (**Fig. 2E-F/S4A, S4E-F, S5A**). The regional differences in microgliosis may explain why PLX5622 only boosted pSer129+ αSyn+ aggregates in the cortical amygdala. If one assumes that microglia alleviate Lewy-related pathologies and that their depletion *therefore* worsens histologic outcomes after 12 days of CSF1R antagonism, one expects the region in which Iba1+ cell numbers are most suppressed (cortical amygdala) to display the greatest increase in Lewy-like pathology during PLX5622 exposure, as noted here. The amygdalar effect was thus sizable enough for a statistical interaction between the two independent factors (diet × disease in the bottom row of **Figure 2G/S5B**). Microgliosis and suppression of Lewy-like pathologies may thus depend on proximity to the PFF infusion epicenter and/or regionally selective vulnerabilities.

### Transient CSF1R antagonism partially tempers Lewy-like pathologies six weeks after withdrawal

After 12 days of dietary exposure, PLX5622 was withdrawn to permit microglial/macrophage repopulation. Six weeks later, the 15-month-old mice were euthanized to assess the acute effect of myeloid cell repopulation on Lewy-related pathologies (**Fig. 3A**). As the piriform cortex is close to the infusion epicenter in the dorsal AON, the distant hippocampal formation (centered in ventral CA1) was quantified instead. PFF infusions at eight months of age elevated Iba1+ cell densities in the dorsal AON, cortical amygdalae, and ventral hippocampi seven months later, but the effects were nearly abolished in the PLX5622 withdrawal group (**Fig. 3D-E/S7A, S8A, S9A**). Modest somal hypertrophy was observed in Iba1+ cells of the dorsal AON and ventral hippocampus after PFF infusions under control dietary conditions (**Fig. S7A** and **S8A**). By this time, six weeks of PLX5622 withdrawal had allowed the Iba1+ cell numbers, % area fraction, and morphological measures of PFF mice to return closer to baseline (PBS) levels in the AON and cortical amygdala (**Fig. 3D/S7A, S8A, S9A**; contrast with impact of PLX5622 during depletion stage in **Fig. 2E-F/S4A, S4E-F, S5A**).

**Figure 3:**
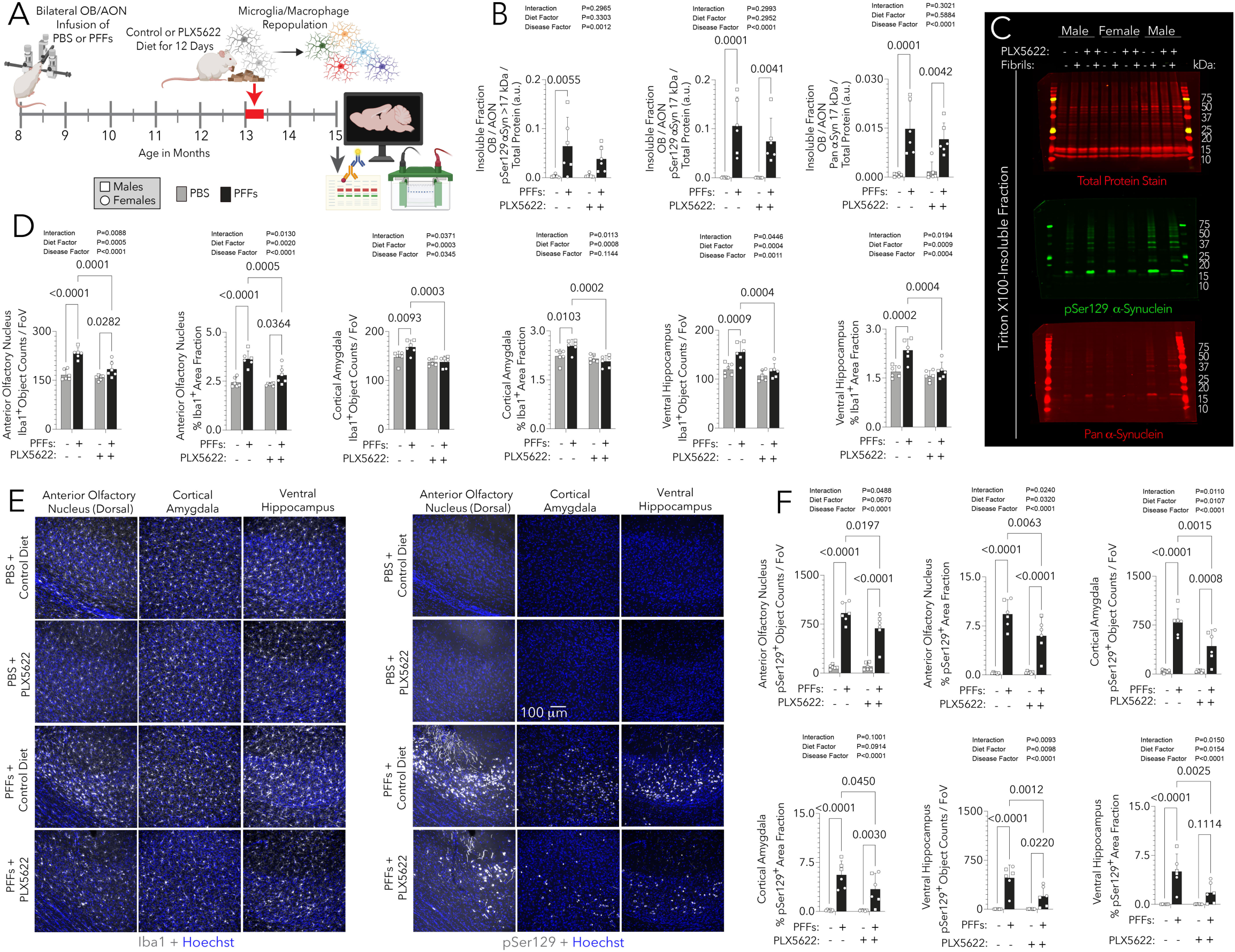
Six Weeks of Microglia/Macrophage Repopulation Partially Mitigate Limbic α-Synucleinopathy. CD1 mice were bilaterally infused in the OB/AON with 5 μg PFFs in 1 μL PBS or with 1 μL PBS. (**A**) Five months later, mice were fed control or PLX5622 (1200 ppm) chow for 12 days and euthanized six weeks after withdrawal of the diet (*n* = 6 sex-balanced mice per group out of 24 total mice), at 15 months of age. For premature deaths and exclusion criteria, see Methods and **Table S1**. (**B-C**) Ultracentrifugation and sequential extraction of insoluble αSyn in the OB/AON followed by immunoblotting for pSer129 αSyn (rabbit mAb EPY1536Y) and pan αSyn (mouse clone Syn1). The ∼17 kDa band and bands of higher molecular mass were measured separately, each as a fraction of the loading control (REVERT Total Protein). All immunoblots of this run are in **Figure S6**. (**D-F**) Images captured at the same camera and software settings on an Olympus IX83 microscope were subjected to Deep Learning (cellSens Dimension; Olympus/Evident) to measure Hoechst+ nuclei, pSer129 αSyn+ (mAb EPY1536Y) objects, and Iba1+ cellular counts per 20× field of view (FoV) and % area fractions in three sections/mouse, in dorsal subdivisions of the AON, the posteromedial cortical amygdala, and the ventral hippocampus (nine images per mouse). Representative grayscale images of Iba1+ or pSer129+ objects were merged with the Hoechst pan-nuclear stain (pseudocolored blue) in panel **E**. Data were analyzed by two-way ANOVA/Bonferroni and graphed as scatterplot bar graphs with means + 95% confidence intervals. *p* values ≤ 0.1000 are shown and the alpha threshold for statistical significance equaled 0.0500. Full ANOVA tables with sums of squares and degrees of freedom are in **Figures S6-S9**.

The impact of six weeks of PLX5622 withdrawal on PFF-induced αSyn insolubility in Triton X100 was assessed with ultracentrifugation-based sequential extraction of the piriform cortex and amygdala and the OB/AON. PLX5622 withdrawal did not modify PFF-induced increases in any form of αSyn tested (pSer129 αSyn, pan αSyn, higher molecular-mass pSer129 αSyn, or the phosphorylated fraction of αSyn (pSer129 αSyn/pan αSyn)) in these tissue extracts (OB/AON, **Fig. 3B-C/S6C-F**; piriform cortex and amygdala, **Fig. S17A**). Although the acute exacerbation of αSyn insolubility after 12 days of PLX5622 administration in **Figures 2C-D** (**S3E-I**) was largely resolved six weeks following drug withdrawal, a potentially important tendency toward higher insoluble pSer129 αSyn (17 kDa) levels was noted in PFF mice subjected to transient CSF1R antagonism (*p* = 0.0906; **Fig. S17A**).

In PFF-infused mice, myeloid cell repopulation for six weeks lowered the densities and % area fractions of pSer129 αSyn+ aggregates in every region of interest, particularly the hippocampus (**Fig. 3E-F/S7C-D, S8B, S9B**). This positive effect of myeloid cell repopulation is consistent with the region-specific, negative impact of acute depletion on pSer129 αSyn+ aggregates in **Figure 2**. As in our prior work on the prophylactic potential of PLX5622 in aged mice,^50^ CSF1R antagonism mitigated limbic α-synucleinopathy during the acute repopulation phase, even though PLX5622 was applied here as an intervention, as late as five months after experimental disease induction.

Given the histologic reduction in pSer129 αSyn+ object densities without biochemical suppression of αSyn insolubility, Triton X100-*soluble* αSyn was measured in **Figure S17B**. αSyn is naturally phosphorylated under baseline conditions (albeit to lesser degree than the hyperphosphorylation induced by Lewy-related pathologies),^100–103^ and our immunostaining on immersion-fixed tissues does not distinguish between soluble versus insoluble forms of αSyn. Although there were no statistically significant effects of PLX5622 withdrawal or intervariable interactions between the experimental disease and dietary drug delivery, an increase in the *soluble* pSer129 αSyn fraction was induced by PFF exposure—under control diet but not PLX5622-treated conditions (**Fig. S17B**). As these samples were run on gels with the denaturing sodium dodecyl sulfate detergent, some of the ultracentrifuged Triton X100-soluble fraction running at 17 kDa may include soluble oligomeric forms of αSyn. PFF infusions centered in the dorsal AON thus raised both soluble and insoluble forms of αSyn in the limbic forebrain, and the transient CSF1R inhibition exerted diverging effects on these biochemically distinct but pathologic formations.

Next, we evaluated the expression levels of CD68/macrosialin, a glycosylated protein mainly expressed in endosomes and lysosomes of the myeloid cell compartment.^104^ A rise in CD68 levels was observed in the repopulated group, but this effect was suppressed in PFF mice, suggesting loss of a potentially compensatory function in the diseased myeloid cells after transient PLX5622 exposure (**Fig. 4A-B/S6A-B**).

**Figure 4:**
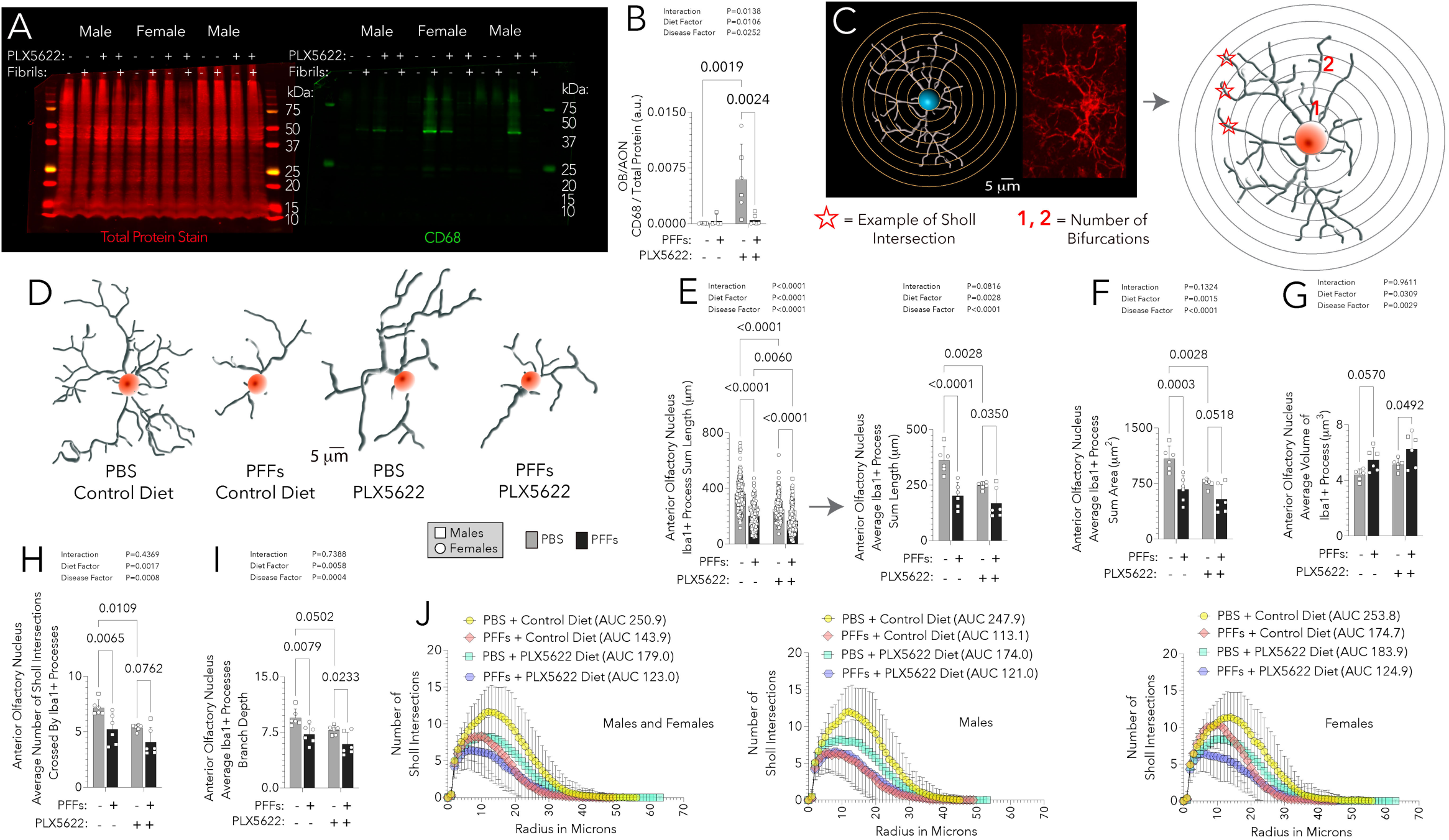
Six Weeks of Microglia/Macrophage Repopulation do not Rescue Myeloid Cells From PFF-induced Dysmorphism. (**A-B**) OB/AON tissue extracts from the animal cohort in Figure 3A (acute repopulation stage: 7 months after PBS/PFF infusion and 6 weeks after control/PLX5622 diet withdrawal) were subjected to SDS-PAGE and immunoblotting for CD68 (∼38 kDa) as a fraction of the loading control (REVERT Total Protein; *n* = 6 sex-balanced mice per group for a total *n* of 24). For premature deaths and exclusion criteria, see Methods and **Table S1**. All immunoblots of this run are in **Figure S6A**. Sagittal brain slices from the same 15-month-old animal cohort (*n* = 6 sex-balanced mice per group for a total *n* of 24) were stained for the microglia/macrophage marker Iba1. Three *z* stack confocal images of the dorsal AON were captured per mouse, using consistent camera and exposure settings across animals, on a Ti_2_ Eclipse inverted A1r confocal microscope under oil immersion at 40×. Images were subjected to Imaris analyses of Iba1+ process sum length, sum area, average volume, number of Sholl intersections crossed (at 1-μm intervals), and branch depth, as schematized in panel **C**. Representative, schematized Iba1+ processes (gray) and somal starting points (red) are in **D**. (**E-I**) Scatterplot bar graphs of Imaris data, shown first as individual Iba1+ cells on the left in panel **E** (for illustration of raw data) and then analyzed as the average of three *z* stacks per mouse (follow arrow to the graph on the right showing each mouse as one statistical unit/biological replicate). (**J**) Frequency distributions of the number of Iba1+ cell processes intersecting concentric spheres spaced one micron apart, expressed as means ± S.D. Data in **B** and **E-I** were analyzed by two-way ANOVA/Bonferroni and graphed as scatterplot bar graphs with means + 95% confidence intervals. *p* values ≤ 0.1000 are shown and the alpha threshold for statistical significance equaled 0.0500. Full ANOVA tables with sums of squares and degrees of freedom are in **Figures S6B** and **S14**, with representative confocal photomicrographs of Iba1+ cells and Imaris rendering.

The lack of impact of PLX5622 on insoluble αSyn supported the null hypothesis, as there was no consistent suppression of *all* forms of Lewy-related pathology. Given these neutral findings on PLX5622, alongside the hypertrophy of Iba1+ somata of the AON after PFF exposures in **Figures S4B** and **S7A**, we deepened our structural evaluation of Iba1+ cells by deploying Imaris on confocal *z* stacks of the AON. Myeloid cell processes displayed branch thickening and loss of ramifications after PFF exposure (**Fig. 4C-I/S14A-B**). Transient PLX5622 failed to reverse these structural changes in PFF-infused mice, with no intervariable interactions (diet *×* disease) in **Figures 4E-I** and **S14A-B**, unless each cell was considered one statistical unit in **Figure S14C-D** (these units are not biologically independent; see Methods). Although the acute repopulation study was underpowered for resolution of potential sex differences in Sholl intersections of PFF mice in **Figures 4H** (**S14A**), we separated the sexes in the frequency distributions of **Figure 4J**, wherein the loss of Iba1+ process complexity close to the somata was evident in PFF-infused males. In summary, transient CSF1R inhibition five months after PFF infusions did not rescue mice from loss of myeloid cell ramifications. In addition, the destructive effect of PFFs on Iba1+ cells was reminiscent of the impact of Lewy body dementia on microglial dystrophy, which is viewed as an important aspect of microglial senescence.^105^

### The early mitigation of Lewy-like pathologies dissipates by five months post-PLX5622 withdrawal

In the 18.5-month-old animal cohort, we tested if the early reduction of Lewy-related pathologies was sustained five months after dietary PLX5622 withdrawal (10.5 months after PFF infusions; **Fig. 5A**). Although the experimental disease had been induced nearly one year earlier, a slight increase in Iba1+ cell densities was still evident in the dorsal AON of PFF mice (**Fig. 5C-D/S11A**). There was no robust impact of the PLX5622 diet on Iba1+ cell morphologies and no intervariable interaction (diet × disease) for most measures (**Fig. S11A-B, S12A, S12C-D**), with exception of Iba1+ mean gray intensity values (*i.e.*, net protein levels per cell) in the ventral hippocampus (**Fig. S12A**).

**Figure 5:**
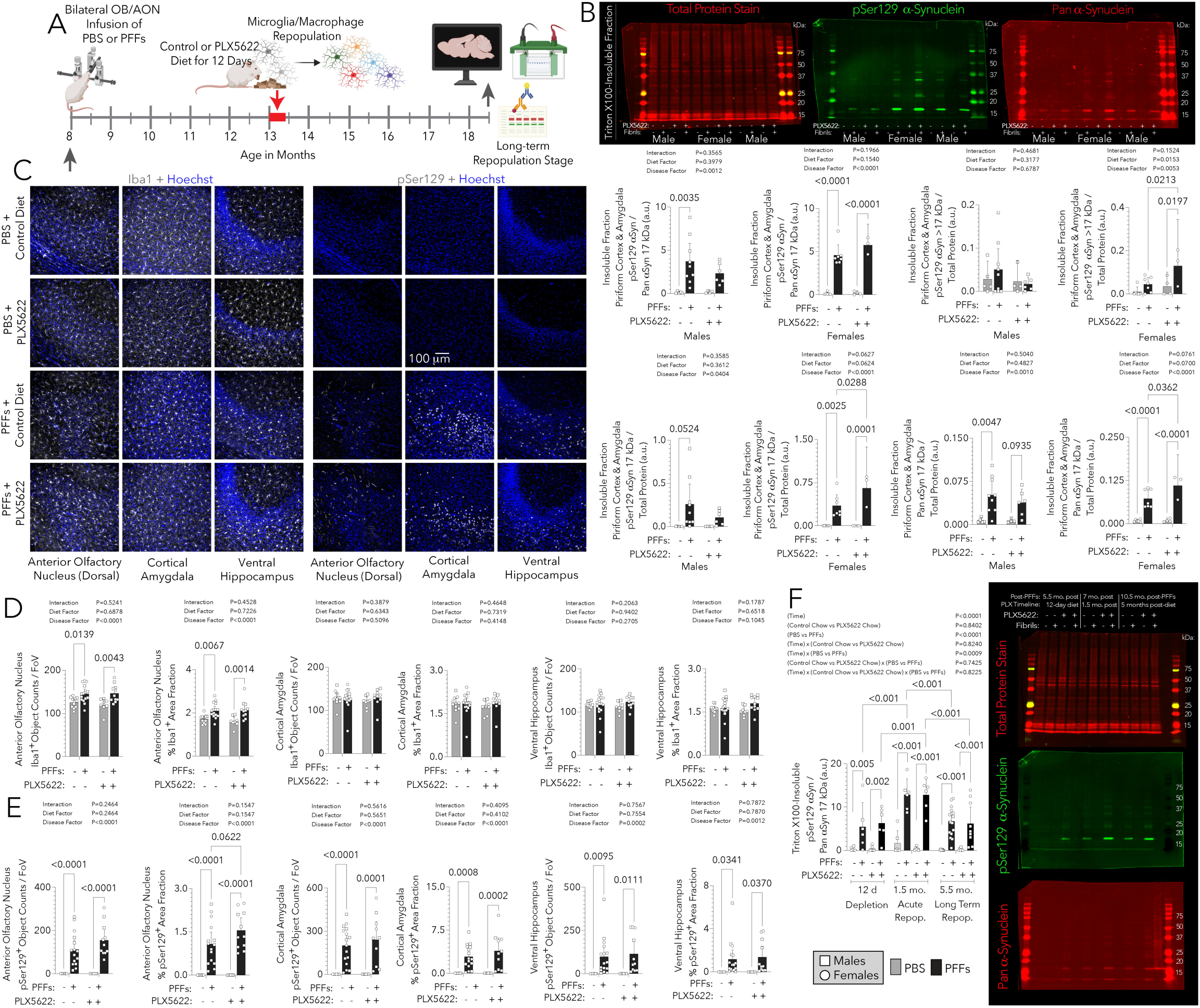
Five Months of Microglia/Macrophage Repopulation do not Mitigate Limbic α-Synucleinopathy. CD1 mice were bilaterally infused in the OB/AON with 5 μg PFFs in 1 μL PBS or with 1 μL PBS. Five months later, mice were fed control or PLX5622 (1200 ppm) chow for 12 days and euthanized five months after withdrawal of the diet (timeline in **A**; *n* = 11 PBS/control diet, 16 PFF/control diet, 8 PBS/PLX5622, 11 PFF/PLX5622 mice), at 18.5 months of age. For premature deaths and exclusion criteria, see Methods and **Table S1**. (**B**) Ultracentrifugation and sequential extraction of insoluble αSyn in piriform cortex and amygdala tissues, followed by SDS-PAGE/immunoblotting for pSer129 αSyn (rabbit monoclonal EPY1536Y) and pan αSyn (mouse Clone Syn1). The ∼17 kDa band and bands of higher molecular mass were measured separately, each as a fraction of the loading control (REVERT Total Protein). All immunoblots of this run are in **Figure S10**. (**C-E**) Images captured at the same camera and software settings on an Olympus IX83 microscope were subjected to Deep Learning (cellSens Dimension; Olympus/Evident) to measure Hoechst+ cells, pSer129 αSyn+ objects (mAb EPY1536Y), and Iba1+ cells per 20× field of view (FoV) and % area fractions in three sections per mouse for each region: the dorsal subdivisions of the AON, the posteromedial cortical amygdala, and the ventral hippocampus (nine images per mouse). Representative grayscale images of Iba1+ or pSer129+ objects were merged with the Hoechst pan-nuclear stain (pseudocolored blue) in **C**. (**F**) Ultracentrifuged and fractionated samples from the three euthanized cohorts were rerun side-by-side on SDS-PAGE to assess insoluble pSer129 αSyn / pan αSyn in piriform cortex and amygdala extracts by immunoblotting (as above) and analyzed as a function of survival period (time), chow type, and infusate, using three-way ANOVA/Bonferroni testing in SPSS (*n* = 24 mice, 6 per group for acute depletion and acute repopulation cohorts; 44 mice for long-term repopulation stage: 11 PBS/control diet, 16 PFF/control diet, 8 PBS/PLX5622, and 9 PFF/PLX5622). For premature deaths and exclusion criteria, see Methods and **Table S1**. All immunoblots of this run are in **Figure S15B**. The remaining data were analyzed by two-way ANOVA/Bonferroni testing in Prism. All data were graphed as scatterplot bar graphs with means + 95% confidence intervals. *p* values ≤ 0.1000 are shown and the alpha threshold for statistical significance equaled 0.0500 in Prism (or 0.050 for the pairwise comparisons in SPSS). Full ANOVA tables with sums of squares and degrees of freedom are in **Figures S10-S12** and **S15**.

In biochemical analyses of piriform cortex and amygdala tissue extracts, PFF-infused females responded to long-term PLX5622 withdrawal with higher levels of insoluble pSer129 αSyn (17 kDa band, as well as proteoforms of higher molecular mass) and more insoluble pan αSyn (17 kDa; **Figure 5B/S10A-E**). The PFF-infused females displayed higher levels of phosphorylated αSyn compared to males after PLX5622 withdrawal in the three-way ANOVA (**Fig. S10F**), but statistical power was low and confidence intervals wide (see limitations in Discussion). Although histological analyses revealed no long-term change in pSer129 αSyn+ aggregate densities or % area fractions as a function of diet, a potentially important tendency (*p* = 0.0622) toward higher pSer129 αSyn+ area fractions was discerned in the AON after PLX5622 withdrawal in **Figure 5E** (**Fig. S11C**). *For this reason, <u>all</u> p values below 0.1000 and pairwise comparisons are presented*—*irrespective of lack of statistical significance in the main ANOVA tables*.

Our biochemical and histologic data consistently supported the null hypothesis that Lewy-related pathologies are not mitigated in a sustained manner by transient PLX5622 applied five months after PFF infusions. Stoll *et al.* concluded that Lewy-like pathologies in the nigrostriatal system were not modified by two- or six-month-long *chronic* exposures to the CSF1R antagonist PLX3397 in the intrastriatal PFF model.^106^ Here, the initial (and partial) success of myelorepopulation in reigning in α-synucleinopathic lesions was followed by longer-term failure. To retest this deduction, SDS-PAGE and immunoblotting were rerun across all cohorts in parallel, for a three-way ANOVA on the insoluble fraction of αSyn. No impact of PLX5622 on the phosphorylated fraction was noted (**Fig. 5F**/**S15B**). Survival period significantly impacted pSer129 / pan αSyn levels, with the highest levels observed in PFF mice of the acute repopulation stage.

### PFFs lower NeuN+ cell densities in the dorsal AON and cortical amygdala after PLX5622 withdrawal

Given the lack of full-fledged, sustained alleviation of Lewy-like pathologies six weeks and five months after CSF1R inhibition, neurotoxicity was evaluated (**Fig. 6**). Six weeks after PLX5622 withdrawal, PFF infusions modestly lowered NeuN+ cell densities in the AON (**Fig. 6C/S7E**). The NeuN+ % area fraction was lower in PFF-infused mice (**Fig. 6D/S7E**). To determine the effect of PFF infusions and PLX5622 withdrawal on NeuN+ cells of specific sizes, frequency distributions were plotted as a function of object areas in **Figure 6B**. We observed no change in areas under the curve (AUCs) of small-sized (gray-shaded area; 0 to 30 µm^2^) NeuN+ objects after PFF infusions or PLX5622 withdrawal; however, AUCs of the larger-sized NeuN+ nuclei (> 30 µm^2^) dropped after PFF-infusions in the control diet group (**Fig. 6E/S7F**). In the cortical amygdala, a reduction in NeuN+ object sizes was noted in PFF-infused mice, but this effect was not statistically significant in PLX5622 groups (see diet × disease interaction in **Fig. 6F/S9C**).

**Figure 6:**
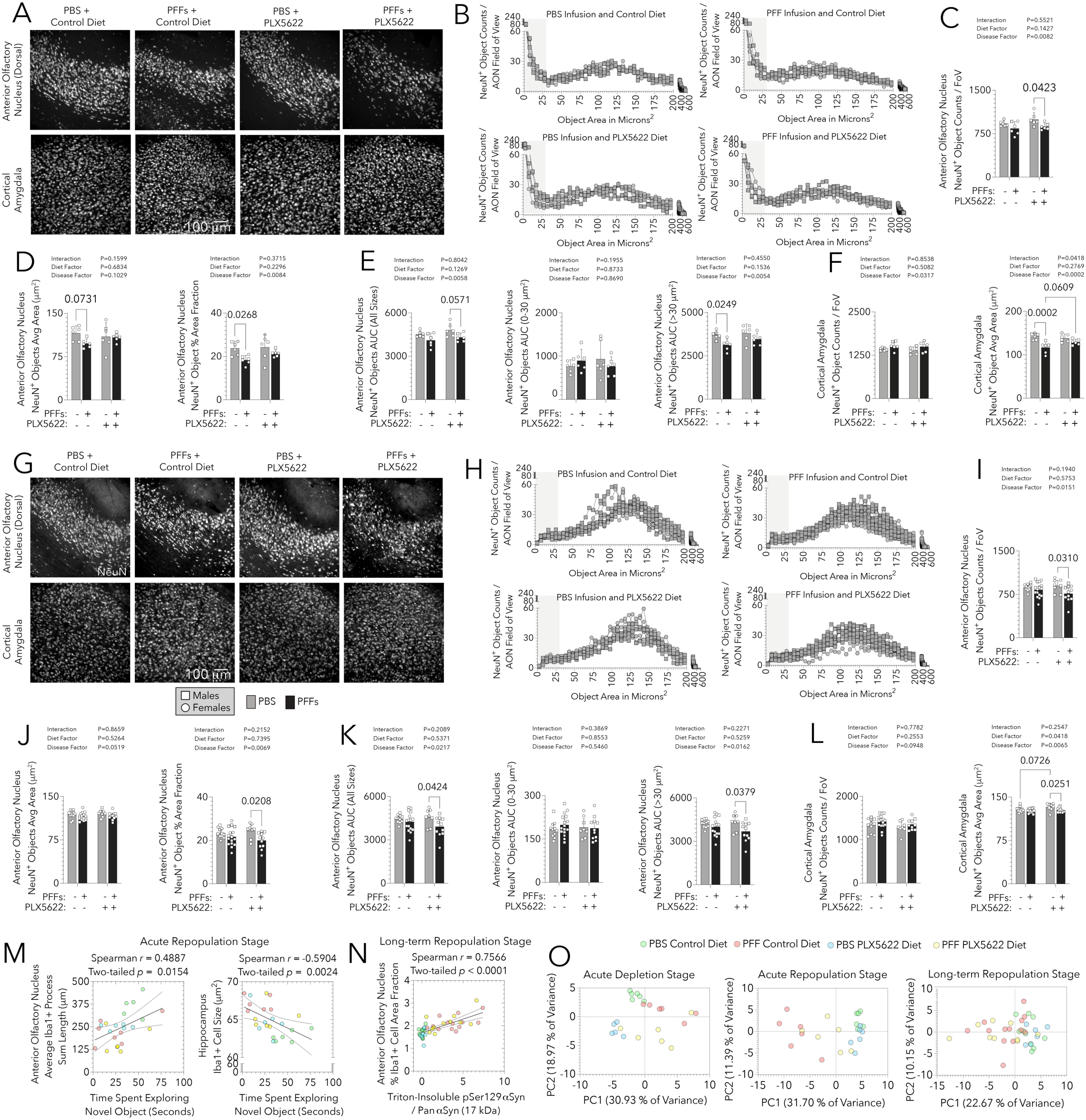
Microglia/Macrophage Repopulation Does Not Fully Rescue Neurons From the Toxic Impact of PFF Infusions. (**A-F**) Sagittal brain slices from the 15-month-old animal cohort in Figure 3A (7 months after PBS/PFF infusions; 6 weeks after control/PLX5622 diet withdrawal) were stained for the neuronal nuclear marker NeuN. Photomicrographs were captured at the same camera and software settings on an Olympus IX83 microscope and subjected to Deep Learning (cellSens Dimension; Olympus/Evident) to measure NeuN+ neurons per 20× field of view and % area fractions in the dorsal subdivisions of the AON and the posteromedial cortical amygdala (six images per mouse; *n* = 6 sex-balanced mice per group for a total *n* of 24). For premature deaths and exclusion criteria, see Methods and **Table S1**. (**A**) Representative images of NeuN+ neurons. (**B**) Frequency distributions of NeuN+ object counts per field of view as a function of object areas, shown as average values per mouse (each mouse is one statistical unit). (**C**) NeuN+ object counts per 20× field of view (FoV) in the dorsal subdivisions of the AON. (**D**) Average size and % area fractions of NeuN+ objects. (**E**) Areas under the curve (AUC) for NeuN+ objects of all sizes, 0-30 µm^2^ in size (shaded in gray), or >30 µm^2^ in size. (**F**) NeuN+ object counts per field of view and average NeuN+ object sizes in the cortical amygdala. (**G-L**) Brain tissues from the 18.5-month-old animal cohort in Figure 5A (10.5 months after PBS/PFF infusion; 5 months after control/PLX5622 diet withdrawal) were stained for NeuN and photomicrographs were captured as above, in the dorsal AON and the posteromedial cortical amygdala (six images per mouse; *n* = 11 PBS/control diet, 16 PFF/control diet, 8 PBS/PLX5622, 11 PFF/PLX5622). (**G**) Representative images of NeuN+ neurons. (**H**) Frequency distributions of NeuN+ object counts per field of view as a function of object area. (**I**) NeuN+ object counts in the dorsal AON. (**J**) Average sizes and % area fractions of NeuN+ objects. (**K**) AUC of NeuN+ objects of all sizes, 0-30 µm^2^ in size (gray shading), or >30 µm^2^ in size. (**L**) NeuN+ object counts per FoV and average NeuN+ object sizes in the cortical amygdala. Data in all but panels **B** and **H** were analyzed by two-way ANOVA/Bonferroni and graphed as scatterplot bar graphs with means + 95% confidence intervals. *p* values ≤ 0.1000 are shown and the alpha threshold for significance equaled 0.0500. Full ANOVA tables with sums of squares and degrees of freedom are in **Figures S7, S9, S11,** and **S12**. (**M-O**) Correlation and principal component analyses of histological, behavioral, and biochemical measurements in the myelodepletion or repopulation stages. Spearman *r* and *p* values are included above scatterplot graphs in **M**.

Five months after PLX5622 withdrawal, NeuN+ cell counts per field of view and % NeuN area fractions were lower in the dorsal AON of PFF mice compared to PBS mice (**Fig. 6I-J/S11D**). PFFs suppressed AUCs for larger (> 30 µm^2^) neuronal nuclei in the PLX5622 withdrawal group (**Fig. 6H, 6K/S11E**). The smaller NeuN+ objects of **Figure 6B** were not observed in **Figure 6H**, as the data were collected with different Neural Networks (one for each figure). Although the frequency histograms of neuronal nuclear sizes peaked between ∼110 µm^2^ and ∼125 µm^2^ irrespective of the Neural Network, the differing bell-curve shapes confirm the value of adding AUC measurements and visualizing inflection points. In the cortical amygdala, no change in NeuN+ object counts was noted, either with PFF infusions or PLX5622 withdrawal, but the sizes of NeuN+ cells were slightly suppressed by PFF exposure in the PLX5622 withdrawal group, and a statistically significant main effect of the disease was noted (**Fig. 6L/S12F**). Hippocampal NeuN+ nuclei were not analyzed because the CA1 pyramidal layers were too tightly packed for accurate delineation by the Neural Network in 40 micron-thick sections captured at 20× in widefield, epifluorescence photomicrographs.

According to the ANOVA tables, most changes in NeuN+ cell counts per field of view, % area fraction, and average nuclear sizes (as a measure of neuronal atrophy) were driven by PFF rather than PLX5622 exposures, and most intervariable interactions were not significant at this level of statistical power. *Nonetheless, even modestly neurotoxic effects of purported therapies are important to understand, and we thus note that the Bonferroni-adjusted pairwise comparisons for PFF versus PBS mice were only statistically significant in the PLX5622 group in* **Figures 6I-L** (**S11D-E, S12F**). These subtle findings on the long-term neurotoxicity of transient PLX5622 are consistent with a lack of mitigation of αSyn insolubility in the acute repopulation cohort, and with fading of the suppressive impact of PLX5622 on pSer129 αSyn+ aggregates at the long-term repopulation stage.

After PLX5622 or control chow was administered, the behavior tests displayed high variation (partly due to the genetically outbred nature of CD1 mice^66^) and suggested a waning impact of PFF infusions. We were thus unable to rigorously evaluate if PLX5622 rescued behavioral outcomes. However, potential linear associations between histological, biochemical, and behavioral outcomes were tested across all cohorts (**Fig. 6M-O**). For example, the time spent exploring novel objects was inversely correlated with Iba1+ cell somal areas and positively correlated with ramified process lengths in the acute repopulation stage (**Fig. 6M**). In addition, the insoluble, phosphorylated fraction of αSyn was linked to Iba1+ area fraction in the dorsal AON in the long-term repopulation stage (**Fig. 6N**). These findings supporting a modest association between myeloid cell dysmorphism and memory impairments or Lewy-related pathologies but do not establish causality.

Using principal component analyses on acute depletion (12-day), acute repopulation (six-week) repopulation, and long-term (five-month) repopulation cohorts, and adding behavior data where available, greater clustering of the PBS mice (control and PLX5622 dietary conditions) compared to PFF mice was observed in all temporal stages (**Fig. 6O**). Under acute depletion conditions, the first two principal components explained ∼50 % of the variance in the data, but this value dropped after withdrawal of CSF1R antagonism, with progressively less separation of the animal groups over time. In other words, PFF/control diet mice were more distinguishable from PFF/PLX5622 diet mice during the depletion stage than the long-term repopulation stage. *This progressive loss of clustering with the passage of time and/or continuation of aging supports our conclusion that the physiological impact of myelodepletion followed by myelorepletion is indeed short-lived*.

### αSyn+ aggregate engulfment is not consistently boosted by repopulated myeloid cells

Six weeks after PLX5622 withdrawal, we had observed partial alleviation of pSer129 αSyn+ aggregate counts (**Fig. 3E-F/S7C-D, S8B, S9B**). As the largest effects were noted in the ventral hippocampus, we confirmed the latter findings using a different marker of Lewy-related pathology, the autophagosome cargo protein p62 (**Fig. 7A-E/S8C-D**). Also known as sequestosome-1, the ubiquitin-binding protein p62 accumulates under autophagic deficiency and is expected to colocalize with aggregated, pathological (rather than synaptic, physiological) forms of αSyn.^107,108^ The colabeling of these two Lewy body markers was partial, as has long been noted for αSyn and ubiquitin protein in human Lewy inclusions^109^ and the hyperphosphorylated aggregates that form in our *in vivo* model.^51^

**Figure 7:**
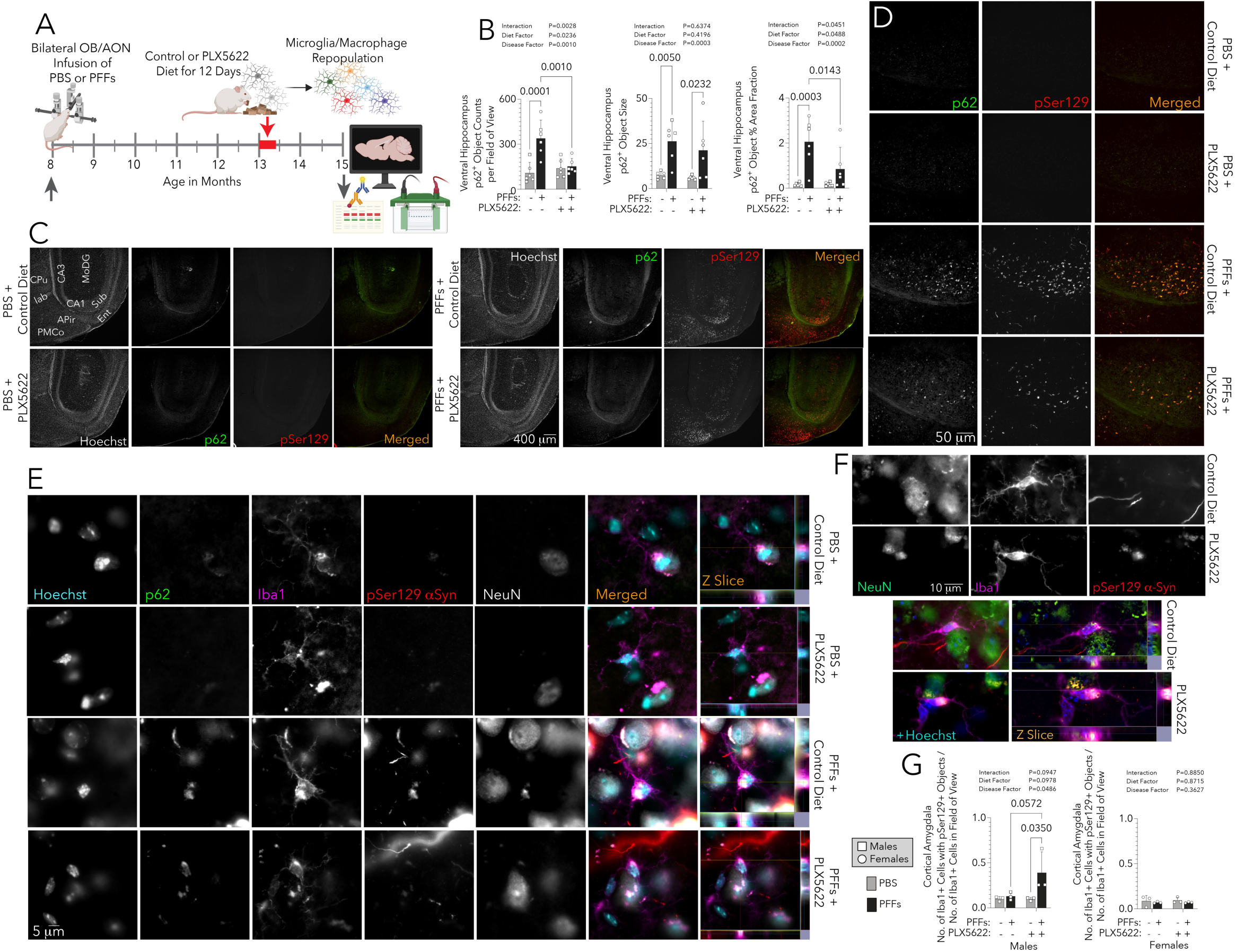
Impact of Microglia/Macrophage Repopulation on Sequestosome-1/p62+ Structures and Myeloid Cell Engulfment of pSer129 αSyn+ Objects. Sagittal brain slices from the 15-month-old animal cohort (*n* = 6 sex-balanced mice per group for a total *n* of 24) in Figure 3 (timeline in A) were immunostained with antibodies against p62 and pSer129. For premature deaths and exclusion criteria, see Methods and Table S1. Images of the ventral hippocampus captured at the same camera and software settings on an Olympus IX83 microscope were subjected to Deep Learning (cellSens Dimension; Olympus/Evident) to measure p62+ and pSer129 αSyn+ (mAb EPY1536Y) object counts per 20× field of view (FoV), object sizes, and % area fractions in three sections per mouse. (B). Representative images of Hoechst+, p62+, pSer129+ objects, and pseudocolored merged image acquired with 4× (C) or 20× (D) objectives. (E) Representative *z* stacks acquired under oil immersion with a 100× objective are shown as *z* slice views, with individual grayscale or pseudocolored merged images of Iba1+, p62+, pSer129+, and NeuN+ objects. (F-G) Sagittal brain slices were immunostained with antibodies against pSer129 (mAb EPY1536Y), Iba1, and NeuN, and *z* stacks were captured at 40× to count the number of microglia/macrophages housing pSer129+ objects within Iba1+ cellular boundaries. Pseudocolored z slices of the same fields of view are included below the grayscale images. The number of Iba1+ cells engulfing pSer129+ inclusions is graphed in G as a fraction of total Iba1+ cells in the same 40× field of view in the posteromedial cortical amygdala. Data in B and G were analyzed by two-way ANOVA/Bonferroni and graphed as scatterplot bar graphs with means + 95% confidence intervals. *p* values ≤ 0.1000 are shown and the alpha threshold for statistical significance equaled 0.0500. Full ANOVA tables with sums of squares and degrees of freedom are in Figures S8-S9. APir, amygdala-piriform transition area; CA1/3, cornu Ammonis of hippocampus; CPu, caudoputamen; Ent, entorhinal cortex; lab, longitudinal association bundle; MoDG, molecular layer of the dentate gyrus; PMCo, posteromedial cortical nucleus of the amygdala; Sub, subiculum.

Based on our prior work on PLX5622^50^ and the current acute repopulation data, we initially hypothesized that freshly repopulated microglia/macrophages display more aggregate engulfment compared to non-repopulated myeloid cells. Z stacks of the cortical amygdala were thus used to count the fraction of Iba1+ cells housing pSer129 αSyn+ objects inside cellular boundaries (**Fig. 7F-G/S9E-F**). Six weeks after PLX5622 withdrawal, more Iba1+ cells housed pSer129 αSyn+ objects in PFF than PBS males. Similar evidence of *in vivo* engulfment was not observed in females, but these sex-dependent patterns contrasted with a scarcity of sex-skewed effects of PLX5622 withdrawal on Lewy-related pathologies in this study.

As the mitigation of Lewy-related pathologies observed six weeks after dietary PLX5622 withdrawal was not sustained for the long term, with concerning hints of *worsening* of outcomes in **Figures 5-6**, we intensified investigation of two factors: (i) the long-term impact of PLX5622 withdrawal on p62 insolubility, and (ii) myeloid cell engulfment of αSyn+ aggregates. According to Pearson correlation testing of signal intensities in confocal photomicrographs, p62 remained heavily colocalized with pSer129 αSyn+ objects in the cortical amygdala and ventral hippocampus as mice approached 18.5 months of age (**Fig. 8A-B**). Although there were main effects of PFF infusions on p62 in whole-fraction extracts of piriform cortex and amygdala tissues during acute and long-term repopulation stages (ANOVA tables in **Figures 8D-E/S20**), none of the pairwise comparisons were statistically significant.

**Figure 8:**
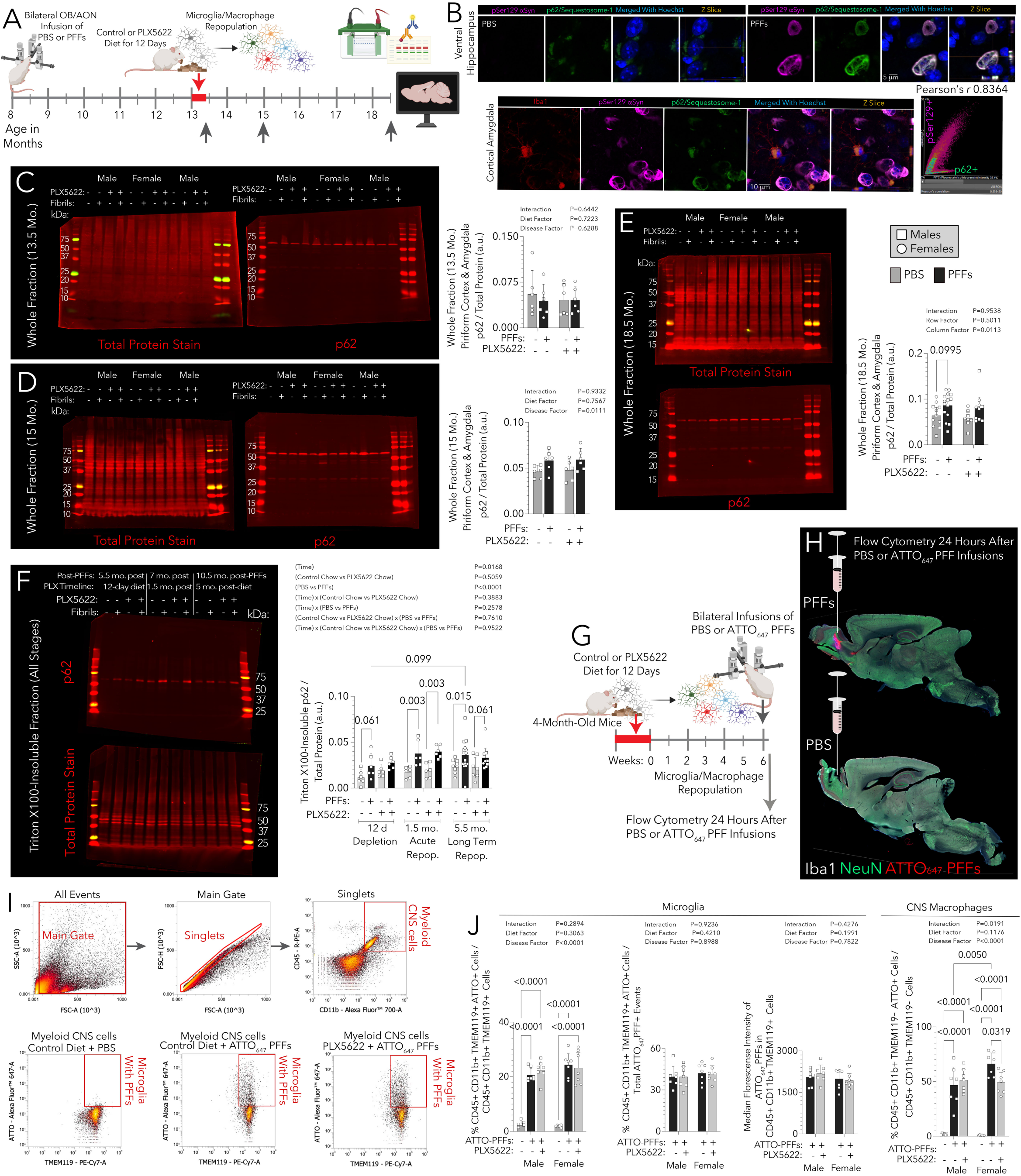
Impact of Microglia/Macrophage Repopulation on p62 Levels and Myeloid Cell Engulfment of Ectopic αSyn PFFs. All ultracentrifuged/fractionated samples from the three euthanized cohorts (see timeline in **A**) were run side-by-side on SDS-PAGE. For premature deaths and exclusion criteria, see Methods and **Table S1**. (**B**) Sagittal brain slices from the 18.5-month-old cohort in Figure 5A were immunostained with antibodies against sequestosome-1/ubiquitin-binding protein p62 (mouse monoclonal 2C11) and pSer129 αSyn (rabbit monoclonal EPY1536Y). Z stacks of the ventral hippocampus and cortical amygdala were captured at the same camera and exposure settings on a Ti_2_ Eclipse inverted A1r microscope under oil immersion at 60× (3× zoom). The Pearson correlation of p62+ and pSer129 αSyn+ signal intensities is shown. (**C-E**) SDS-PAGE immunoblotting of p62 (62 kDa; mouse monoclonal 2C11) in whole-fraction extracts of piriform cortex and amygdala tissues at depletion, acute repopulation (*n* = 6 sex-balanced mice per group for a total *n* of 24 in **C** and **D**), or long-term repopulation stages (*n* = 11 PBS/control diet, 16 PFF/control diet, 8 PBS/PLX5622, 11 PFF/PLX5622 in **E**; all immunoblots of this run are in **Figure S20**). (**F**) Side-by-side SDS-PAGE/immunoblotting of all three animal cohorts (13.5, 15, and 18.5-month-old; *n* = 24 mice, 6 per group for acute depletion and acute repopulation cohorts; 42 mice for long term repopulation stage: PBS/control diet = 9, PFF/control diet = 15, PBS/PLX5622 = 7, and PFF/PLX5622 = 9) to assess insoluble p62 (mouse monoclonal 2C11) band as a fraction of the protein loading control (REVERT Total Protein) in ultracentrifuged and detergent-fractionated piriform cortex and amygdala extracts (all immunoblots of this run are in **Figure S15A**). Three-way ANOVA/Bonferroni testing (SPSS) as a function of survival period (time), chow type, and infusate. (**G-H**) Four-month-old CD1 mice were fed control or PLX5622 (1200 ppm) chow for 12 days and infused bilaterally in the dorsal and ventral AON (see Methods) with infusions of 0.53 μg (1 μL) ATTO_647_ PFFs or 1 μL PBS, six weeks after dietary drug withdrawal. Twenty-four hours later, brain tissues (without cerebella) were subjected to flow cytometry to detect microglial engulfment of ATTO_647_PFFs (total *n* = 40: PBS/control diet *n* = 12, ATTO_647_PFFs/control diet *n* = 14, and ATTO_647_PFFs/PLX5622 *n* = 14). For exclusion criteria, see Methods. (**I**) Gating strategies to distinguish microglial cells engulfing ATTO_647_PFFs. (**J**) Quantification of CD45+CD11b+TMEM119+ (triple-positive) microglial cells housing ATTO_647_PFF+ signal, as a fraction of total CD45+CD11b+TMEM119+ (triple-positive) microglial cell counts; CD45+CD11b+TMEM119+ (triple-positive) microglial cells with ATTO_647_PFF+ signal, as a fraction of total ATTO+ objects, ATTO_647_PFF+ median fluorescence intensity in CD45+CD11b+TMEM119+ (triple-positive) microglial cells, and CD45+CD11b+TMEM119- macrophage cells with ATTO_647_PFF+ signal, as a fraction of total CD45+CD11b+TMEM119- macrophage cell counts. Data in **C-E** and **J** were analyzed by two-way ANOVA/Bonferroni. Scatterplot bar graphs with means + 95% confidence intervals are graphed, with *p* values ≤ 0.1000 and an alpha threshold for statistical significance set at 0.0500. Full ANOVA tables with sums of squares and degrees of freedom are in **Figures S13, S15**, and **S20**.

Given the spatial overlap of p62+ and pSer129 αSyn+ aggregates in **Figure 8B**, and the main effect of the experimental disease on p62 levels as well its apparent temporal dependency in **Figures 8C-E**, we capitalized on the ultracentrifugation of Triton X100-extracted limbic allocortex tissues, to assess insoluble p62 levels simultaneously in all animal cohorts (*i.e.*, in the same immunoblotting run; three-way ANOVA in **Fig. 8F/S15A**). As expected, PFF infusions raised insoluble p62 levels, but the Bonferroni-adjusted pairwise comparisons for PBS versus PFF mice were only statistically significant during acute repopulation and long-term depletion stages. A modest tendency toward higher p62 levels in PFF mice of the long-term compared to depletion stages was observed under control dietary conditions (*p* = 0.099), but there was no intervariable interaction between the type of dietary chow and other factors (experimental disease or time). The only main effects in the ANOVA table were due to survival period (time) and PFF exposure, and PLX5622 chow exerted no impact according to pairwise comparisons (**Fig. 8F/S15A**). In other words, the boost in p62 insolubility with PFFs was not alleviated by PLX5622 at *any* of the three timepoints (**Fig. 8F/S15A**). Alongside the neutral observations of **Figure 5F** (**S15B**), the null hypothesis that insoluble αSyn and p62 formations are not cleared more (or less) effectively by repopulating microglia/macrophages was thus accepted.

Given a lack of support for the lasting therapeutic potential of a transient myeloid cell depletion event in mice living to 18.5 months of age, we deepened our investigation of microglial function, six weeks following 12 days of PLX5622 exposure, using an independent animal cohort (**Fig. 8G-H**). Mice of both sexes were transiently fed PLX5622 for 12 days, six weeks prior to stereotaxic infusions of fluorescent ATTO_647_ PFFs, and flow cytometry was used to calculate the fraction of microglia that had engulfed fluorescent PFFs, out of all microglia within the brain (with cerebella removed). Gating strategies, fluorescence-minus-one (FMO) controls, and the evaluation of TMEM119^+^ myeloid cells in brain versus spleen tissues are in **Figure S13**. Withdrawal of PLX5622 for six weeks did not affect the fraction of CD45^+^CD11b^+^TMEM119^+^ microglia that had engulfed PFFs, the fraction of fluorescent PFFs engulfed by microglia, and the median or mean fluorescence intensities of PFFs within microglia (**Fig. 8I-J/S13F-I**). Unexpectedly, the fraction of macrophages (CD45^+^CD11b^+^TMEM119^-^ cells) that had engulfed fluorescent PFFs was lower after PLX5622 withdrawal compared to control dietary conditions in female mice (**Fig. 8J/S13H**). These findings run contrary to the expectation that microglia/macrophage engulfment of aggregates is boosted by myeloid cell repopulation following PLX5622 withdrawal.

As flow cytometry data were gathered from the entire brain after cerebellar removal, whereas the immunostaining on fixed tissues in **Figure 7G** was limited to cortical amygdalae, there may be regional differences in myeloid cell engulfment properties or differential engulfment of ectopic fibrils versus the endogenously phosphorylated αSyn+ aggregates. pSer129 αSyn+ structures are believed to form endogenously,^69^ whereas the recombinant PFFs are not phosphorylated (*e.g.*, see lanes loaded with recombinant αSyn monomers in immunoblots of **Fig. S15B**). In addition, the animals used for flow cytometry were younger (four months of age) than those used for immunostaining (15 months old). Although young animals are expected to display more phagocytic potential compared to aging mice, the microglia-rejuvenating properties of transient PLX5622 ought to be evident across different ages, CNS subregions, and aggregate subtypes—if there is any likelihood of clinical translation. Considering the latter argument and all data in hand, we accepted the null hypothesis that transient PLX5622 does not *reliably* improve aggregate engulfment by microglia or CNS macrophages.

### Impact of PLX5622, Lewy body disease, and PFFs on galectin-3 in microglia/macrophages

Considering that knockdown of p62 can induce cellular senescence more effectively than depletion of ATG5 or ATG7 (see Fig. S4 of ^110^), we reanalyzed single-cell RNA sequencing data from the Zhan *et al.*^91^ report (GSE150169), in which murine microglia expressing *Lgals3* were shown to be resistant to CSF1R inhibition using 1200 ppm PLX5622 chow for 14 days, with or without two additional days of drug withdrawal. *Lgals3* encodes the β-galactoside-binding galectin-3 (formerly Mac2). Besides serving as an established marker of damaged lysosomes,^111–113^ *LGALS3* is a marker of cellular senescence in CNS tissues, according to SenNet guidelines.^89^ Aside from the expected expression of *Lgals3* in the Zhan *et al.* dataset,^91^ other select markers of senescence, including *Cdkn1a* and *Cdnk2a* (encoding *p21^WAF1/CIP1^* and *p16^INK4a^* respectively), were upregulated in microglia surviving 14 days of PLX5622 chow administration at 1200 ppm (**Fig. 9A-B**). Notably, microglia remaining after 14 days of PLX5622 administration also expressed the cell proliferation marker *Mki67* (see volcano plots in **Fig. 9A**), which may be viewed as paradoxical, but we speculate that the most PLX5622-resistant cells proliferate in an attempt to fill the vacated myeloid cell niche, even during periods of CSF1R inhibition.

**Figure 9:**
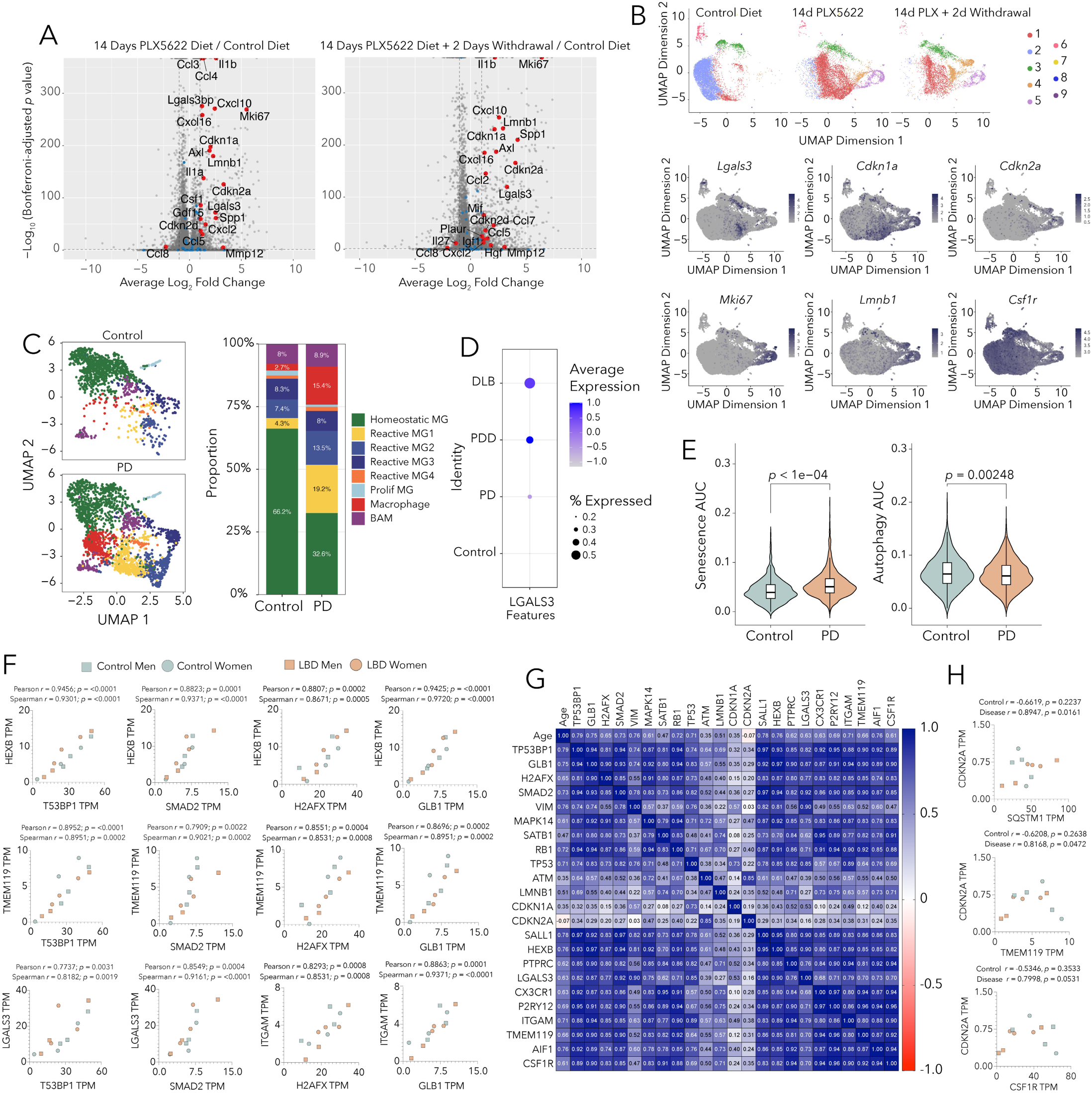
Transcriptomic Analyses of Murine and Human Microglia Under Conditions of CSF1R Antagonism or Lewy Body Disease. (**A-B**) Single-cell RNA sequencing data^91^ (reanalysis of GSE150169) from mice fed for 14 days with 1200 ppm PLX5622 chow or subjected to two days of drug withdrawal (after 14 days of 1200 ppm PLX5622 chow) were reanalyzed for differentially expressed genes (DEGs) compared to mice fed control diets. Volcano plots of DEGs are in **A**, showing significantly up- or downregulated senescence^89^ transcripts in red (list from **Table S3**). Unchanged senescence transcripts are in blue, and all remaining (non-senescence) transcripts are in gray. Panel **B** shows UMAP plots of Seurat cell clusters from the same dataset (top) and expression levels and clustering (bottom) of select senescence-associated genes, with higher expression shown as deeper blue in heatmap. (**C**) UMAP of human myeloid cell subclustering into six populations (homeostatic microglia (MG), reactive or proliferative MG, and macrophages (MΦ)) with stacked bar graphs of % cells per subcluster. Single-cell RNAs sequencing data gathered from six PD and six healthy control human prefrontal cortices^114^ (reanalysis of GSE202210). (**D**) Dotplot of average expression of *LGALS3* in microglia as a function of Lewy body disease subtype^115^ (reanalysis of single-cell data of GSE178146). (**E**) Violin plots of AUCell scores for senescence-related^89^ or autophagy-related^90^ markers, comparing the transcripts listed in **Table S3** in microglia of PD versus control samples (GSE202210 dataset^114^). (**F-H**) Our bulk RNA sequencing data from six patients with Lewy body disease and six unaffected controls^90^ (GSE297212) were reanalyzed for correlations between markers of microglia and senescence. Please also see **Figures S16** and **S18**.

We then mined published transcriptomic data from RNAseq datasets comparing patients with Parkinson’s disease (PD), Parkinson’s disease dementia (PDD), and dementia with Lewy bodies (DLB) to non-neurological controls (GSE202210^114^ and GSE178146^115^). Increases in macrophages and diverse subtypes of reactive microglia^95^ were noted in the dorsolateral prefrontal cortices (Brodman Area 9) of subjects with late-stage PD, as previously reported^114^ (**Fig. 9C**). Based on the SenNet gene list^89^ (**Table S3**), the expression AUC of senescence markers was generally upregulated in microglia in late-stage PD, whereas autophagy genes^90^ (**Table S3**) were downregulated (**Fig. 9E/S18A-B**). However, regional differences and disease-specific patterns were noted, as autophagy gene expression was *upregulated* in the anterior cingulate gyri of DLB subjects, while senescence genes showed only a modest tendency toward upregulation in this brain region (two-sided *p* = 0.0549; **Fig. S18C**). In analyzing microglial expression of *LGALS3*, we noted a minute proportion of cells expressing this gene (**Fig. 9D**), possibly due the single-nuclear RNA sequencing method.^114^ Nonetheless, slightly more microglia expressed higher *LGALS3* transcripts in Lewy body disease (**Fig. 9D**).

Given the pro-senescence functions of galectin-3,^89^ particularly in microglial cells,^116^ and its prominence in the PLX5622 dataset from Zhan *et al.*, we reanalyzed our previous human bulk RNA sequencing data^56^ (GSE297212) to determine if galectin-3 is indeed associated with lysosomal function within limbic structures. In the human OB, *LGALS3* mRNA was correlated with several autophagy-associated transcripts,^90^ including *CTSD, LAMP1,* and *NBR1* (**Fig. S16A**), which were correlated in turn with the *SQSTM1* transcripts that encode the autophagy adaptor p62 (**Fig. S16B**). *LGALS3* was associated with other (albeit not all) senescence markers,^89^ such as *H2FAX, SMAD2*,^117^ *RB1,* and *MDM2* (**Fig. S16C**). *LGALS3* mRNA was also notably correlated with select markers of microglia (*HEXB*),^118^ leukocytes (*CD14*), and immune signaling (*TLR4*, *MERTK*; **Fig. S16D**). In turn, microglial marker *HEXB* was correlated with multiple senescence transcripts (*TP53, RB1, NFATC2*^119^, *MDM2*, and *SMAD2*^117^; **Fig. S16E-F**) as was the pan-leukocyte marker *PTPRC*, which encodes CD45, and the mononuclear phagocyte marker *MSR1,* also known as CD204^120^ (**Fig. S16G-H**). The *LGALS3* transcripts were also linked to *SQSTM1,* and the latter transcripts were correlated with senescence transcripts *NFATC2*^119^ and *SMAD2*^117^ (**Fig. S16I**). Multiple associations were thus noted between transcriptional markers of myeloid cells, autophagy, and cellular senescence in the human olfactory bulb, consistent with the mononuclear phagocyte system serving as a major janitorial force in this forebrain structure.

A similar survey was performed for human amygdala transcripts from our published datasets.^56^ In the latter limbic structure, robust correlations were noted for microglial transcripts *HEXB* and *TMEM119* with senescence markers *T53BP1, SMAD2, H2AFX,* and *GLB1* (**Fig. 9F**). *LGALS3* was also associated with *T53BP1* and *SMAD2*, while *H2AFX* and *GLB1* were correlated with the myeloid cell marker *ITGAM* (**Fig. 9F**). Several of these markers were correlated as expected with the age of the patient at death (**Fig. 9G**). Other canonical senescence markers, such as *CKDN2A*, were not correlated with target mRNAs—until stratification into Lewy body disease samples (**Fig. 9H**).

Given the prominence of *LGALS3* in the RNA-sequencing datasets from human Lewy body disease patients and PLX5622-treated mice, we then stained ATTO_647_ PFF-infused mice for galectin-3 and Iba1. Extensive colocalization of the ectopic fibrils with galectin-3 was noted in Iba1+ cells (**Fig. 10A, 10Bi-Bii**). The observation of galectin-3 colabeling with fluorescent PFFs in z stacks also extended to endogenous pSer129 αSyn+ objects, in mice infused with nontagged PFFs four weeks or 10.5 months earlier (**Fig. 10Biii, 10C-D**). As we noted before,^121^ the Iba1+ cells containing ectopic or endogenous pSer129 αSyn+ objects also housed the neuronal marker NeuN, suggestive of efferocytosis of dying neurons (**Fig. 10C-D**).

**Figure 10:**
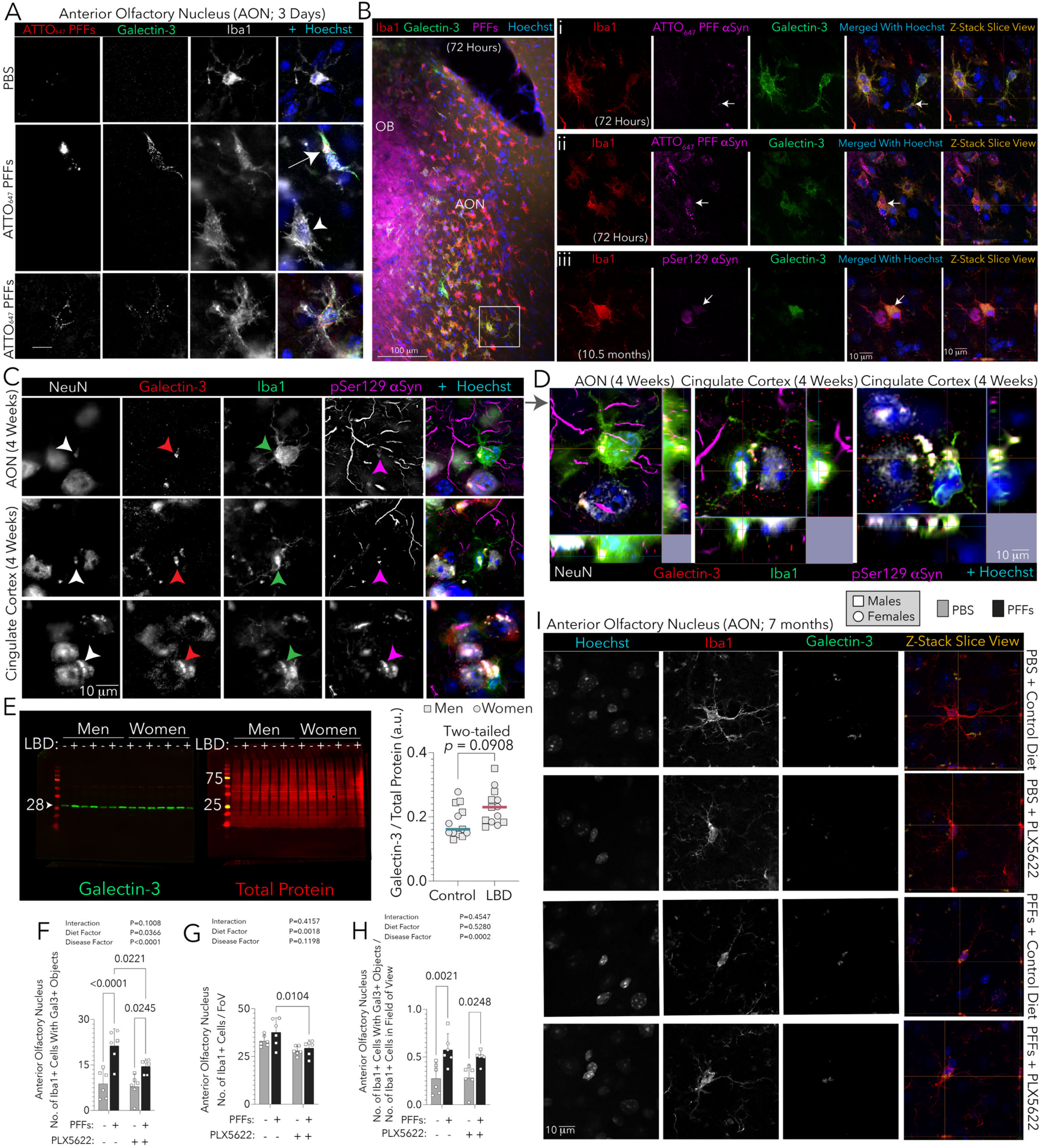
Transient CSF1R Inhibition Does Not Diminish PFF-Induced Colocalization of Galectin-3 in Iba1+ Myeloid Cells. (**A**) Three-month-old CD1 mice were bilaterally infused in the OB/AON with 0.26 μg (in 1 μL PBS) ATTO_647_PFFs or with 1 μL PBS (*n* = 4 PBS and 4 PFF sex-balanced mice). Three days after PBS/ATTO_647_PFF infusions, brains were harvested and sagittal sections were immunostained for Iba1 (goat ab5076) and galectin-3 (rabbit 14979-1-AP). Images were captured using the same camera and software settings for PBS and ATTO_647_PFF-infused mice, with a 100× oil objective on an Olympus IX83 microscope. The arrow in **A** points to an Iba1+ cell housing PFFs and galectin-3, whereas the arrowhead in **A** identifies a myeloid cell with neither PFFs nor galectin-3. Panel **B** shows a 20× image centered in the dorsal AON (left) and *z* stacks at 60× (3× zoom) acquired with a Ti_2_ Eclipse inverted A1r confocal microscope under oil immersion (**Bi-Bii**). The inset in **B** is magnified in **Bi**. In **Biii**, sagittal brain slices of PFF-infused/control diet mice from the long-term repopulation cohort (18.5 months old) were immunostained for galectin-3 (14979-1-AP), Iba1 (goat ab5076), and pSer129 αSyn (mouse Clone 81A). In **B**, white arrows point to Iba1+ cells (PFFs also invade non-Iba1+ cells, as in Figure 4 of Leak *et al.* 2024^121^). (**C-D**) Thirteen-month-old CD1 mice were bilaterally infused in OB/AON with 5 μg PFFs in 1 μL PBS (n = 8 PFF-infused females). Four weeks later, sagittal brain slices were collected and immunostained for NeuN (ABN90), Iba1 (ab5076), galectin-3 (14979-1-AP), and pSer129 αSyn (Clone 81A), and *z* stacks from the dorsal AON and cingulate cortex were acquired with a 100× objective under oil immersion on an Olympus IX83 microscope. Arrows indicate NeuN, galectin-3, and pSer129 αSyn signal colocalization in Iba1+ cells. Z slices are shown in panel **D**. (**E**) Human OB/AON extracts (control and LBD patients, *n* = 26; 13 per group) were run on SDS-PAGE to assess galectin-3 (∼28 kDa band) as a fraction of the loading control (REVERT Total Protein). Data are graphed as scatterplots with medians and analyzed by the two-tailed Mann-Whitney *U*. Full sets of blots are in **Figure S19**. For demographic information, see Table S4 (**F-I**) Sagittal brain slices from the 15-month-old cohort (*n* = 6 sex-balanced mice per group for a total *n* of 24) in Figure 3A (7 months post PBS/PFF infusion and 6 weeks after control/PLX5622 diet withdrawal) were stained for Iba1 and galectin-3 as above. For premature deaths and exclusion criteria, see Methods and **Table S1**. Three z stack confocal images of the dorsal AON were captured per mouse (72 images in total) at the same camera and exposure settings on a Ti_2_ Eclipse inverted A1r confocal microscope and subjected to quantification (Imaris) of Iba1+ cells containing galectin-3, total Iba1+ cells, and Iba1+ cells containing galectin-3 as a fraction of the total number of Iba1+ cells. Data in **F-H** were analyzed by two-way ANOVA/Bonferroni and graphed as scatterplot bar graphs with means + 95% confidence intervals. *p* values ≤ 0.1000 are shown and the alpha threshold for statistical significance equaled 0.0500. Full ANOVA tables with sums of squares and degrees of freedom are in **Figure S9**.

In our bulk tissue extracts of the human OB, a modest trend towards higher galectin-3 levels was noted in Lewy body disorders, irrespective of sex (**Fig. 10E/S19**), extending prior observations that high levels of serum galectin-3 are associated with greater risk of Parkinson’s disease.^122^ Galectin-3 levels were not correlated with postmortem interval (Spearman *r* = 0.0205, *p* = 0.9207) or age at death (Spearman *r* = 0.0778, *p* = 0.7055). In contrast to the OB, the amygdala tissues of our Lewy body disease cohort showed no change in galectin-3 levels compared to controls (not shown).

In our *in vivo* model, Iba1+ cells housing galectin-3 were increased as expected by PFF exposure (**Fig. 10F-I/S9G**), but when the cells dual-labeled for Iba1 and galectin-3 were expressed as a fraction of total Iba1+ cells in the same fields of view, PLX5622 withdrawal exerted no impact in the acute repopulation cohort (**Fig. 10H/S9I**). The latter observations on galectin-3 immunopositive profiles support our conclusion that, although myeloid cell repopulation transiently lowers αSyn aggregates, there is no *sustained* impact on the insolubility of pSer129 αSyn (**Fig. 5F/S15B**) or p62 (**Fig. 8F/S15A**).

## Discussion

Microglia are presumed to modulate the progression of Lewy body disease by loss of their defensive roles and gain of toxic, disease-associated phenotypes.^11,17,24,123–127^ In experimental models, αSyn released from neurons is cleared by microglial autophagy, but excess αSyn can also obstruct autophagic digestion,^23,24,123,124^ and the microglia that are saturated with excess αSyn may then spread αSyn through exosomes^22,128,129^ or tunneling nanotubes.^130^ Therefore, we speculate that the mononuclear phagocyte system of the CNS suffers functional exhaustion in Lewy body disease, and we tested if a myeloid cell depletion/repopulation event initiated by transient CSF1R antagonism partially alleviates α-synucleinopathic lesions after behavior deficits emerge in the PFF model. Our findings demonstrate higher α-synucleinopathy immediately following myelodepletion. Given that merely 12 days of oral exposure to PLX5622 acutely increased αSyn insolubility and aggregate counts in the amygdala, CNS myeloid cells appear to partly suppress α-synucleinopathy even across brief (12-day) aggregate-turnover intervals. The supposition that myeloid cells subdue Lewy-like pathologies is further reinforced by the reduction of αSyn+ (and p62+) histopathological markers during the acute repopulation stage, but the latter effect faded with time and/or aging. Furthermore, during the long-term repopulation stage, 18.5-month-old mice subjected to PFF infusions and dietary PLX5622 displayed hints of *worse* αSyn insolubility and neurotoxicity. Thus, temporary loss of trophic stimulation, followed by myeloid cell proliferation upon reinstatement of CSF1 ligand binding, may drive microglia towards destructive phenotypes with aging and/or the passage of time.

Upon reanalyzing published single-cell RNA sequencing datasets,^91^ we noted that 14 days of PLX5622 exposure is associated with select markers of cellular senescence in murine microglia (*e.g.*, *Cdkn1a* and *Cdkn2a* in **Fig. 9A**). Although microglia are structurally plastic, disease/age-related accrual of damage can force proliferative cells towards the Hayflick limit of cell division, whereupon they lose their customary functions and adopt a senescence-associated secretory phenotype (SASP).^131–137^ Acute senescence is critical for tumor deterrence, embryonic development, and wound healing, but these adaptive qualities are distinct from chronic senescence, in which dysfunctional cells are not cleared and acquire abnormal shapes and spew SASP factors. Although senescent microglia share some similarities with disease-associated microglia (DAMs),^138–141^ we did not expect *all* senescence markers to shift uniformly in diseased microglia, because the conflicting data on adaptive versus maladaptive roles of microglia^142^ are likely to reflect heterogeneity in senescent cell subtypes. Given the dynamic relationship between neuroimmune cells and proteinopathy, we speculate that microglia can be simultaneously protective and destructive to different aspects of proteostasis in a single disease, patient, or cell. Coexpression of “inflammatory” and “anti-inflammatory” markers^143,144^ would then not be surprising.

Senescence has been already modeled by others in PFF-treated cultured cells as well as PFF-infused senescence-accelerated mouse-prone 8 (SAMP8) mice.^145–147^ Establishing senescence-associated phenotypes requires multimodal techniques,^89,148–150^ preferably with multivariate statistical testing of β-galactosidase activity on fresh-frozen tissues, lipofuscin content with Sudan Black, telomere attrition, RNA sequencing, and protein-level confirmation of the induction of multiple senescence genes. In our animal model, antibodies tested against p16^Ink4a^ and p21^Waf1/Cip1^ (respectively encoded by *Cdkn2a* and *Cdkn1a*) failed quality control measures, and the phrase “dysmorphic microglia” is thus more appropriate than the laden “senescence” term.

Rather than asserting senescent cell states, we have concentrated on *LGALS3*/galectin-3, functional engulfment properties, and structural dysmorphism in microglia. *LGALS3* is a Parkinson’s risk gene per genome-wide association studies.^151^ Although *LGALS3* is an established marker of senescent and disease-associated microglia in murine white matter,^116^ galectin-3 likely exerts pleiotropic functions (as do many proteins). Typically cytosolic, galectin-3 is also housed in the nucleus and plasma membrane, and it can be secreted into the extracellular matrix.^152^ These diverse locations reflects its roles as both a pattern-recognition receptor and damage-associated molecular pattern or alarmin.^153,154^ In experimental models, galectin-3 mediates the extracellular release of αSyn upon lysosomal damage *in vitro*^155^ and amplifies αSyn-associated toxicity *in vivo* according to genetic knockout studies.^156^ In humans, galectin-3 forms a corona around human Lewy bodies^157^ and is elevated in PD patient blood samples,^158,159^ where its concentration is coupled to Hoehn and Yahr clinical scores.^160^ In our animal model, abundant galectin-3 was detected alongside fluorescent PFFs as well as pSer129 αSyn+ objects inside the boundaries of Iba1+ somata, but the fraction of Iba1+ cells housing galectin-3 was unmodified by PLX5622. These negative findings support Zhan and colleagues’ assertion that *Lgals3*-expressing microglia resist CSF1R inhibition,^91^ and they do not support a ‘senolytic’ role for PLX5622.

Although robust (∼80 %) depletion of microglia amplifies the cell-to-cell transfer of αSyn in the murine basal ganglia,^161^ Stoll *et al.* found that chronic CSF1R treatment for two or six months did not affect nigral neurodegeneration after intrastriatal PFF infusions.^106^ In the latter study, the CSF1R antagonist PLX3397 was delivered chronically to three-month-old male rats, beginning immediately after (and/or one week before) intrastriatal PFF infusions. The authors concluded that microglia sensitive to α-synucleinopathy are resistant to chronic CSF1R blockade but also that “long term microglial depletion may be detrimental through induction of a proinflammatory phenotype in remaining microglia.” In addition, a modest increase in nigral pSer129 αSyn+ inclusions was discovered after six months of PLX3397 delivery in PFF-infused mice (Fig. 7b in Stoll *et al.*^106^). We observed worsening of Lewy-related pathologies with only 12 days of PLX5622 exposure, as well as reduction of αSyn+ and p62+ aggregates during the acute repopulation stage, but the PFF-induced αSyn burden returned to levels observed under control dietary conditions or were slightly elevated five months after drug withdrawal. The largely neutral data collected during the long-term repopulation stage are thus partly in line with the Stoll report and confirm the importance of evaluating both spatially and temporally specific responses to PFF exposure and PLX5622 administration.

Previous work in a model of tauopathy revealed that the timing of application of PLX5622 differentially affected pathological responses such as cognitive dysfunction, astrocyte reactivity, and hippocampal layer vulnerability.^162^ Considered together with the present findings and our work on PLX5622 as an intervention in old mice,^50^ the stage of the experimental disease during which myeloid cells are depleted seems instrumental in the response to CSF1R antagonism. In an Alzheimer’s disease model, the beneficial impact of myelodepletion and repopulation also depended on the degree of β-amyloid plaque load and age.^163^ Accordingly, aging myeloid cells of the CNS have lower proliferation capacities, alongside suppression of the identity genes *Hexb*, *Cx3cr1*, *Tmem119*, *Sall1*, and *Fcrl2*.^164^ Therefore, we believe that excessive cell division may have detrimental sequelae when combined with immune cell exhaustion in the final phases of life.^165^

Although cellular senescence is distinct from aging per se,^132,135,166^ our suppositions are in line with a preprint from Yamada *et al.*, in which microglial repopulation four weeks following month-long administration of PLX3397 impaired visual discrimination learning and attentional capacity in aging mice (67-84 weeks old) compared to young mice (4-8 weeks old).^164^ Additionally, Munro *et al.* showed that microglial deficiency in aging *Csf1r^ΔFIRE/ΔFIRE^* mice causes white matter to disintegrate, alongside thalamic atrophy, macroglial and endothelial dysfunction, and tissue calcification.^167^ Administration of the CSF1R antagonist BLZ-945 for 21 days in young (3 months), middle-aged (12 months), and old (18-22 months) mice was shown to upregulate proinflammatory genes in the aged mice following seven days of drug withdrawal, with enlargement of microglial somata and loss of branching.^168^ Elmore and colleagues similarly demonstrated loss of microglial branching complexity after PLX5622 withdrawal, but some of these features resolved over time in regionally specific manners;^169^ thus, 21 days of PLX3397 withdrawal reversed the earlier (14 days post-withdrawal) loss of microglial branching in the neocortex, whereas hippocampal microglia continued to display fewer ramifications in their hands. A similarly selective vulnerability of the hippocampus to CSF1R antagonism may explain our findings in the limbic allocortex, which spans from the rostral cortex of the AON^170^ and the piriform region to caudal recesses of the hippocampal formation.

Several limitations of our work must be recognized, particularly the single-housing of CD1 males (to prevent lethal aggression) vis-à-vis the social group-housing of females. For this reason, sex differences are not emphasized herein. Nonetheless, the *absence* of sex differences in Iba1+ cell depletion in **Figure 2E-F** (**S4A, S4E-F, S5A**) is notable in light of reports that male C57BL/6J mice responded to the less selective^47^ CSF1R blocker, PLX3397, with greater myeloid cell depletion than females.^171^ In contrast, male Sprague Dawley rats responded to ten days of 1200 ppm PLX5622 chow with less Iba1+ CNS cell depletion than females.^172^ In our prior work, PLX5622 led to more robust microglial repopulation in female mice (Figure S4 in Bhatia *et al.*^50^). Adding further complexity to the subject of sex, our females consumed less PLX5622 chow than the control diet, whereas males seemed insensitive to possibly aversive flavors of the PLX5622 compound (**Fig. S5C**). Spangenberg *et al.* described sex differences in the pharmacokinetic properties of PLX5622 in rats (see their Table S5^47^). Thus, more work on the intersection between sex and age in the pharmacokinetic and pharmacodynamic profiles of CSF1R antagonists seems warranted.

Previously, we reported higher pSer129 αSyn+ aggregate densities in PFF-infused males than females but no sex difference in the insolubility of αSyn.^50,51,55^ However, mice used in those assessments were relatively young (*e.g.*, 3 months at PFF infusion and 9 months at assay^51^) and may have benefited from higher plasma estrogen, or they were sacrificed within only two to three months following PFF infusions.^50,55^ Postmortem brain samples from women with Lewy body disease (likely postmenopausal) display denser α-synucleinopathy compared to samples from diseased men, albeit in regionally specific manners.^173,174^ Despite much controversy on the cognitive and psychiatric impacts of sex,^175,176^ women with dementia with Lewy bodies suffer significantly more cognitive impairment than men.^177–180^ Accordingly, spatial reference memory was impeded by limbic-centered α-synucleinopathy in our female CD1 mice.

The second major limitation relates to statistical underpowering of the behavior tests during the PLX5622 arm of the study, partly due to housing constraints. Our analysis to date suggests that some of the behavioral, histopathological, and biochemical differences between PBS and PFF mice wane over long survival periods, but these differences must be examined methodically as a function of age at the time of PFF infusion *versus* the passage of time since the infusion (Landes *et al.*, in progress). If behavioral and histological changes peak within a few months following PFF infusions and decline thereafter, the lack of positive impact of PLX5622 in the late repopulation stage nearly a year post-surgery could reflect an equilibrium, plateau, or post-peak decline of pSer129+ α-synucleinopathic formations. The histologic measurements of pSer129 αSyn+ objects in the intrastriatal PFF model of Patterson *et al.*^181^ peaked within a few months, in regionally specific manners (see their Figures 3 and 7). Based on our analyses (Landes *et al.*, in progress), pSer129+ α-synucleinopathic formations in the AON are higher six weeks after retrobulbar PFF infusions compared to five and ten months post-surgery. However, the application of pSer129 αSyn antibodies to rapidly-fixed cells or tissues is expected to capture both soluble and insoluble forms of αSyn, unless applied after recombinant proteinase K or phosphatase treatment.^182^ In our model, the biochemical impact of PFFs on the insoluble αSyn and p62 fractions were temporally constrained, rising in a relatively delayed fashion, particularly for p62 (the main effects of ‘time’ in the ANOVAs of **Figures 5F** and **8F** were significant at *p* < 0.001 and *p* = 0.0168, respectively).

These collective observations reflect a temporal evolution of Lewy-related pathologies, possibly due to progressive maturation of *in vivo* aggregate assemblies. We speculate that the insoluble fraction of αSyn waxes (and wanes) before the maturation of p62-associated inclusions, and that mature inclusions exert less toxicity on neuronal structure and behavioral function—particularly if they leach fewer soluble oligomers and cell death is not instigated in the majority of affected neurons.

In our memory tests, it is possible that mice remember a lack of appetitive rewards and progressively lose interest in engaging with their relatively neutral testing environs. Although inclusion of PBS mice in our full-factorial statistical design tempers this caveat to some degree and the long interval between behavior tests makes it an unlikely confounder, the aging process is known to depress exploratory locomotor behaviors, possibly masking the impact of PFFs over our experimental timeframe.

A third caveat is that the recombinant murine PFFs are limited as tools for modeling Lewy body disease, as discussed in Woerman and Luk, 2024.^183^ Despite the aforementioned limitations in our murine model of Lewy body disease, we believe it remains important to evaluate microglia in whole animals, in the context of an intact immune system, with a circulating monocyte pool. Moreover, psychiatric/cognitive deficits are not measurable in cell culture, rendering animal work an essential element of preclinical work on neurological disease.

## Conclusions

The benefits of refreshing the myeloid cell niche with a depletion/repopulation event faded as animals age and the experimental disease festered over ten months. It is possible that transient depletion induced a secondary seeding event, instigating a delayed, additional bout of limbic α-synucleinopathy by five months post-PLX5622 withdrawal, masking any benefits of microglial rejuvenation. PLX5622 withdrawal initially lowered p62+ and αSyn+ inclusion load but failed to consistently improve the engulfment properties of microglia and macrophages or lower the biochemical insolubility of p62 and αSyn. PLX5622 withdrawal did not diminish the PFF-induced surge in the proportion of microglia/macrophages harboring the lysosomal damage marker, galectin-3, consistent with prior reports of lysosomal membrane perforation by αSyn aggregates.^184–188^ A lack of sustained efficacy of PLX5622 cannot be explained by failure to repopulate Iba1+ somata after drug withdrawal, as myeloid cell densities had returned to the levels observed under control diet conditions. On the other hand, PLX5622 did not alleviate the profound loss of Iba1+ branch complexity after PFF exposure. Thus, we conclude that one cycle of transient PLX5622 administration does not lessen the burden of dysmorphic myeloid cells after αSyn becomes imbedded in the limbic forebrain.

If PLX5622 withdrawal fails to relieve dysmorphic/dysfunctional states in diseased microglia, it stands to reason that CSF1R antagonism may not work as a standalone therapy against Lewy-related pathologies. Any *additional* treatments of PLX5622 (in mice who no longer reap the benefits of the first PLX5622 cycle) would then also not be useful. Prior work on aging mice demonstrated that CSF1R antagonist withdrawal partially rejuvenated the myeloid cell niche,^34^ but expansion of microglia/macrophage numbers following even one cycle of PLX5622 withdrawal may be a dual-edged sword, due not only to transient loss of trophic support but the metabolic demands of mitosis, which may accelerate telomere attrition, foster oxidative stress, and destabilize the genome. Further work is thus warranted, to test if myeloid cell depletion/repletion accelerates functional exhaustion of the mononuclear phagocyte system under proteinopathic conditions.

## List of abbreviations

ANOVA: analysis of variance
AOD: dorsal subdivision of anterior olfactory area
AOE: external subdivision of anterior olfactory area
AON: anterior olfactory nucleus
αSyn: alpha-synuclein
CSF1R: colony-stimulating factor-1 receptor
FoV: field of view
GEO: Gene Expression Omnibus
Iba1: ionized calcium-binding adapter molecule 1
OB: olfactory bulb
PFFs: preformed fibrils
pSer129: alpha-synuclein phosphorylated at serine 129
SAMP8: senescence-accelerated mouse-prone 8
SASP: senescence-associated secretory phenotype

## Declarations

### Ethics Approval

All the work in this study was approved by the Institutional Animal Care and Use Committee at Duquesne University.

### Consent for publication

Not applicable

### Availability of data and materials

Data will be made available upon reasonable request. Please email the corresponding author at. Hyperlinks to publicly archived datasets that were reanalyzed in the course of this study are as follows: https://www.ncbi.nlm.nih.gov/geo/query/acc.cgi?acc=GSE202210 https://www.ncbi.nlm.nih.gov/geo/query/acc.cgi?acc=GSE297212 https://www.ncbi.nlm.nih.gov/geo/query/acc.cgi?acc=GSE178146 https://www.ncbi.nlm.nih.gov/geo/query/acc.cgi?acc=GSE150169

## Authors’ contributions

- Creation of the first written draft: MA and RKL
- Revisions and scientific feedback: all authors
- Experimentation: MA, PCS, JJC, JRJ, VGM, KTJ, VSB
- Image and video analysis: MA, PCS, JJC, JRJ, VGM
- Graph construction and statistical analysis: MA, JRJ, BL, LL, KTJ, and RKL
- Supervision and funding acquisition: RKL (1R15NS130532 and 5R21NS141002)

## Acknowledgements

We are grateful for financial support from the National Institutes of Health (NINDS/NIA; 5R21NS141002 and 1R15NS130532). We thank the Fulbright Foundation, United States Educational Foundation, and the Higher Education Commission of Pakistan for funding Mr. Abbas’ graduate stipend, and to Ms. Piper Arnold of the Institute of International Education for administrative help. We are indebted to the Graduate School of Pharmaceutical Sciences and the Animal Care Facility at Duquesne University for supporting this work. We appreciate the meticulous animal care provided by Liesl Wiesen, Nicole Jasinski, and Lindsay Hudson, and for the thorough training on flow cytometry by Dr. Fei Xu. We thank Dr. John Pollock and Dr. Wenting Zhang for rigorous training on confocal microscopy and Imaris analyses. The confocal microscope at Duquesne University was supported by a grant from the National Science Foundation (DBI #1726368). Some schematics were created with a BioRender license to RKL.

