## Supplemental Files for "Repopulated Myeloid Cells Ultimately Lose Their Capacity to Intervene Against Entrenched Limbic Proteinopathy"

### **Table S1:** Flowchart of Animal Use and Exclusions

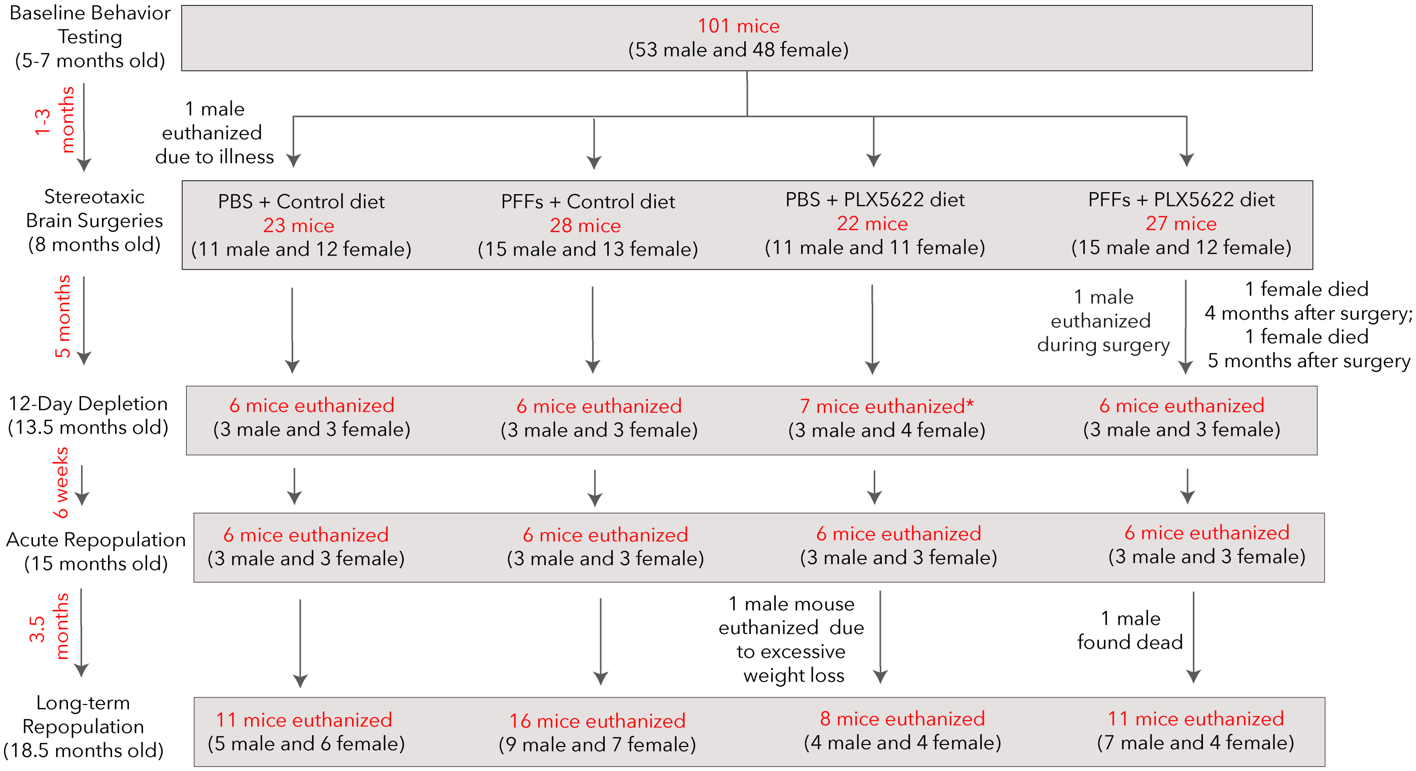



*The seventh mouse (female) in the depletion group was originally intended for the long-term repopulation group, but we had to euthanize it after 12 days of PLX5622 treatment, due to fight-related injuries. It was therefore used for biochemical assays (not for histological assays), as part of the 12-day depletion group, replacing one animal whose tissues were lost during sonication.

### **Table S2:** Primary and Secondary Antibodies

| No. | Primary Antibodies for IHC and WB (Clone) | Vendor | Catalog No. | Concentration |
| --- | --- | --- | --- | --- |
| 1 | Rabbit anti-pSer129 alpha-synuclein (EPY1536Y) | abcam | ab51253 | 1:800 WB, 1:1000 IHC |
| 2 | Mouse anti-alpha-synuclein (Syn1) | BD Bioscience | 610786 | 1:500 |
| 3 | Mouse anti pSer129 alpha-synuclein (81a) | BioLegend | 825701 | 1:500 |
| 4 | Rabbit anti-IBA1 | Wako | 016-20001 | 1:500 |
| 5 | Goat anti-IBA1 | abcam | ab5076 | 1:500 |
| 6 | Rabbit anti-IBA1 | Wako | 019-19741 | 1:500 |
| 7 | Goat anti-AIF-1/IBA1 | Novus | NB 100 1028 | 1:750 |
| 8 | Mouse anti-CD68 (KP1) | abcam | AB955 | 1:500 |
| 9 | Mouse anti-SQSTM1/p62 (2C11) | abcam | ab56416 | 1:800 |
| 10 | Rabbit anti-galectin3 | Proteintech | 14979-1-AP | 1:5000 WB, 1:500 IHC |
| 11 | Guinea pig anti-NeuN | Millipore | ABN90 | 1:6000 WB, 1:3000 IHC |

| No. | Flow Cytometry Antibodies (Clone) | Vendor | Catalog No. | Concentration |
| --- | --- | --- | --- | --- |
| 1 | PE-conjugated mouse anti-CD45 (30-F11) | BioLegend | 103106 | 1:150 |
| 2 | AF700-conjugated mouse anti-CD11b (M1/70) | Invitrogen | 56-0112-82 | 1:150 |
| 3 | PE-Cyanine-conj. mouse anti-Tmem119 (V3RT1Gosz) | Invitrogen | 25-6119-82 | 1:150 |

| No. | Secondary Antibodies | Vendor | Catalog No. | Concentration |
| --- | --- | --- | --- | --- |
| 1 | Donkey anti-rabbit 555 | Invitrogen / Thermo Fisher Scientific | A31572 | 1:500 IHC |
| 2 | Donkey anti-rabbit 488 | Jackson Immunoresearch Labs, Inc. | 711-545-152 | 1:300 IHC |
| 3 | Donkey anti-rabbit 647 | Jackson Immunoresearch Labs, Inc. | 711-605-152 | 1:300 IHC |
| 4 | Donkey anti-goat 546 | Invitrogen / Thermo Fisher Scientific | A11056 | 1:300 IHC |
| 5 | Donkey anti-mouse 488 | Jackson Immunoresearch Labs | 715-545-150 | 1:300 IHC |
| 6 | Donkey anti-mouse 647 | Jackson Immunoresearch Labs | 715-605-150 | 1:300 IHC |
| 7 | Donkey anti-mouse 680 | Jackson Immunoresearch Labs | 715-625-151 | 1:25000 WB |
| 8 | Donkey anti-rabbit 790 | Jackson Immunoresearch Labs | 711-655-152 | 1:25000 WB |
| 9 | Donkey anti-mouse 790 | Jackson Immunoresearch Labs | 715-655-150 | 1:25000 WB |
| 10 | Donkey anti-guinea pig 488 | Jackson Immunoresearch Labs | 706-545-148 | 1:300 IHC |
| 11 | Donkey anti-guinea pig 790 | Jackson Immunoresearch Labs | 706-655-148 | 1:25000 WB, 1:200 IHC |
| 12 | Donkey anti-goat 647 | Jackson Immunoresearch Labs | 705-605-147 | 1:300 IHC |
| 13 | Donkey anti-guinea pig 680 | Jackson Immunoresearch Labs | 706-625-148 | 1:25000 WB |
| 14 | Donkey anti-rabbit 680 | Jackson Immunoresearch Labs | 711-625-152 | 1:25000 WB |
| 15 | Donkey anti-goat 680 | Jackson Immunoresearch Labs | 705-625-147 | 1:25000 WB |

### **Table S3:** Senescence and Autophagy Markers

*SenNet Gene list captured on August 12, 2026, from the CNS and "Three Tissues" list of Table 1 in PMID: 38831121 / PMCID: PMC11578798 / DOI: 10.1038/s41580-024-00738-8*

*Autophagy gene list captured from PMID: 34728604 / PMCID: PMC8563709 / DOI: 10.1038/s41419-021-04121-9*

| SenNet Genes (CNS + 3 Tissues) | Autophagy Genes |
| --- | --- |
| *AXL* | *ATP6V1H* |
| *BCL2* | *ATG10* |
| *CCL2* | *ATG14* |
| *CCL3* | *ATG16L1* |
| *CCL4* | *ATG3* |
| *CCL5* | *ATG7* |
| *CCL7* | *ATG9A* |
| *CCL8* | *ATP6V0B* |
| *CDKN1A* | *ATP6V0D1* |
| *CDKN2A* | *ATP6V0D2* |
| *CDKN2B* | *ATP6V0E1* |
| *CDKN2D* | *ATP6V1C1* |
| *CSF1* | *BCL2* |
| *CSF2* | *CD63* |
| *CSF2RA* | *CLCN3* |
| *CSF3* | *CLCN7* |
| *CXCL1* | *CTSA* |
| *CXCL10* | *CTSB* |
| *CXCL12* | *CTSD* |
| *CXCL16* | *CTSF* |
| *CXCL2* | *CTSS* |
| *CXCL8* | *GAA* |
| *FAS* | *GABARAP* |
| *GDF15* | *GABARAPL1* |
| *GLB1* | *GBA* |
| *H2AX* | *GLA* |
| *HGF* | *GNS* |
| *HMGB1* | *HEXA* |
| *ICAM1* | *LAMP1* |
| *ICAM3* | *MAP1LC3B* |
| *IFNG* | *MCOLN1* |
| *IGF1* | *NBR1* |
| *IGFBP2* | *NEU1* |
| *IGFBP3* | *OPTN* |
| *IGFBP4* | *PINK1* |
| *IGFBP5* | *PSAP* |
| *IGFBP7* | *SCPEP1* |
| *IL17A* | *SQSTM1* |
| *IL1A* | *TPP1* |
| *IL1B* | *ULK1* |
| *IL27* | *ULK2* |
| *IL6* | *UVRAG* |
| *IL7* | *WDR45* |
| *INHA* | *WIPI1* |
| *LGALS3* | |
| *LGALS3BP* | |
| *LMNB1* | |
| *MACROH2A1* | |
| *MAPK14* | |
| *MIF* | |
| *MKI67* | |
| *MMP1* | |
| *MMP10* | |
| *MMP12* | |
| *MMP13* | |
| *MMP2* | |
| *MMP3* | |
| *MMP9* | |
| *MTOR* | |
| *NFKB1* | |
| *PCNA* | |
| *PLAUR* | |
| *SATB1* | |
| *SERPINE1* | |
| *SPP1* | |
| *STING1* | |
| *TGFB1* | |
| *TIMP2* | |
| *TNF* | |
| *TNFRSF1A* | |
| *TNFRSF1B* | |
| *TP53* | |
| *TP53BP1* | |
| *VEGFA* | |

### **Table S4:** Patient Demographics for Bulk RNA Sequencing Analyses

Top panel shows University of Miami dataset. Bottom panel shows the UCLA dataset (See our PMID 41702918[1]).

| Subject ID | Sex | Age | PMI (hrs) | Control or Disease | Neuropathological Diagnosis | Race | Ethnicity | Frozen Hemisphere |
| --- | --- | --- | --- | --- | --- | --- | --- | --- |
| Hct15HAUA006 | M | 65 | 21.80 | Control | Unaffected Control | White | Hispanic or Latino | Right |
| Hct15HBQA005 | M | 66 | 6.83 | Control | Unaffected Control | White | Hispanic or Latino | Right |
| Hct15HBCA003 | M | 83 | 25.00 | Control | Unaffected Control | White | Hispanic or Latino | Both |
| HctZZTA003 | M | 84 | 15.50 | Control | Unaffected Control | White | Not Hispanic or Latino | Both |
| HBKVA003 | M | 74 | 8.98 | Disease | Dementia with Lewy Bodies | White | Not Hispanic or Latino | Both |
| BEB18025A002 | M | 79 | 23.66 | Disease | Dementia with Lewy Bodies | White | Not Hispanic or Latino | Right |
| HBKZA003 | M | 80 | 28.00 | Disease | Dementia with Lewy Bodies | White | Not Hispanic or Latino | Left |
| HBKTA003 | M | 81 | 29.00 | Disease | Dementia with Lewy Bodies | White | Not Hispanic or Latino | Left |
| HctZZHA003 | F | 65 | 19.43 | Control | Unaffected Control | White | Not Hispanic or Latino | Both |
| HctZZCA003 | F | 82 | 14.20 | Control | Unaffected Control | White | Not Hispanic or Latino | Both |
| HctZZVA003 | F | 86 | 25.11 | Control | Unaffected Control | White | Not Hispanic or Latino | Both |
| HBJRA003 | F | 73 | 7.71 | Disease | Dementia with Lewy Bodies | White | Hispanic or Latino | Left |
| HBNMA003 | F | 79 | 20.95 | Disease | Dementia with Lewy Bodies | White | Not Hispanic or Latino | Both |
| HBNFA003 | F | 83 | 25.08 | Disease | Dementia with Lewy Bodies | White | Not Hispanic or Latino | Left |

| Subject ID | Sex | Age | PMI (hrs) | Control or Disease | Neuropathological Diagnosis | Clinical Diagnosis |
| --- | --- | --- | --- | --- | --- | --- |
| 3298 | M | 79 | 20.0 | Control | Recent cerebrum hypoxia | Cancer, prostate, renal failure (acute), diabetes type I |
| 3336 | M | 77 | 15.5 | Control | Cerebrum hypoxia (intermediate) | Heart attack, cancer, prostate |
| 3401 | M | 82 | 14.0 | Control | Minor aging changes | Congestive heart failure |
| 3345 | F | 82 | 12.9 | Control | Recent cerebrum hypoxia | Cancer, colon |
| 3795 | F | 72 | 14.0 | Control | Atherosclerosis (moderate), no evidence of metastatic carcinoma | Cancer, ovarian; Cancer, peritoneal |
| 3924 | F | 79 | 52.6 | Control | Multiple sclerosis (clinical) | Multiple sclerosis, MRSA, seizures disorder, chronic obstructive pulmonary disease, osteoporosis, paraplegic, hydrocephalus, gastroesophageal reflux |
| 4002 | M | 82 | 19.5 | Disease | PD, atherosclerosis | PD, Lewy body disease, depression, dementia, senile, atherosclerosis, sleep disorder, hypothyroidism |
| 4220 | M | 68 | 13.8 | Disease | AD (probable), Lewy body disease (cortical) | AD, LBD, Lewy Body disease (probable), hypertension, osteoarthritis |
| 4365 | M | 71 | 20.3 | Disease | LBD | LBD, depression, hypertension, diabetes type II, sleep disorder, alcohol abuse |
| 4150 | F | 82 | 12.3 | Disease | AD (probable), atherosclerosis (moderate) | AD, organic brain syndrome, dementia, depression, Lewy body disease, ataxia, transient ischemic attack, renal failure (acute), congestive heart failure, cancer, lung |
| 4155 | F | 79 | 17.7 | Disease | AD (definite), LBD | AD, cognitive impairment, depression, dementia, chronic obstructive pulmonary disease |
| 4186 | F | 75 | 15.2 | Disease | AD (probable), LBD | LBD, PD, vascular dementia (possible), AD, hypothyroidism, chronic urinary tract infection, depression, psychosis, obsessive compulsive disorder |

Abbreviations: PD = Parkinson's disease, AD = Alzheimer's disease, LBD = Lewy Body Dementia

**A**

| ANOVA table | SS | DF | MS | F (DFn, DFd) | P value |
|---|---|---|---|---|---|
| Time x Group | 0.008247 | 1 | 0.008247 | F (1, 48) = 0.5910 | P=0.4458 |
| Time | 0.003300 | 1 | 0.003300 | F (1, 48) = 0.2365 | P=0.6289 |
| Group | 0.001153 | 1 | 0.001153 | F (1, 48) = 0.07238 | P=0.7890 |
| Subject | 0.7648 | 48 | 0.01593 | F (48, 48) = 1.142 | P=0.3238 |
| Residual | 0.6698 | 48 | 0.01395 | | |

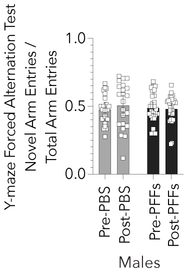


| ANOVA table | SS | DF | MS | F (DFn, DFd) | P value |
|---|---|---|---|---|---|
| Time x Group | 0.01449 | 1 | 0.01449 | F (1, 45) = 2.024 | P=0.1617 |
| Time | 0.08831 | 1 | 0.08831 | F (1, 45) = 12.34 | P=0.0010 |
| Group | 0.002653 | 1 | 0.002653 | F (1, 45) = 0.2116 | P=0.6477 |
| Subject | 0.5643 | 45 | 0.01254 | F (45, 45) = 1.752 | P=0.0315 |
| Residual | 0.3221 | 45 | 0.007157 | | |

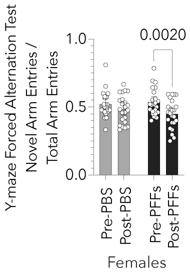


**B**

| ANOVA table | SS | DF | MS | F (DFn, DFd) | P value |
|---|---|---|---|---|---|
| Time x Group | 874.9 | 1 | 874.9 | F (1, 48) = 2.338 | P=0.1328 |
| Time | 895.0 | 1 | 895.0 | F (1, 48) = 2.392 | P=0.1286 |
| Group | 824.4 | 1 | 824.4 | F (1, 48) = 1.004 | P=0.3214 |
| Subject | 39422 | 48 | 821.3 | F (48, 48) = 2.195 | P=0.0037 |
| Residual | 17963 | 48 | 374.2 | | |

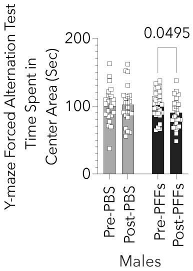


| ANOVA table | SS | DF | MS | F (DFn, DFd) | P value |
|---|---|---|---|---|---|
| Time x Group | 98.40 | 1 | 98.40 | F (1, 45) = 0.2463 | P=0.6221 |
| Time | 2395 | 1 | 2395 | F (1, 45) = 5.995 | P=0.0183 |
| Group | 1436 | 1 | 1436 | F (1, 45) = 1.533 | P=0.2220 |
| Subject | 42149 | 45 | 936.6 | F (45, 45) = 2.345 | P=0.0025 |
| Residual | 17976 | 45 | 399.5 | | |

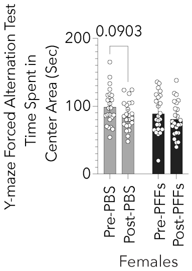


**C**

| ANOVA table | SS | DF | MS | F (DFn, DFd) | P value |
|---|---|---|---|---|---|
| Time x Group | 21.32 | 1 | 21.32 | F (1, 48) = 1.184 | P=0.2821 |
| Time | 1.560 | 1 | 1.560 | F (1, 48) = 0.08660 | P=0.7698 |
| Group | 2.782 | 1 | 2.782 | F (1, 48) = 0.09458 | P=0.7598 |
| Subject | 1412 | 48 | 29.42 | F (48, 48) = 1.633 | P=0.0463 |
| Residual | 864.7 | 48 | 18.01 | | |

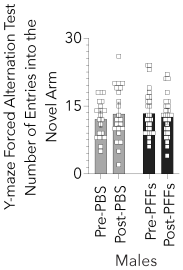


| ANOVA table | SS | DF | MS | F (DFn, DFd) | P value |
|---|---|---|---|---|---|
| Time x Group | 13.73 | 1 | 13.73 | F (1, 45) = 1.544 | P=0.2205 |
| Time | 26.83 | 1 | 26.83 | F (1, 45) = 3.018 | P=0.0892 |
| Group | 1.511 | 1 | 1.511 | F (1, 45) = 0.1033 | P=0.7494 |
| Subject | 658.3 | 45 | 14.63 | F (45, 45) = 1.645 | P=0.0492 |
| Residual | 400.1 | 45 | 8.891 | | |

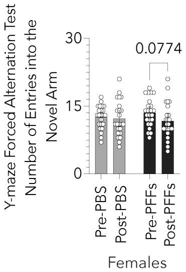


**D**

| ANOVA table | SS | DF | MS | F (DFn, DFd) | P value |
|---|---|---|---|---|---|
| Time x Group | 7.766 | 1 | 7.766 | F (1, 49) = 0.002426 | P=0.9609 |
| Time | 3602 | 1 | 3602 | F (1, 49) = 1.125 | P=0.2940 |
| Group | 4857 | 1 | 4857 | F (1, 49) = 1.732 | P=0.1942 |
| Subject | 137396 | 49 | 2804 | F (49, 49) = 0.8759 | P=0.6776 |
| Residual | 156855 | 49 | 3201 | | |

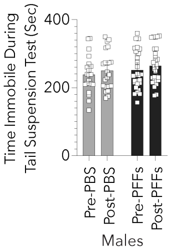


| ANOVA table | SS | DF | MS | F (DFn, DFd) | P value |
|---|---|---|---|---|---|
| Time x Group | 2098 | 1 | 2098 | F (1, 43) = 0.8059 | P=0.3743 |
| Time | 12802 | 1 | 12802 | F (1, 43) = 4.918 | P=0.0319 |
| Group | 30.50 | 1 | 30.50 | F (1, 43) = 0.01097 | P=0.9171 |
| Subject | 119545 | 43 | 2780 | F (43, 43) = 1.068 | P=0.4152 |
| Residual | 111938 | 43 | 2603 | | |

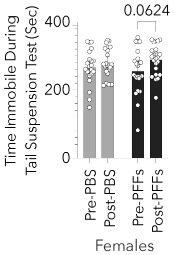


**E**

| ANOVA table | SS | DF | MS | F (DFn, DFd) | P value |
|---|---|---|---|---|---|
| Time x Group | 7.993 | 1 | 7.993 | F (1, 49) = 0.002496 | P=0.9604 |
| Time | 3609 | 1 | 3609 | F (1, 49) = 1.127 | P=0.2936 |
| Group | 4854 | 1 | 4854 | F (1, 49) = 1.732 | P=0.1942 |
| Subject | 137302 | 49 | 2802 | F (49, 49) = 0.8752 | P=0.6787 |
| Residual | 156877 | 49 | 3202 | | |

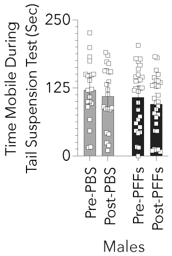


| ANOVA table | SS | DF | MS | F (DFn, DFd) | P value |
|---|---|---|---|---|---|
| Time x Group | 2370 | 1 | 2370 | F (1, 43) = 0.9287 | P=0.3406 |
| Time | 13461 | 1 | 13461 | F (1, 43) = 5.275 | P=0.0266 |
| Group | 7.546 | 1 | 7.546 | F (1, 43) = 0.002656 | P=0.9591 |
| Subject | 122146 | 43 | 2841 | F (43, 43) = 1.113 | P=0.3634 |
| Residual | 109729 | 43 | 2552 | | |

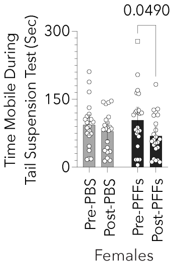


**F**

| ANOVA table | SS | DF | MS | F (DFn, DFd) | P value |
|---|---|---|---|---|---|
| Time x Group | 810.7 | 1 | 810.7 | F (1, 49) = 0.7294 | P=0.3972 |
| Time | 40088 | 1 | 40088 | F (1, 49) = 36.07 | P<0.0001 |
| Group | 13836 | 1 | 13836 | F (1, 49) = 5.066 | P=0.0289 |
| Subject | 133824 | 49 | 2731 | F (49, 49) = 2.457 | P=0.0010 |
| Residual | 54461 | 49 | 1111 | | |

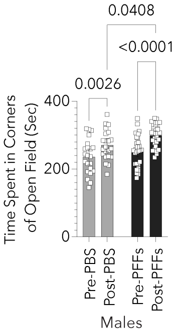


| ANOVA table | SS | DF | MS | F (DFn, DFd) | P value |
|---|---|---|---|---|---|
| Time x Group | 11371 | 1 | 11371 | F (1, 42) = 5.381 | P=0.0253 |
| Time | 12887 | 1 | 12887 | F (1, 42) = 6.098 | P=0.0177 |
| Group | 1165 | 1 | 1165 | F (1, 42) = 0.4045 | P=0.5282 |
| Subject | 120926 | 42 | 2879 | F (42, 42) = 1.362 | P=0.1600 |
| Residual | 88757 | 42 | 2113 | | |

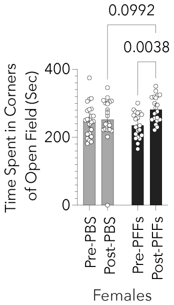


**G**

| ANOVA table | SS | DF | MS | F (DFn, DFd) | P value |
|---|---|---|---|---|---|
| Time x Group | 78.35 | 1 | 78.35 | F (1, 49) = 0.7489 | P=0.3911 |
| Time | 806.8 | 1 | 806.8 | F (1, 49) = 7.712 | P=0.0078 |
| Group | 696.8 | 1 | 696.8 | F (1, 49) = 2.379 | P=0.1294 |
| Subject | 14352 | 49 | 292.9 | F (49, 49) = 2.800 | P=0.0002 |
| Residual | 5126 | 49 | 104.6 | | |

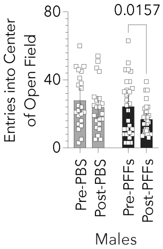


| ANOVA table | SS | DF | MS | F (DFn, DFd) | P value |
|---|---|---|---|---|---|
| Time x Group | 188.7 | 1 | 188.7 | F (1, 42) = 1.516 | P=0.2251 |
| Time | 1234 | 1 | 1234 | F (1, 42) = 9.914 | P=0.0030 |
| Group | 260.3 | 1 | 260.3 | F (1, 42) = 1.035 | P=0.3147 |
| Subject | 10557 | 42 | 251.4 | F (42, 42) = 2.020 | P=0.0125 |
| Residual | 5227 | 42 | 124.5 | | |

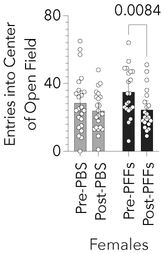


**H**

| ANOVA table | SS | DF | MS | F (DFn, DFd) | P value |
|---|---|---|---|---|---|
| Time x Disease | 24.32 | 1 | 24.32 | F (1, 48) = 0.6866 | P=0.4114 |
| Time | 1.201 | 1 | 1.201 | F (1, 48) = 0.03391 | P=0.8547 |
| Disease | 11.24 | 1 | 11.24 | F (1, 48) = 0.1320 | P=0.7180 |
| Subject | 4087 | 48 | 85.14 | F (48, 48) = 2.404 | P=0.0015 |
| Residual | 1700 | 48 | 35.42 | | |

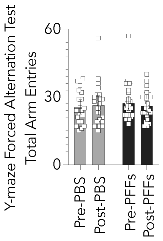


| ANOVA table | SS | DF | MS | F (DFn, DFd) | P value |
|---|---|---|---|---|---|
| Time x Disease | 3.351 | 1 | 3.351 | F (1, 45) = 0.1609 | P=0.6902 |
| Time | 13.31 | 1 | 13.31 | F (1, 45) = 0.6391 | P=0.4282 |
| Disease | 22.86 | 1 | 22.86 | F (1, 45) = 0.5790 | P=0.4507 |
| Subject | 1776 | 45 | 39.48 | F (45, 45) = 1.896 | P=0.0172 |
| Residual | 937.1 | 45 | 20.82 | | |

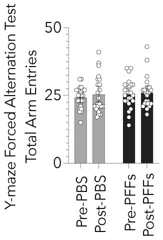


**Figure S1**: **Behavior Tests and ANOVA Tables for Main Figure 1**. CD1 mouse behavior testing at baseline (6-7 months of age) and 4-5 months following infusions of 1 μL PBS or 5 μg PFFs in 1 μL PBS in the OB/AON at eight months of age (PBS males = 20-22, PFF males = 25-29; PBS females = 21-23, PFF females = 21-24; males are squares and females are circles). See Methods for exclusion criteria. (**A**) Number of entries into the novel arm, as a function of total arm entries in the Y maze. (**B**) Time spent in the central area of Y maze. (**C**) Number of entries into the novel arm of Y maze. (**D-E**) Time spent immobile or mobile during the tail suspension test. (**F-G**) Time spent in the corners of an open field and the number of entries into the center. (**H**) Total number of entries into all arms in the Y maze, as a control for locomotor activity differences. Data were analyzed by repeated-measures, two-way ANOVA/Bonferroni and graphed as scatterplot bar graphs with means $\pm$ 95% confidence intervals. $p$ values $\leq 0.1000$ are shown, and the alpha threshold for statistical significance equaled 0.0500.

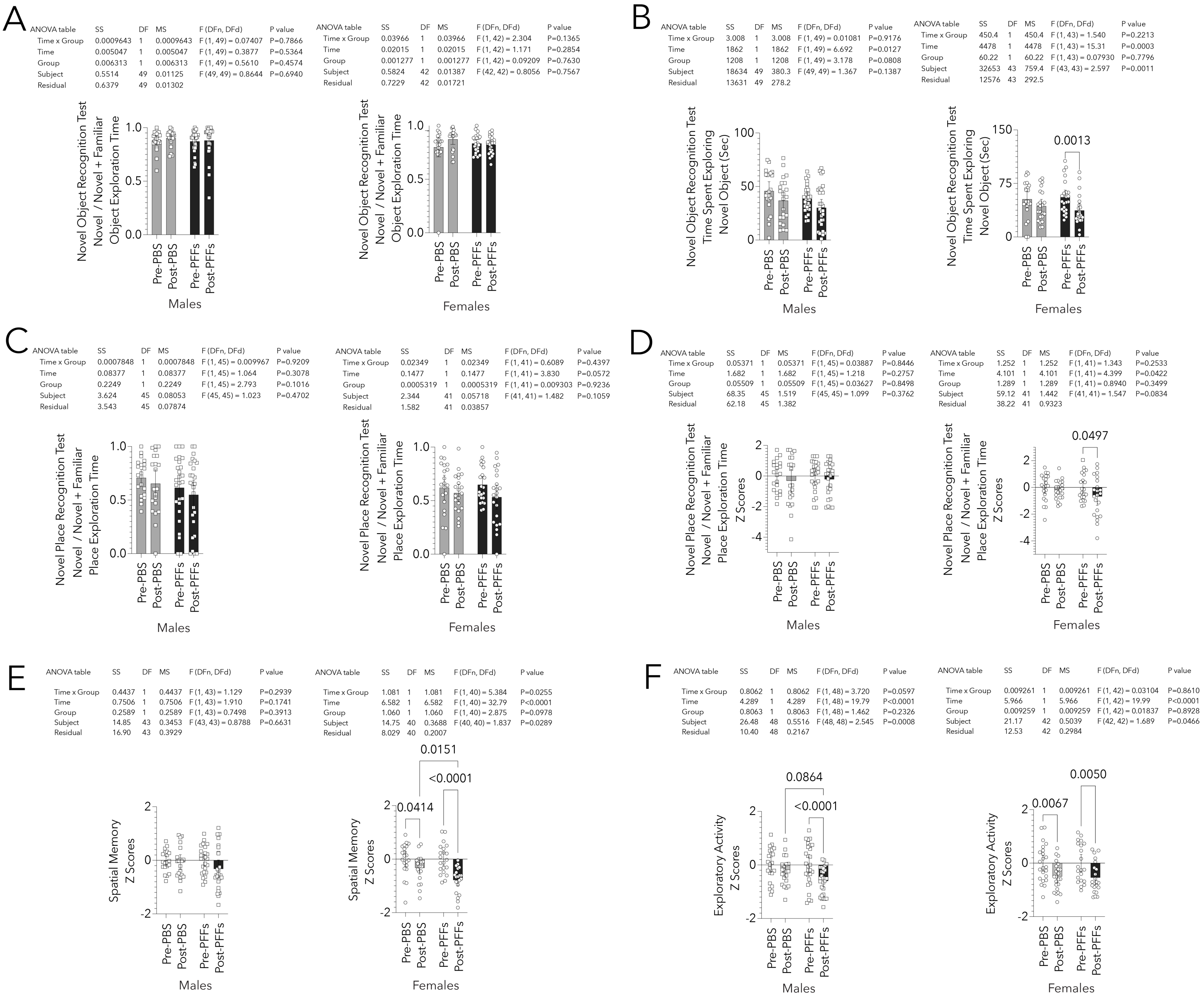

**A**

| ANOVA table | SS | DF | MS | F (DFn, DFd) | P value |
| --- | --- | --- | --- | --- | --- |
| Time x Group | 0.0009643 | 1 | 0.0009643 | F (1, 49) = 0.07407 | P=0.7866 |
| Time | 0.005047 | 1 | 0.005047 | F (1, 49) = 0.3877 | P=0.5364 |
| Group | 0.006313 | 1 | 0.006313 | F (1, 49) = 0.5610 | P=0.4574 |
| Subject | 0.5514 | 49 | 0.01125 | F (49, 49) = 0.8644 | P=0.6940 |
| Residual | 0.6379 | 49 | 0.01302 | | |



| ANOVA table | SS | DF | MS | F (DFn, DFd) | P value |
| --- | --- | --- | --- | --- | --- |
| Time x Group | 0.03966 | 1 | 0.03966 | F (1, 42) = 2.304 | P=0.1365 |
| Time | 0.02015 | 1 | 0.02015 | F (1, 42) = 1.171 | P=0.2854 |
| Group | 0.001277 | 1 | 0.001277 | F (1, 42) = 0.09209 | P=0.7630 |
| Subject | 0.5824 | 42 | 0.01387 | F (42, 42) = 0.8056 | P=0.7567 |
| Residual | 0.7229 | 42 | 0.01721 | | |



**B**

| ANOVA table | SS | DF | MS | F (DFn, DFd) | P value |
| --- | --- | --- | --- | --- | --- |
| Time x Group | 3.008 | 1 | 3.008 | F (1, 49) = 0.01081 | P=0.9176 |
| Time | 1862 | 1 | 1862 | F (1, 49) = 6.692 | P=0.0127 |
| Group | 1208 | 1 | 1208 | F (1, 49) = 3.178 | P=0.0808 |
| Subject | 18634 | 49 | 380.3 | F (49, 49) = 1.367 | P=0.1387 |
| Residual | 13631 | 49 | 278.2 | | |



| ANOVA table | SS | DF | MS | F (DFn, DFd) | P value |
| --- | --- | --- | --- | --- | --- |
| Time x Group | 450.4 | 1 | 450.4 | F (1, 43) = 1.540 | P=0.2213 |
| Time | 4478 | 1 | 4478 | F (1, 43) = 15.31 | P=0.0003 |
| Group | 60.22 | 1 | 60.22 | F (1, 43) = 0.07930 | P=0.7796 |
| Subject | 32653 | 43 | 759.4 | F (43, 43) = 2.597 | P=0.0011 |
| Residual | 12576 | 43 | 292.5 | | |



**C**

| ANOVA table | SS | DF | MS | F (DFn, DFd) | P value |
| --- | --- | --- | --- | --- | --- |
| Time x Group | 0.0007848 | 1 | 0.0007848 | F (1, 45) = 0.009967 | P=0.9209 |
| Time | 0.08377 | 1 | 0.08377 | F (1, 45) = 1.064 | P=0.3078 |
| Group | 0.2249 | 1 | 0.2249 | F (1, 45) = 2.793 | P=0.1016 |
| Subject | 3.624 | 45 | 0.08053 | F (45, 45) = 1.023 | P=0.4702 |
| Residual | 3.543 | 45 | 0.07874 | | |



| ANOVA table | SS | DF | MS | F (DFn, DFd) | P value |
| --- | --- | --- | --- | --- | --- |
| Time x Group | 0.02349 | 1 | 0.02349 | F (1, 41) = 0.6089 | P=0.4397 |
| Time | 0.1477 | 1 | 0.1477 | F (1, 41) = 3.830 | P=0.0572 |
| Group | 0.0005319 | 1 | 0.0005319 | F (1, 41) = 0.009303 | P=0.9236 |
| Subject | 2.344 | 41 | 0.05718 | F (41, 41) = 1.482 | P=0.1059 |
| Residual | 1.582 | 41 | 0.03857 | | |



**D**

| ANOVA table | SS | DF | MS | F (DFn, DFd) | P value |
| --- | --- | --- | --- | --- | --- |
| Time x Group | 0.05371 | 1 | 0.05371 | F (1, 45) = 0.03887 | P=0.8446 |
| Time | 1.682 | 1 | 1.682 | F (1, 45) = 1.218 | P=0.2757 |
| Group | 0.05509 | 1 | 0.05509 | F (1, 45) = 0.03627 | P=0.8498 |
| Subject | 68.35 | 45 | 1.519 | F (45, 45) = 1.099 | P=0.3762 |
| Residual | 62.18 | 45 | 1.382 | | |



| ANOVA table | SS | DF | MS | F (DFn, DFd) | P value |
| --- | --- | --- | --- | --- | --- |
| Time x Group | 1.252 | 1 | 1.252 | F (1, 41) = 1.343 | P=0.2533 |
| Time | 4.101 | 1 | 4.101 | F (1, 41) = 4.399 | P=0.0422 |
| Group | 1.289 | 1 | 1.289 | F (1, 41) = 0.8940 | P=0.3499 |
| Subject | 59.12 | 41 | 1.442 | F (41, 41) = 1.547 | P=0.0834 |
| Residual | 38.22 | 41 | 0.9323 | | |



**E**

| ANOVA table | SS | DF | MS | F (DFn, DFd) | P value |
| --- | --- | --- | --- | --- | --- |
| Time x Group | 0.4437 | 1 | 0.4437 | F (1, 43) = 1.129 | P=0.2939 |
| Time | 0.7506 | 1 | 0.7506 | F (1, 43) = 1.910 | P=0.1741 |
| Group | 0.2589 | 1 | 0.2589 | F (1, 43) = 0.7498 | P=0.3913 |
| Subject | 14.85 | 43 | 0.3453 | F (43, 43) = 0.8788 | P=0.6631 |
| Residual | 16.90 | 43 | 0.3929 | | |



| ANOVA table | SS | DF | MS | F (DFn, DFd) | P value |
| --- | --- | --- | --- | --- | --- |
| Time x Group | 1.081 | 1 | 1.081 | F (1, 40) = 5.384 | P=0.0255 |
| Time | 6.582 | 1 | 6.582 | F (1, 40) = 32.79 | P<0.0001 |
| Group | 1.060 | 1 | 1.060 | F (1, 40) = 2.875 | P=0.0978 |
| Subject | 14.75 | 40 | 0.3688 | F (40, 40) = 1.837 | P=0.0289 |
| Residual | 8.029 | 40 | 0.2007 | | |



**F**

| ANOVA table | SS | DF | MS | F (DFn, DFd) | P value |
| --- | --- | --- | --- | --- | --- |
| Time x Group | 0.8062 | 1 | 0.8062 | F (1, 48) = 3.720 | P=0.0597 |
| Time | 4.289 | 1 | 4.289 | F (1, 48) = 19.79 | P<0.0001 |
| Group | 0.8063 | 1 | 0.8063 | F (1, 48) = 1.462 | P=0.2326 |
| Subject | 26.48 | 48 | 0.5516 | F (48, 48) = 2.545 | P=0.0008 |
| Residual | 10.40 | 48 | 0.2167 | | |



| ANOVA table | SS | DF | MS | F (DFn, DFd) | P value |
| --- | --- | --- | --- | --- | --- |
| Time x Group | 0.009261 | 1 | 0.009261 | F (1, 42) = 0.03104 | P=0.8610 |
| Time | 5.966 | 1 | 5.966 | F (1, 42) = 19.99 | P<0.0001 |
| Group | 0.009259 | 1 | 0.009259 | F (1, 42) = 0.01837 | P=0.8928 |
| Subject | 21.17 | 42 | 0.5039 | F (42, 42) = 1.689 | P=0.0466 |
| Residual | 12.53 | 42 | 0.2984 | | |



**Figure S2**: **Behavior Tests with Z Scores and ANOVA Tables for Main Figure 1**. CD1 mouse behavior testing at baseline (6-7 months of age) and 4-5 months following infusions of 1 µL PBS or 5 µg PFFs in 1 µL PBS in the OB/AON at eight months of age (PBS males = 20-22, PFF males = 25-29; PBS females = 21-23, PFF females = 21-24; males are squares and females are circles). See Methods for exclusion criteria. (**A**) Novel object recognition ratios. (**B**) Time spent exploring novel object. (**C**) Novel place recognition ratios. (**D**) Z scores of novel place recognition ratios, calculated from raw data in **C** (formula in Methods). (**E**) Integrative $z$ scores for spatial reference memory, calculated from novel place exploration ratios, time spent exploring the novel object, and the number of entries into the novel arm as a fraction of total arm entries in the Y maze. (**F**) Integrative $z$ scores for exploratory activity, calculated from the number of open field central area entries, time spent in central area of open field, and time spent in central area of Y maze (where the mouse is not surrounded by walls). Data were analyzed by repeated measures, two-way ANOVA/Bonferroni and graphed as scatterplot bar graphs with means ± 95% confidence intervals. $p$ values ≤ 0.1000 are shown, and the alpha threshold for statistical significance equaled 0.0500.

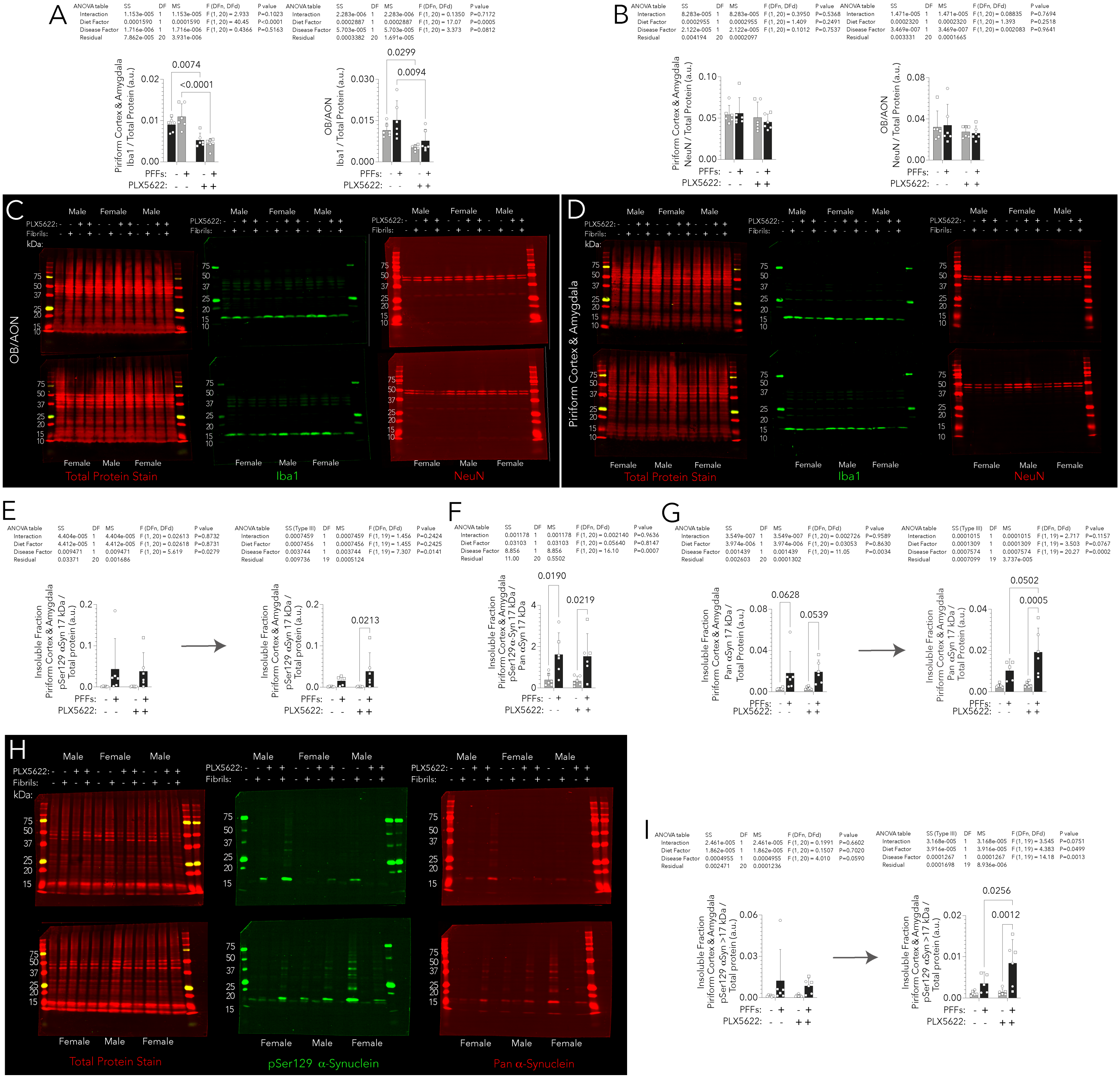



**A**

| ANOVA table | SS | DF | MS | F (DFn, DFd) | P value |
|---|---|---|---|---|---|
| Interaction | 1.153e-005 | 1 | 1.153e-005 | F (1, 20) = 2.933 | P=0.1023 |
| Diet Factor | 0.0001590 | 1 | 0.0001590 | F (1, 20) = 40.45 | P<0.0001 |
| Disease Factor | 1.716e-006 | 1 | 1.716e-006 | F (1, 20) = 0.4366 | P=0.5163 |
| Residual | 7.862e-005 | 20 | 3.931e-006 | | |

| ANOVA table | SS | DF | MS | F (DFn, DFd) | P value |
|---|---|---|---|---|---|
| Interaction | 2.283e-006 | 1 | 2.283e-006 | F (1, 20) = 0.1350 | P=0.7172 |
| Diet Factor | 0.0002887 | 1 | 0.0002887 | F (1, 20) = 17.07 | P=0.0005 |
| Disease Factor | 5.703e-005 | 1 | 5.703e-005 | F (1, 20) = 3.373 | P=0.0812 |
| Residual | 0.0003382 | 20 | 1.691e-005 | | |

**B**

| ANOVA table | SS | DF | MS | F (DFn, DFd) | P value |
|---|---|---|---|---|---|
| Interaction | 8.283e-005 | 1 | 8.283e-005 | F (1, 20) = 0.3950 | P=0.5368 |
| Diet Factor | 0.0002955 | 1 | 0.0002955 | F (1, 20) = 1.409 | P=0.2491 |
| Disease Factor | 2.122e-005 | 1 | 2.122e-005 | F (1, 20) = 0.1012 | P=0.7537 |
| Residual | 0.004194 | 20 | 0.0002097 | | |

| ANOVA table | SS | DF | MS | F (DFn, DFd) | P value |
|---|---|---|---|---|---|
| Interaction | 1.471e-005 | 1 | 1.471e-005 | F (1, 20) = 0.08835 | P=0.7694 |
| Diet Factor | 0.0002320 | 1 | 0.0002320 | F (1, 20) = 1.393 | P=0.2518 |
| Disease Factor | 3.469e-007 | 1 | 3.469e-007 | F (1, 20) = 0.002083 | P=0.9641 |
| Residual | 0.003331 | 20 | 0.0001665 | | |

**E**

| ANOVA table | SS | DF | MS | F (DFn, DFd) | P value |
|---|---|---|---|---|---|
| Interaction | 4.404e-005 | 1 | 4.404e-005 | F (1, 20) = 0.02613 | P=0.8732 |
| Diet Factor | 4.412e-005 | 1 | 4.412e-005 | F (1, 20) = 0.02618 | P=0.8731 |
| Disease Factor | 0.009471 | 1 | 0.009471 | F (1, 20) = 5.619 | P=0.0279 |
| Residual | 0.03371 | 20 | 0.001686 | | |

| ANOVA table | SS (Type III) | DF | MS | F (DFn, DFd) | P value |
|---|---|---|---|---|---|
| Interaction | 0.0007459 | 1 | 0.0007459 | F (1, 19) = 1.456 | P=0.2424 |
| Diet Factor | 0.0007456 | 1 | 0.0007456 | F (1, 19) = 1.455 | P=0.2425 |
| Disease Factor | 0.003744 | 1 | 0.003744 | F (1, 19) = 7.307 | P=0.0141 |
| Residual | 0.009736 | 19 | 0.0005124 | | |

**F**

| ANOVA table | SS | DF | MS | F (DFn, DFd) | P value |
|---|---|---|---|---|---|
| Interaction | 0.001178 | 1 | 0.001178 | F (1, 20) = 0.002140 | P=0.9636 |
| Diet Factor | 0.03103 | 1 | 0.03103 | F (1, 20) = 0.05640 | P=0.8147 |
| Disease Factor | 8.856 | 1 | 8.856 | F (1, 20) = 16.10 | P=0.0007 |
| Residual | 11.00 | 20 | 0.5502 | | |

**G**

| ANOVA table | SS | DF | MS | F (DFn, DFd) | P value |
|---|---|---|---|---|---|
| Interaction | 3.549e-007 | 1 | 3.549e-007 | F (1, 20) = 0.002726 | P=0.9589 |
| Diet Factor | 3.974e-006 | 1 | 3.974e-006 | F (1, 20) = 0.03053 | P=0.8630 |
| Disease Factor | 0.001439 | 1 | 0.001439 | F (1, 20) = 11.05 | P=0.0034 |
| Residual | 0.002603 | 20 | 0.0001302 | | |

| ANOVA table | SS (Type III) | DF | MS | F (DFn, DFd) | P value |
|---|---|---|---|---|---|
| Interaction | 0.0001015 | 1 | 0.0001015 | F (1, 19) = 2.717 | P=0.1157 |
| Diet Factor | 0.0001309 | 1 | 0.0001309 | F (1, 19) = 3.503 | P=0.0767 |
| Disease Factor | 0.0007574 | 1 | 0.0007574 | F (1, 19) = 20.27 | P=0.0002 |
| Residual | 0.0007099 | 19 | 3.737e-005 | | |

**I**

| ANOVA table | SS | DF | MS | F (DFn, DFd) | P value |
|---|---|---|---|---|---|
| Interaction | 2.461e-005 | 1 | 2.461e-005 | F (1, 20) = 0.1991 | P=0.6602 |
| Diet Factor | 1.862e-005 | 1 | 1.862e-005 | F (1, 20) = 0.1507 | P=0.7020 |
| Disease Factor | 0.0004955 | 1 | 0.0004955 | F (1, 20) = 4.010 | P=0.0590 |
| Residual | 0.002471 | 20 | 0.0001236 | | |

| ANOVA table | SS (Type III) | DF | MS | F (DFn, DFd) | P value |
|---|---|---|---|---|---|
| Interaction | 3.168e-005 | 1 | 3.168e-005 | F (1, 19) = 3.545 | P=0.0751 |
| Diet Factor | 3.916e-005 | 1 | 3.916e-005 | F (1, 19) = 4.383 | P=0.0499 |
| Disease Factor | 0.0001267 | 1 | 0.0001267 | F (1, 19) = 14.18 | P=0.0013 |
| Residual | 0.0001698 | 19 | 8.936e-006 | | |

**Figure S3**: **Complete Sets of Immunoblots and ANOVA Tables for Main Figure 2 (Depletion Stage)**. Eight-month-old CD1 mice were bilaterally infused in the OB/AON with 5 μg PFFs in 1 μL PBS or 1 μL PBS. Five months later, mice were fed control or PLX5622 (1200 ppm) chow for 12 days and euthanized immediately thereafter ($n = 6$ per group out of 24 total sex-balanced mice; males are squares and females are circles). See Methods for exclusion criteria. (**A-D**) Representative blots and quantification of Iba1 and NeuN levels as a fraction of the REVERT Total Protein stain. (**E-I**) Ultracentrifugation and sequential extraction of insoluble αSyn in the piriform cortex and cortical amygdala followed by SDS-PAGE and immunoblotting with pSer129 (mAb EPY1536Y) and pan αSyn antibodies (Clone Syn1). The signal of the ~17 kDa band[2] and bands of higher molecular mass were measured separately, as a fraction of the loading control (REVERT Total Protein). Data were analyzed by two-way ANOVA/Bonferroni and graphed as scatterplot bar graphs with means ± 95% confidence intervals. *p* values ≤ 0.1000 are shown, and the alpha threshold for statistical significance equaled 0.0500. Arrows are placed between graphs that show datapoints before (left) and after (right) the Rout outlier test was applied at Q = 1%.

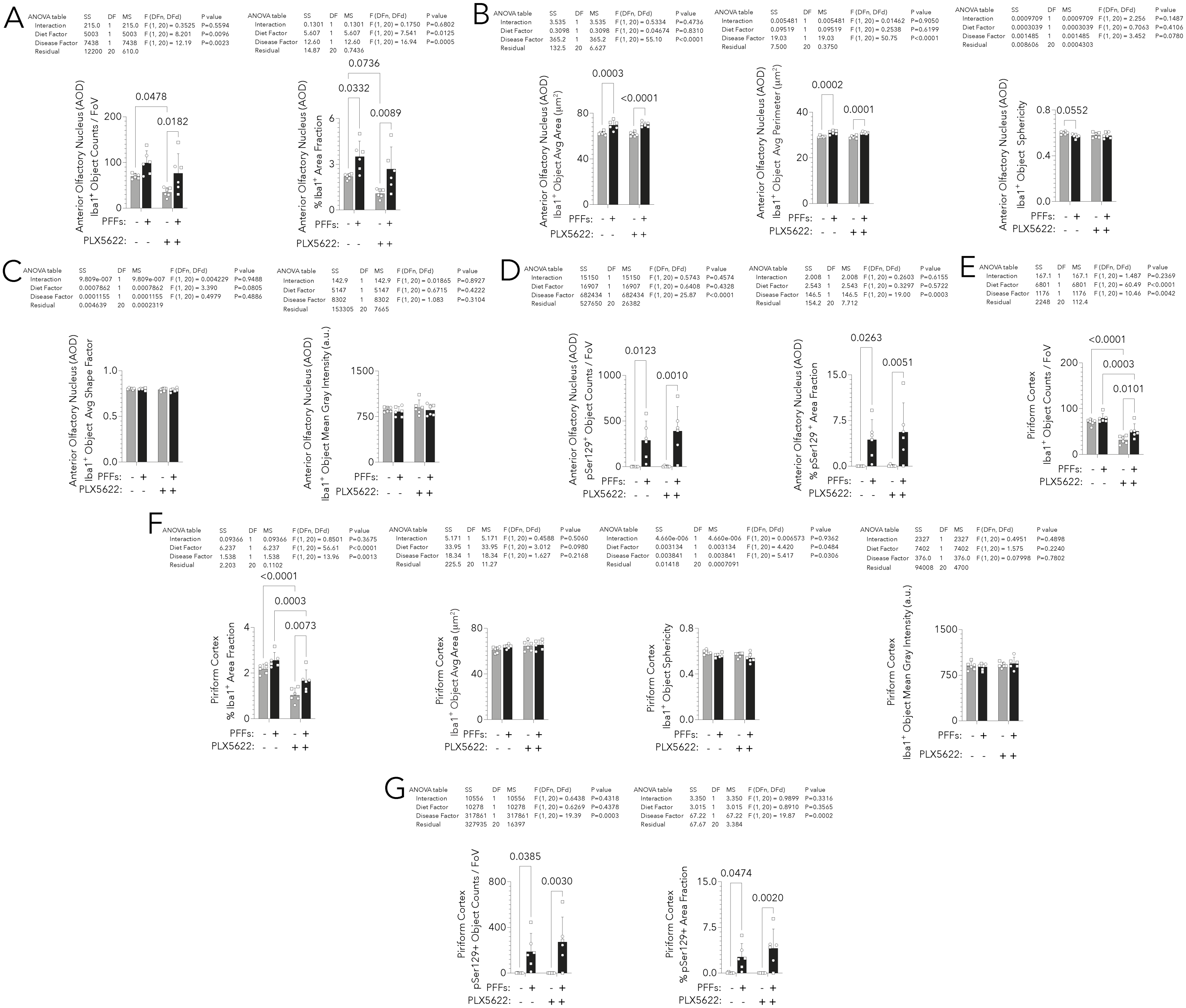



**A**

| ANOVA table | SS | DF | MS | F (DFn, DFd) | P value |
| --- | --- | --- | --- | --- | --- |
| Interaction | 215.0 | 1 | 215.0 | F (1, 20) = 0.3525 | P=0.5594 |
| Diet Factor | 5003 | 1 | 5003 | F (1, 20) = 8.201 | P=0.0096 |
| Disease Factor | 7438 | 1 | 7438 | F (1, 20) = 12.19 | P=0.0023 |
| Residual | 12200 | 20 | 610.0 | | |

| ANOVA table | SS | DF | MS | F (DFn, DFd) | P value |
| --- | --- | --- | --- | --- | --- |
| Interaction | 0.1301 | 1 | 0.1301 | F (1, 20) = 0.1750 | P=0.6802 |
| Diet Factor | 5.607 | 1 | 5.607 | F (1, 20) = 7.541 | P=0.0125 |
| Disease Factor | 12.60 | 1 | 12.60 | F (1, 20) = 16.94 | P=0.0005 |
| Residual | 14.87 | 20 | 0.7436 | | |

**B**

| ANOVA table | SS | DF | MS | F (DFn, DFd) | P value |
| --- | --- | --- | --- | --- | --- |
| Interaction | 3.535 | 1 | 3.535 | F (1, 20) = 0.5334 | P=0.4736 |
| Diet Factor | 0.3098 | 1 | 0.3098 | F (1, 20) = 0.04674 | P=0.8310 |
| Disease Factor | 365.2 | 1 | 365.2 | F (1, 20) = 55.10 | P<0.0001 |
| Residual | 132.5 | 20 | 6.627 | | |

| ANOVA table | SS | DF | MS | F (DFn, DFd) | P value |
| --- | --- | --- | --- | --- | --- |
| Interaction | 0.005481 | 1 | 0.005481 | F (1, 20) = 0.01462 | P=0.9050 |
| Diet Factor | 0.09519 | 1 | 0.09519 | F (1, 20) = 0.2538 | P=0.6199 |
| Disease Factor | 19.03 | 1 | 19.03 | F (1, 20) = 50.75 | P<0.0001 |
| Residual | 7.500 | 20 | 0.3750 | | |

| ANOVA table | SS | DF | MS | F (DFn, DFd) | P value |
| --- | --- | --- | --- | --- | --- |
| Interaction | 0.0009709 | 1 | 0.0009709 | F (1, 20) = 2.256 | P=0.1487 |
| Diet Factor | 0.0003039 | 1 | 0.0003039 | F (1, 20) = 0.7063 | P=0.4106 |
| Disease Factor | 0.001485 | 1 | 0.001485 | F (1, 20) = 3.452 | P=0.0780 |
| Residual | 0.008606 | 20 | 0.0004303 | | |

**C**

| ANOVA table | SS | DF | MS | F (DFn, DFd) | P value |
| --- | --- | --- | --- | --- | --- |
| Interaction | 9.809e-007 | 1 | 9.809e-007 | F (1, 20) = 0.004229 | P=0.9488 |
| Diet Factor | 0.0007862 | 1 | 0.0007862 | F (1, 20) = 3.390 | P=0.0805 |
| Disease Factor | 0.0001155 | 1 | 0.0001155 | F (1, 20) = 0.4979 | P=0.4886 |
| Residual | 0.004639 | 20 | 0.0002319 | | |

| ANOVA table | SS | DF | MS | F (DFn, DFd) | P value |
| --- | --- | --- | --- | --- | --- |
| Interaction | 142.9 | 1 | 142.9 | F (1, 20) = 0.01865 | P=0.8927 |
| Diet Factor | 5147 | 1 | 5147 | F (1, 20) = 0.6715 | P=0.4222 |
| Disease Factor | 8302 | 1 | 8302 | F (1, 20) = 1.083 | P=0.3104 |
| Residual | 153305 | 20 | 7665 | | |

**D**

| ANOVA table | SS | DF | MS | F (DFn, DFd) | P value |
| --- | --- | --- | --- | --- | --- |
| Interaction | 15150 | 1 | 15150 | F (1, 20) = 0.5743 | P=0.4574 |
| Diet Factor | 16907 | 1 | 16907 | F (1, 20) = 0.6408 | P=0.4328 |
| Disease Factor | 682434 | 1 | 682434 | F (1, 20) = 25.87 | P<0.0001 |
| Residual | 527650 | 20 | 26382 | | |

| ANOVA table | SS | DF | MS | F (DFn, DFd) | P value |
| --- | --- | --- | --- | --- | --- |
| Interaction | 2.008 | 1 | 2.008 | F (1, 20) = 0.2603 | P=0.6155 |
| Diet Factor | 2.543 | 1 | 2.543 | F (1, 20) = 0.3297 | P=0.5722 |
| Disease Factor | 146.5 | 1 | 146.5 | F (1, 20) = 19.00 | P=0.0003 |
| Residual | 154.2 | 20 | 7.712 | | |

**E**

| ANOVA table | SS | DF | MS | F (DFn, DFd) | P value |
| --- | --- | --- | --- | --- | --- |
| Interaction | 167.1 | 1 | 167.1 | F (1, 20) = 1.487 | P=0.2369 |
| Diet Factor | 6801 | 1 | 6801 | F (1, 20) = 60.49 | P<0.0001 |
| Disease Factor | 1176 | 1 | 1176 | F (1, 20) = 10.46 | P=0.0042 |
| Residual | 2248 | 20 | 112.4 | | |

**F**

| ANOVA table | SS | DF | MS | F (DFn, DFd) | P value |
| --- | --- | --- | --- | --- | --- |
| Interaction | 0.09366 | 1 | 0.09366 | F (1, 20) = 0.8501 | P=0.3675 |
| Diet Factor | 6.237 | 1 | 6.237 | F (1, 20) = 56.61 | P<0.0001 |
| Disease Factor | 1.538 | 1 | 1.538 | F (1, 20) = 13.96 | P=0.0013 |
| Residual | 2.203 | 20 | 0.1102 | | |

| ANOVA table | SS | DF | MS | F (DFn, DFd) | P value |
| --- | --- | --- | --- | --- | --- |
| Interaction | 5.171 | 1 | 5.171 | F (1, 20) = 0.4588 | P=0.5060 |
| Diet Factor | 33.95 | 1 | 33.95 | F (1, 20) = 3.012 | P=0.0980 |
| Disease Factor | 18.34 | 1 | 18.34 | F (1, 20) = 1.627 | P=0.2168 |
| Residual | 225.5 | 20 | 11.27 | | |

| ANOVA table | SS | DF | MS | F (DFn, DFd) | P value |
| --- | --- | --- | --- | --- | --- |
| Interaction | 4.660e-006 | 1 | 4.660e-006 | F (1, 20) = 0.006573 | P=0.9362 |
| Diet Factor | 0.003134 | 1 | 0.003134 | F (1, 20) = 4.420 | P=0.0484 |
| Disease Factor | 0.003841 | 1 | 0.003841 | F (1, 20) = 5.417 | P=0.0306 |
| Residual | 0.01418 | 20 | 0.0007091 | | |

| ANOVA table | SS | DF | MS | F (DFn, DFd) | P value |
| --- | --- | --- | --- | --- | --- |
| Interaction | 2327 | 1 | 2327 | F (1, 20) = 0.4951 | P=0.4898 |
| Diet Factor | 7402 | 1 | 7402 | F (1, 20) = 1.575 | P=0.2240 |
| Disease Factor | 376.0 | 1 | 376.0 | F (1, 20) = 0.07998 | P=0.7802 |
| Residual | 94008 | 20 | 4700 | | |

**G**

| ANOVA table | SS | DF | MS | F (DFn, DFd) | P value |
| --- | --- | --- | --- | --- | --- |
| Interaction | 10556 | 1 | 10556 | F (1, 20) = 0.6438 | P=0.4318 |
| Diet Factor | 10278 | 1 | 10278 | F (1, 20) = 0.6269 | P=0.4378 |
| Disease Factor | 317861 | 1 | 317861 | F (1, 20) = 19.39 | P=0.0003 |
| Residual | 327935 | 20 | 16397 | | |

| ANOVA table | SS | DF | MS | F (DFn, DFd) | P value |
| --- | --- | --- | --- | --- | --- |
| Interaction | 3.350 | 1 | 3.350 | F (1, 20) = 0.9899 | P=0.3316 |
| Diet Factor | 3.015 | 1 | 3.015 | F (1, 20) = 0.8910 | P=0.3565 |
| Disease Factor | 67.22 | 1 | 67.22 | F (1, 20) = 19.87 | P=0.0002 |
| Residual | 67.67 | 20 | 3.384 | | |

**Figure S4**: **Myeloid Cell and αSyn Histologic Measures in the Rostral Limbic Forebrain and ANOVA Tables for Main Figure 2 (Depletion Stage)**. Eight-month-old CD1 mice were bilaterally infused with 5 μg PFFs in 1 μL PBS or 1 μL PBS. Five months later, mice were fed control or PLX5622 (1200 ppm) chow for 12 days and euthanized immediately thereafter ($n$ = 6 per group out of 24 total sex-balanced mice; males are squares and females are circles). See Methods for exclusion criteria. Sagittal brain sections were stained for phosphorylated (pSer129; mAb EPY1536Y) αSyn, microglia (Iba1), and all nuclei (Hoechst). Images captured at the same camera and software settings on an Olympus IX73 microscope were subjected to Deep Learning (cellSens Dimension; Olympus/Evident) to measure counts and morphological parameters in the dorsal subdivisions of the anterior olfactory nucleus (AOD) and the piriform cortex. (**A**) Iba1+ object counts (cells) per field of view (FoV) and % area fraction in AOD. (**B**) Iba1+ cell average area, average perimeter, and sphericity in the AOD. (**C**) Iba1+ cell shape factor and mean gray intensity in the AOD. (**D**) pSer129+ object counts per field of view and % area fraction in the AOD. (**E**) Iba1+ cell counts per field of view in the piriform cortex. (**F**) Iba1+ cell % area fraction, average area, sphericity, and mean gray intensity in the piriform cortex. (**G**) pSer129+ object counts per field of view and % area fraction in the piriform cortex. Data were analyzed by two-way ANOVA/Bonferroni and graphed as scatterplot bar graphs with means ± 95% confidence intervals. $p$ values ≤ 0.1000 are shown, and the alpha threshold for statistical significance equaled 0.0500.

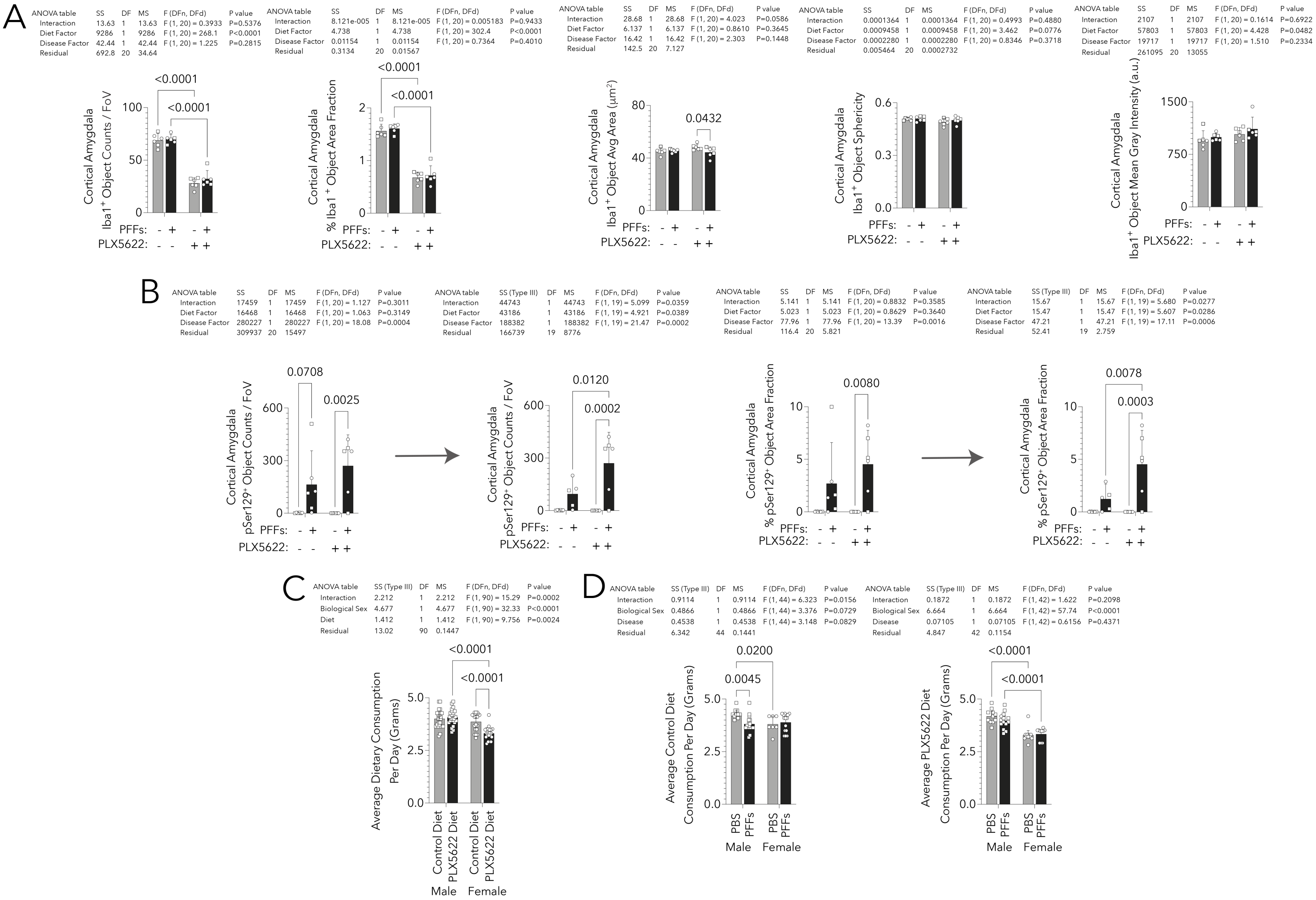



**A**

| ANOVA table | SS | DF | MS | F (DFn, DFd) | P value |
|---|---|---|---|---|---|
| Interaction | 13.63 | 1 | 13.63 | F (1, 20) = 0.3933 | P=0.5376 |
| Diet Factor | 9286 | 1 | 9286 | F (1, 20) = 268.1 | P<0.0001 |
| Disease Factor | 42.44 | 1 | 42.44 | F (1, 20) = 1.225 | P=0.2815 |
| Residual | 692.8 | 20 | 34.64 | | |

| ANOVA table | SS | DF | MS | F (DFn, DFd) | P value |
|---|---|---|---|---|---|
| Interaction | 8.121e-005 | 1 | 8.121e-005 | F (1, 20) = 0.005183 | P=0.9433 |
| Diet Factor | 4.738 | 1 | 4.738 | F (1, 20) = 302.4 | P<0.0001 |
| Disease Factor | 0.01154 | 1 | 0.01154 | F (1, 20) = 0.7364 | P=0.4010 |
| Residual | 0.3134 | 20 | 0.01567 | | |

| ANOVA table | SS | DF | MS | F (DFn, DFd) | P value |
|---|---|---|---|---|---|
| Interaction | 28.68 | 1 | 28.68 | F (1, 20) = 4.023 | P=0.0586 |
| Diet Factor | 6.137 | 1 | 6.137 | F (1, 20) = 0.8610 | P=0.3645 |
| Disease Factor | 16.42 | 1 | 16.42 | F (1, 20) = 2.303 | P=0.1448 |
| Residual | 142.5 | 20 | 7.127 | | |

| ANOVA table | SS | DF | MS | F (DFn, DFd) | P value |
|---|---|---|---|---|---|
| Interaction | 0.0001364 | 1 | 0.0001364 | F (1, 20) = 0.4993 | P=0.4880 |
| Diet Factor | 0.0009458 | 1 | 0.0009458 | F (1, 20) = 3.462 | P=0.0776 |
| Disease Factor | 0.0002280 | 1 | 0.0002280 | F (1, 20) = 0.8346 | P=0.3718 |
| Residual | 0.005464 | 20 | 0.0002732 | | |

| ANOVA table | SS | DF | MS | F (DFn, DFd) | P value |
|---|---|---|---|---|---|
| Interaction | 2107 | 1 | 2107 | F (1, 20) = 0.1614 | P=0.6922 |
| Diet Factor | 57803 | 1 | 57803 | F (1, 20) = 4.428 | P=0.0482 |
| Disease Factor | 19717 | 1 | 19717 | F (1, 20) = 1.510 | P=0.2334 |
| Residual | 261095 | 20 | 13055 | | |

**B**

| ANOVA table | SS | DF | MS | F (DFn, DFd) | P value |
|---|---|---|---|---|---|
| Interaction | 17459 | 1 | 17459 | F (1, 20) = 1.127 | P=0.3011 |
| Diet Factor | 16468 | 1 | 16468 | F (1, 20) = 1.063 | P=0.3149 |
| Disease Factor | 280227 | 1 | 280227 | F (1, 20) = 18.08 | P=0.0004 |
| Residual | 309937 | 20 | 15497 | | |

| ANOVA table | SS (Type III) | DF | MS | F (DFn, DFd) | P value |
|---|---|---|---|---|---|
| Interaction | 44743 | 1 | 44743 | F (1, 19) = 5.099 | P=0.0359 |
| Diet Factor | 43186 | 1 | 43186 | F (1, 19) = 4.921 | P=0.0389 |
| Disease Factor | 188382 | 1 | 188382 | F (1, 19) = 21.47 | P=0.0002 |
| Residual | 166739 | 19 | 8776 | | |

| ANOVA table | SS | DF | MS | F (DFn, DFd) | P value |
|---|---|---|---|---|---|
| Interaction | 5.141 | 1 | 5.141 | F (1, 20) = 0.8832 | P=0.3585 |
| Diet Factor | 5.023 | 1 | 5.023 | F (1, 20) = 0.8629 | P=0.3640 |
| Disease Factor | 77.96 | 1 | 77.96 | F (1, 20) = 13.39 | P=0.0016 |
| Residual | 116.4 | 20 | 5.821 | | |

| ANOVA table | SS (Type III) | DF | MS | F (DFn, DFd) | P value |
|---|---|---|---|---|---|
| Interaction | 15.67 | 1 | 15.67 | F (1, 19) = 5.680 | P=0.0277 |
| Diet Factor | 15.47 | 1 | 15.47 | F (1, 19) = 5.607 | P=0.0286 |
| Disease Factor | 47.21 | 1 | 47.21 | F (1, 19) = 17.11 | P=0.0006 |
| Residual | 52.41 | 19 | 2.759 | | |

**C**

| ANOVA table | SS (Type III) | DF | MS | F (DFn, DFd) | P value |
|---|---|---|---|---|---|
| Interaction | 2.212 | 1 | 2.212 | F (1, 90) = 15.29 | P=0.0002 |
| Biological Sex | 4.677 | 1 | 4.677 | F (1, 90) = 32.33 | P<0.0001 |
| Diet | 1.412 | 1 | 1.412 | F (1, 90) = 9.756 | P=0.0024 |
| Residual | 13.02 | 90 | 0.1447 | | |

**D**

| ANOVA table | SS (Type III) | DF | MS | F (DFn, DFd) | P value |
|---|---|---|---|---|---|
| Interaction | 0.9114 | 1 | 0.9114 | F (1, 44) = 6.323 | P=0.0156 |
| Biological Sex | 0.4866 | 1 | 0.4866 | F (1, 44) = 3.376 | P=0.0729 |
| Disease | 0.4538 | 1 | 0.4538 | F (1, 44) = 3.148 | P=0.0829 |
| Residual | 6.342 | 44 | 0.1441 | | |

| ANOVA table | SS (Type III) | DF | MS | F (DFn, DFd) | P value |
|---|---|---|---|---|---|
| Interaction | 0.1872 | 1 | 0.1872 | F (1, 42) = 1.622 | P=0.2098 |
| Biological Sex | 6.664 | 1 | 6.664 | F (1, 42) = 57.74 | P<0.0001 |
| Disease | 0.07105 | 1 | 0.07105 | F (1, 42) = 0.6156 | P=0.4371 |
| Residual | 4.847 | 42 | 0.1154 | | |

**Figure S5**: **Amygdalar Myeloid Cell and αSyn Histologic Measures, PLX5622 Chow Consumption, and ANOVA Tables for Main Figure 2 (Depletion Stage)**. Eight-month-old CD1 mice were bilaterally infused with 5 μg PFFs in 1 μL PBS or 1 μL PBS. Five months later, mice were fed control or PLX5622 (1200 ppm) chow for 12 days and euthanized immediately thereafter ($n = 6$ per group out of 24 total sex-balanced mice; males are squares and females are circles). See Methods for exclusion criteria. Sagittal brain sections were stained for phosphorylated (pSer129; mAb EPY1536Y) αSyn, microglia (Iba1), and all nuclei (Hoechst). Images captured at the same camera and software settings on an Olympus IX73 microscope were subjected to Deep Learning (cellSens Dimension; Olympus/Evident) to measure counts and morphological parameters in cortical amygdalae. (**A**) Iba1+ object counts (cells) per field of view (FoV), % area fraction, average area, sphericity, and mean gray intensity. (**B**) pSer129+ object counts per field of view and % area fraction with and without (follow arrows) outliers. (**C**) Average daily diet consumption (PBS and PFF infusion groups collapsed). (**D**) Average daily control or PLX5622 diet consumption in PBS versus PFF infusion groups. Data were analyzed by two-way ANOVA/Bonferroni and graphed as scatterplot bar graphs with means ± 95% confidence intervals. $p$ values ≤ 0.1000 are shown, and the alpha threshold for statistical significance equaled 0.0500. Arrows are placed between graphs that show datapoints before (left) and after (right) the Rout outlier test was applied at Q = 1%.

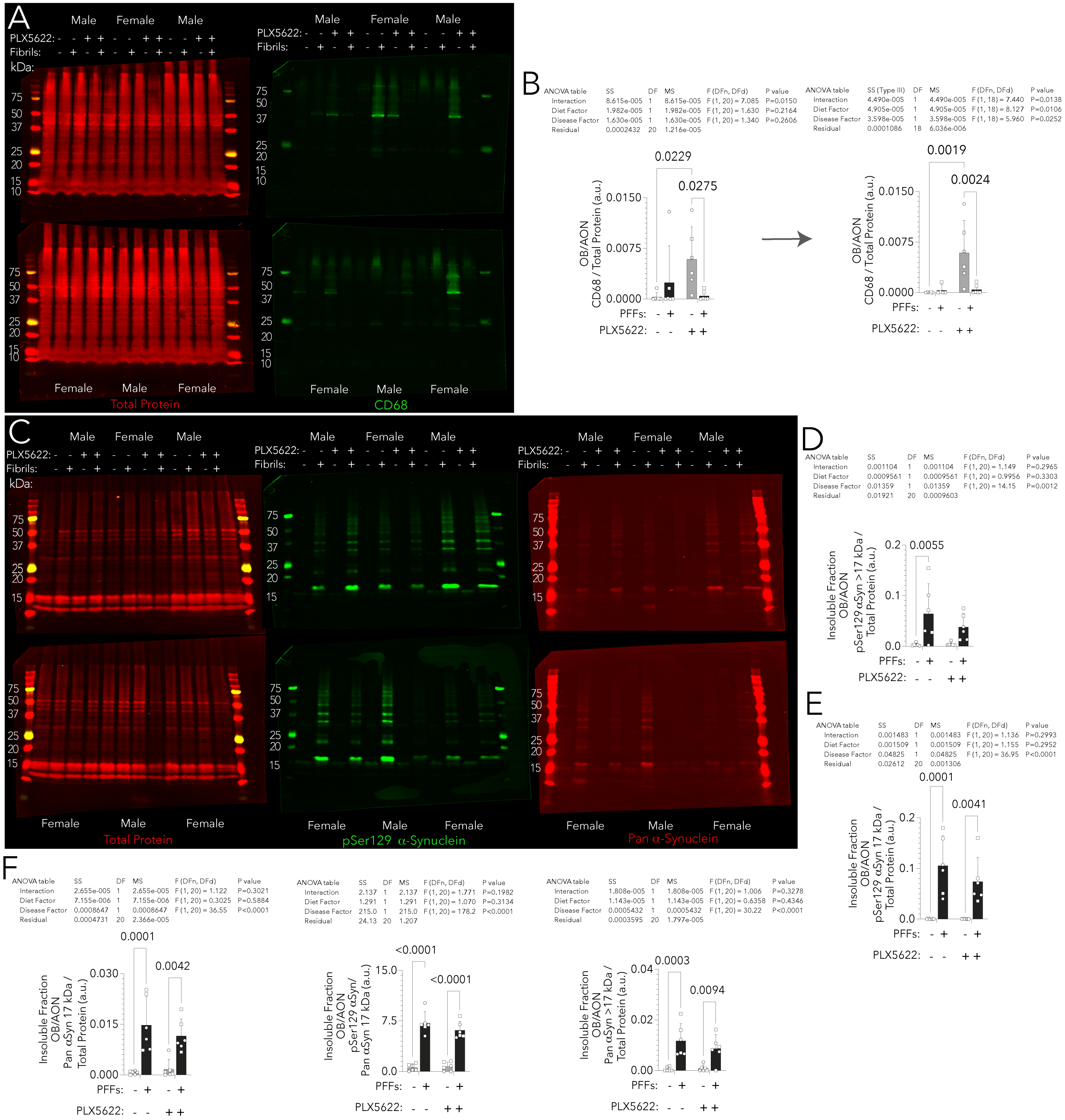


**B**

| ANOVA table | SS | DF | MS | F (DFn, DFd) | P value |
|---|---|---|---|---|---|
| Interaction | 8.615e-005 | 1 | 8.615e-005 | F (1, 20) = 7.085 | P=0.0150 |
| Diet Factor | 1.982e-005 | 1 | 1.982e-005 | F (1, 20) = 1.630 | P=0.2164 |
| Disease Factor | 1.630e-005 | 1 | 1.630e-005 | F (1, 20) = 1.340 | P=0.2606 |
| Residual | 0.0002432 | 20 | 1.216e-005 | | |

| ANOVA table | SS (Type III) | DF | MS | F (DFn, DFd) | P value |
|---|---|---|---|---|---|
| Interaction | 4.490e-005 | 1 | 4.490e-005 | F (1, 18) = 7.440 | P=0.0138 |
| Diet Factor | 4.905e-005 | 1 | 4.905e-005 | F (1, 18) = 8.127 | P=0.0106 |
| Disease Factor | 3.598e-005 | 1 | 3.598e-005 | F (1, 18) = 5.960 | P=0.0252 |
| Residual | 0.0001086 | 18 | 6.036e-006 | | |

**D**

| ANOVA table | SS | DF | MS | F (DFn, DFd) | P value |
|---|---|---|---|---|---|
| Interaction | 0.001104 | 1 | 0.001104 | F (1, 20) = 1.149 | P=0.2965 |
| Diet Factor | 0.0009561 | 1 | 0.0009561 | F (1, 20) = 0.9956 | P=0.3303 |
| Disease Factor | 0.01359 | 1 | 0.01359 | F (1, 20) = 14.15 | P=0.0012 |
| Residual | 0.01921 | 20 | 0.0009603 | | |

**E**

| ANOVA table | SS | DF | MS | F (DFn, DFd) | P value |
|---|---|---|---|---|---|
| Interaction | 0.001483 | 1 | 0.001483 | F (1, 20) = 1.136 | P=0.2993 |
| Diet Factor | 0.001509 | 1 | 0.001509 | F (1, 20) = 1.155 | P=0.2952 |
| Disease Factor | 0.04825 | 1 | 0.04825 | F (1, 20) = 36.95 | P<0.0001 |
| Residual | 0.02612 | 20 | 0.001306 | | |

**F**

| ANOVA table | SS | DF | MS | F (DFn, DFd) | P value |
|---|---|---|---|---|---|
| Interaction | 2.655e-005 | 1 | 2.655e-005 | F (1, 20) = 1.122 | P=0.3021 |
| Diet Factor | 7.155e-006 | 1 | 7.155e-006 | F (1, 20) = 0.3025 | P=0.5884 |
| Disease Factor | 0.0008647 | 1 | 0.0008647 | F (1, 20) = 36.55 | P<0.0001 |
| Residual | 0.0004731 | 20 | 2.366e-005 | | |

| ANOVA table | SS | DF | MS | F (DFn, DFd) | P value |
|---|---|---|---|---|---|
| Interaction | 2.137 | 1 | 2.137 | F (1, 20) = 1.771 | P=0.1982 |
| Diet Factor | 1.291 | 1 | 1.291 | F (1, 20) = 1.070 | P=0.3134 |
| Disease Factor | 215.0 | 1 | 215.0 | F (1, 20) = 178.2 | P<0.0001 |
| Residual | 24.13 | 20 | 1.207 | | |

| ANOVA table | SS | DF | MS | F (DFn, DFd) | P value |
|---|---|---|---|---|---|
| Interaction | 1.808e-005 | 1 | 1.808e-005 | F (1, 20) = 1.006 | P=0.3278 |
| Diet Factor | 1.143e-005 | 1 | 1.143e-005 | F (1, 20) = 0.6358 | P=0.4346 |
| Disease Factor | 0.0005432 | 1 | 0.0005432 | F (1, 20) = 30.22 | P<0.0001 |
| Residual | 0.0003595 | 20 | 1.797e-005 | | |

**Figure S6**: **Complete Sets of CD68 and αSyn Immunoblots, and ANOVA Tables for Main Figures 3 and 4 (Acute Repopulation Stage)**. Eight-month-old CD1 mice were bilaterally infused in the OB/AON with 5 μg PFFs in 1 μL PBS or with 1 μL PBS. Five months later, mice were fed control or PLX5622 (1200 ppm) chow for 12 days and euthanized six weeks after withdrawal of the diet ($n = 6$ per group out of 24 total sex-balanced mice; males are squares and females are circles). See Methods for exclusion criteria. (**A**-**B**) Representative blots and quantification of CD68 levels as a fraction of REVERT Total Protein stain, with and without (follow arrow) outlier. (**C-F**) Ultracentrifugation and sequential extraction of insoluble αSyn in the OB/AON followed by immunoblotting with pSer129 (mAb EPY1536Y) and pan αSyn antibodies (Clone Syn1). The signal of the ~17 kDa band[2] and bands of higher molecular mass were measured separately, as a fraction of the loading control (REVERT Total Protein). Data were analyzed by two-way ANOVA/Bonferroni and graphed as scatterplot bar graphs with means ± 95% confidence intervals. $p$ values ≤ 0.1000 are shown, and the alpha threshold for statistical significance equaled 0.0500. Arrows are placed between graphs that show datapoints before (left) and after (right) the Rout outlier test was applied at Q = 1%.

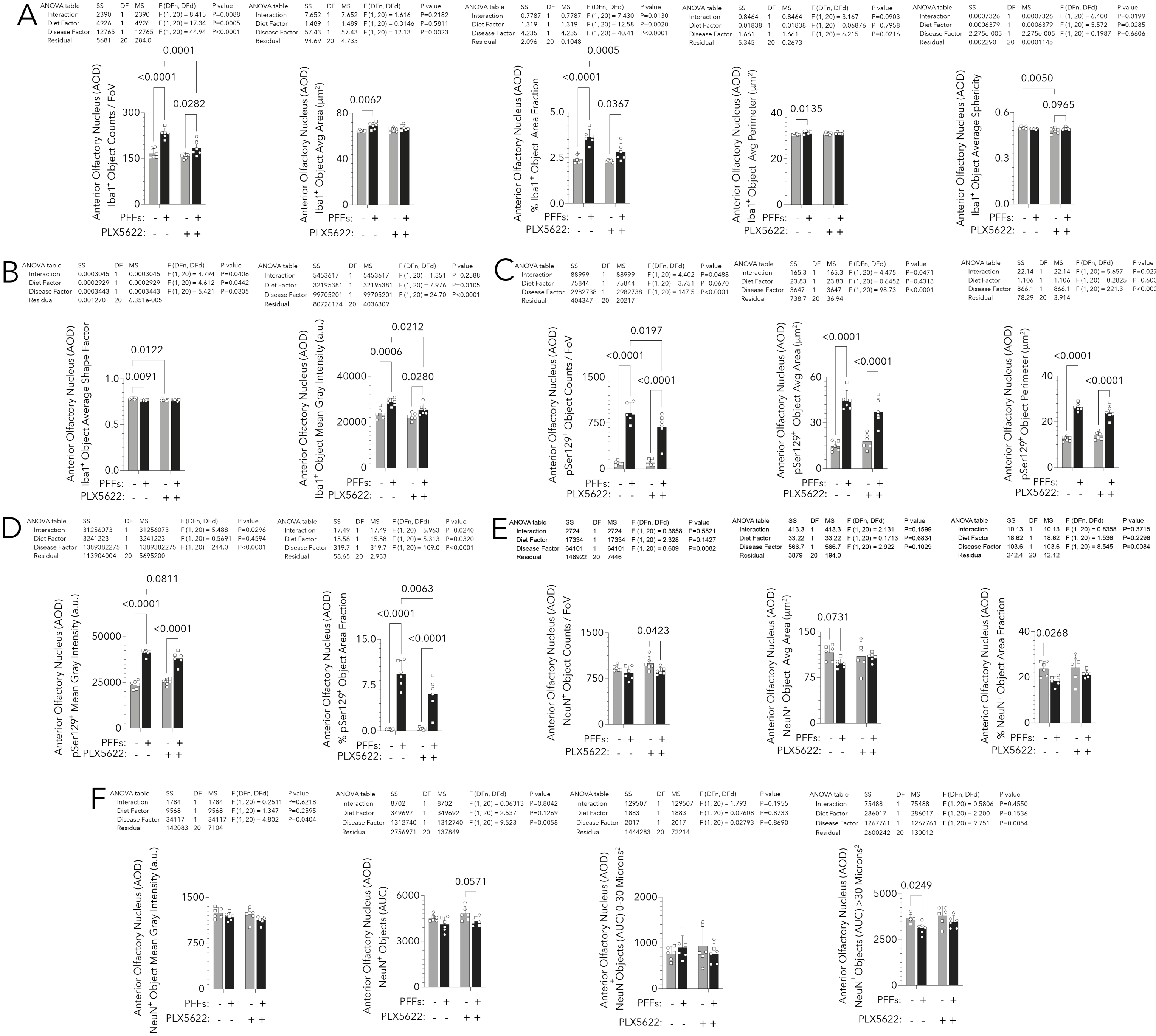



**A**

| ANOVA table | SS | DF | MS | F (DFn, DFd) | P value |
|---|---|---|---|---|---|
| Interaction | 2390 | 1 | 2390 | F (1, 20) = 8.415 | P=0.0088 |
| Diet Factor | 4926 | 1 | 4926 | F (1, 20) = 17.34 | P=0.0005 |
| Disease Factor | 12765 | 1 | 12765 | F (1, 20) = 44.94 | P<0.0001 |
| Residual | 5681 | 20 | 284.0 | | |

| ANOVA table | SS | DF | MS | F (DFn, DFd) | P value |
|---|---|---|---|---|---|
| Interaction | 7.652 | 1 | 7.652 | F (1, 20) = 1.616 | P=0.2182 |
| Diet Factor | 1.489 | 1 | 1.489 | F (1, 20) = 0.3146 | P=0.5811 |
| Disease Factor | 57.43 | 1 | 57.43 | F (1, 20) = 12.13 | P=0.0023 |
| Residual | 94.69 | 20 | 4.735 | | |

| ANOVA table | SS | DF | MS | F (DFn, DFd) | P value |
|---|---|---|---|---|---|
| Interaction | 0.7787 | 1 | 0.7787 | F (1, 20) = 7.430 | P=0.0130 |
| Diet Factor | 1.319 | 1 | 1.319 | F (1, 20) = 12.58 | P=0.0020 |
| Disease Factor | 4.235 | 1 | 4.235 | F (1, 20) = 40.41 | P<0.0001 |
| Residual | 2.096 | 20 | 0.1048 | | |

| ANOVA table | SS | DF | MS | F (DFn, DFd) | P value |
|---|---|---|---|---|---|
| Interaction | 0.8464 | 1 | 0.8464 | F (1, 20) = 3.167 | P=0.0903 |
| Diet Factor | 0.01838 | 1 | 0.01838 | F (1, 20) = 0.06876 | P=0.7958 |
| Disease Factor | 1.661 | 1 | 1.661 | F (1, 20) = 6.215 | P=0.0216 |
| Residual | 5.345 | 20 | 0.2673 | | |

| ANOVA table | SS | DF | MS | F (DFn, DFd) | P value |
|---|---|---|---|---|---|
| Interaction | 0.0007326 | 1 | 0.0007326 | F (1, 20) = 6.400 | P=0.0199 |
| Diet Factor | 0.0006379 | 1 | 0.0006379 | F (1, 20) = 5.572 | P=0.0285 |
| Disease Factor | 2.275e-005 | 1 | 2.275e-005 | F (1, 20) = 0.1987 | P=0.6606 |
| Residual | 0.002290 | 20 | 0.0001145 | | |

**B**

| ANOVA table | SS | DF | MS | F (DFn, DFd) | P value |
|---|---|---|---|---|---|
| Interaction | 0.0003045 | 1 | 0.0003045 | F (1, 20) = 4.794 | P=0.0406 |
| Diet Factor | 0.0002929 | 1 | 0.0002929 | F (1, 20) = 4.612 | P=0.0442 |
| Disease Factor | 0.0003443 | 1 | 0.0003443 | F (1, 20) = 5.421 | P=0.0305 |
| Residual | 0.001270 | 20 | 6.351e-005 | | |

| ANOVA table | SS | DF | MS | F (DFn, DFd) | P value |
|---|---|---|---|---|---|
| Interaction | 5453617 | 1 | 5453617 | F (1, 20) = 1.351 | P=0.2588 |
| Diet Factor | 32195381 | 1 | 32195381 | F (1, 20) = 7.976 | P=0.0105 |
| Disease Factor | 99705201 | 1 | 99705201 | F (1, 20) = 24.70 | P<0.0001 |
| Residual | 80726174 | 20 | 4036309 | | |

**C**

| ANOVA table | SS | DF | MS | F (DFn, DFd) | P value |
|---|---|---|---|---|---|
| Interaction | 88999 | 1 | 88999 | F (1, 20) = 4.402 | P=0.0488 |
| Diet Factor | 75844 | 1 | 75844 | F (1, 20) = 3.751 | P=0.0670 |
| Disease Factor | 2982738 | 1 | 2982738 | F (1, 20) = 147.5 | P<0.0001 |
| Residual | 404347 | 20 | 20217 | | |

| ANOVA table | SS | DF | MS | F (DFn, DFd) | P value |
|---|---|---|---|---|---|
| Interaction | 165.3 | 1 | 165.3 | F (1, 20) = 4.475 | P=0.0471 |
| Diet Factor | 23.83 | 1 | 23.83 | F (1, 20) = 0.6452 | P=0.4313 |
| Disease Factor | 3647 | 1 | 3647 | F (1, 20) = 98.73 | P<0.0001 |
| Residual | 738.7 | 20 | 36.94 | | |

| ANOVA table | SS | DF | MS | F (DFn, DFd) | P value |
|---|---|---|---|---|---|
| Interaction | 22.14 | 1 | 22.14 | F (1, 20) = 5.657 | P=0.0275 |
| Diet Factor | 1.106 | 1 | 1.106 | F (1, 20) = 0.2825 | P=0.6009 |
| Disease Factor | 866.1 | 1 | 866.1 | F (1, 20) = 221.3 | P<0.0001 |
| Residual | 78.29 | 20 | 3.914 | | |

**D**

| ANOVA table | SS | DF | MS | F (DFn, DFd) | P value |
|---|---|---|---|---|---|
| Interaction | 31256073 | 1 | 31256073 | F (1, 20) = 5.488 | P=0.0296 |
| Diet Factor | 3241223 | 1 | 3241223 | F (1, 20) = 0.5691 | P=0.4594 |
| Disease Factor | 1389382275 | 1 | 1389382275 | F (1, 20) = 244.0 | P<0.0001 |
| Residual | 113904004 | 20 | 5695200 | | |

| ANOVA table | SS | DF | MS | F (DFn, DFd) | P value |
|---|---|---|---|---|---|
| Interaction | 17.49 | 1 | 17.49 | F (1, 20) = 5.963 | P=0.0240 |
| Diet Factor | 15.58 | 1 | 15.58 | F (1, 20) = 5.313 | P=0.0320 |
| Disease Factor | 319.7 | 1 | 319.7 | F (1, 20) = 109.0 | P<0.0001 |
| Residual | 58.65 | 20 | 2.933 | | |

**E**

| ANOVA table | SS | DF | MS | F (DFn, DFd) | P value |
|---|---|---|---|---|---|
| Interaction | 2724 | 1 | 2724 | F (1, 20) = 0.3658 | P=0.5521 |
| Diet Factor | 17334 | 1 | 17334 | F (1, 20) = 2.328 | P=0.1427 |
| Disease Factor | 64101 | 1 | 64101 | F (1, 20) = 8.609 | P=0.0082 |
| Residual | 148922 | 20 | 7446 | | |

| ANOVA table | SS | DF | MS | F (DFn, DFd) | P value |
|---|---|---|---|---|---|
| Interaction | 413.3 | 1 | 413.3 | F (1, 20) = 2.131 | P=0.1599 |
| Diet Factor | 33.22 | 1 | 33.22 | F (1, 20) = 0.1713 | P=0.6834 |
| Disease Factor | 566.7 | 1 | 566.7 | F (1, 20) = 2.922 | P=0.1029 |
| Residual | 3879 | 20 | 194.0 | | |

| ANOVA table | SS | DF | MS | F (DFn, DFd) | P value |
|---|---|---|---|---|---|
| Interaction | 10.13 | 1 | 10.13 | F (1, 20) = 0.8358 | P=0.3715 |
| Diet Factor | 18.62 | 1 | 18.62 | F (1, 20) = 1.536 | P=0.2296 |
| Disease Factor | 103.6 | 1 | 103.6 | F (1, 20) = 8.545 | P=0.0084 |
| Residual | 242.4 | 20 | 12.12 | | |

**F**

| ANOVA table | SS | DF | MS | F (DFn, DFd) | P value |
|---|---|---|---|---|---|
| Interaction | 1784 | 1 | 1784 | F (1, 20) = 0.2511 | P=0.6218 |
| Diet Factor | 9568 | 1 | 9568 | F (1, 20) = 1.347 | P=0.2595 |
| Disease Factor | 34117 | 1 | 34117 | F (1, 20) = 4.802 | P=0.0404 |
| Residual | 142083 | 20 | 7104 | | |

| ANOVA table | SS | DF | MS | F (DFn, DFd) | P value |
|---|---|---|---|---|---|
| Interaction | 8702 | 1 | 8702 | F (1, 20) = 0.06313 | P=0.8042 |
| Diet Factor | 349692 | 1 | 349692 | F (1, 20) = 2.537 | P=0.1269 |
| Disease Factor | 1312740 | 1 | 1312740 | F (1, 20) = 9.523 | P=0.0058 |
| Residual | 2756971 | 20 | 137849 | | |

| ANOVA table | SS | DF | MS | F (DFn, DFd) | P value |
|---|---|---|---|---|---|
| Interaction | 129507 | 1 | 129507 | F (1, 20) = 1.793 | P=0.1955 |
| Diet Factor | 1883 | 1 | 1883 | F (1, 20) = 0.02608 | P=0.8733 |
| Disease Factor | 2017 | 1 | 2017 | F (1, 20) = 0.02793 | P=0.8690 |
| Residual | 1444283 | 20 | 72214 | | |

| ANOVA table | SS | DF | MS | F (DFn, DFd) | P value |
|---|---|---|---|---|---|
| Interaction | 75488 | 1 | 75488 | F (1, 20) = 0.5806 | P=0.4550 |
| Diet Factor | 286017 | 1 | 286017 | F (1, 20) = 2.200 | P=0.1536 |
| Disease Factor | 1267761 | 1 | 1267761 | F (1, 20) = 9.751 | P=0.0054 |
| Residual | 2600242 | 20 | 130012 | | |

**Figure S7**: **Anterior Olfactory Nuclear Histologic Measures and ANOVA Tables for Main Figures 3 and 6 (Acute Repopulation Stage)**. Eight-month-old CD1 mice were bilaterally infused in the OB/AON with 5 μg PFFs in 1 μL PBS or with 1 μL PBS. Five months later, mice were fed control or PLX5622 (1200 ppm) chow for 12 days and euthanized six weeks after withdrawal of the diet ($n$ = 6 per group out of 24 total sex-balanced mice; males are squares and females are circles). See Methods for exclusion criteria. Sagittal brain sections were stained for phosphorylated (pSer129) αSyn, microglia (Iba1), neuronal nuclei (NeuN), and all nuclei (Hoechst). Images captured at the same camera and software settings on an Olympus IX83 microscope were subjected to Deep Learning (cellSens Dimension; Olympus/Evident) to measure counts and morphological parameters in the dorsal subdivisions of the anterior olfactory nucleus (AOD). (**A**) Iba1+ object counts (cells) per field of view (FoV), average area, % area fraction, average perimeter, and sphericity. (**B**) Iba1+ shape factor and mean gray intensity. (**C**) pSer129+ object counts per field of view, average area, and average perimeter. (**D**) pSer129+ object mean gray intensity and % area fraction. (**E**) NeuN+ object counts per field of view, average area, and % area fraction. (**F**) NeuN+ object mean gray intensity, area under the curve (AUC) calculated from frequency distribution curves shown in **Figure 6B**, NeuN AUC calculated for smaller-sized NeuN+ objects (0-30 microns$^2$), and larger-sized NeuN+ objects (>30 microns$^2$). Data were analyzed by two-way ANOVA/Bonferroni and graphed as scatterplot bar graphs with means ± 95% confidence intervals. $p$ values ≤ 0.1000 are shown, and the alpha threshold for statistical significance equaled 0.0500.

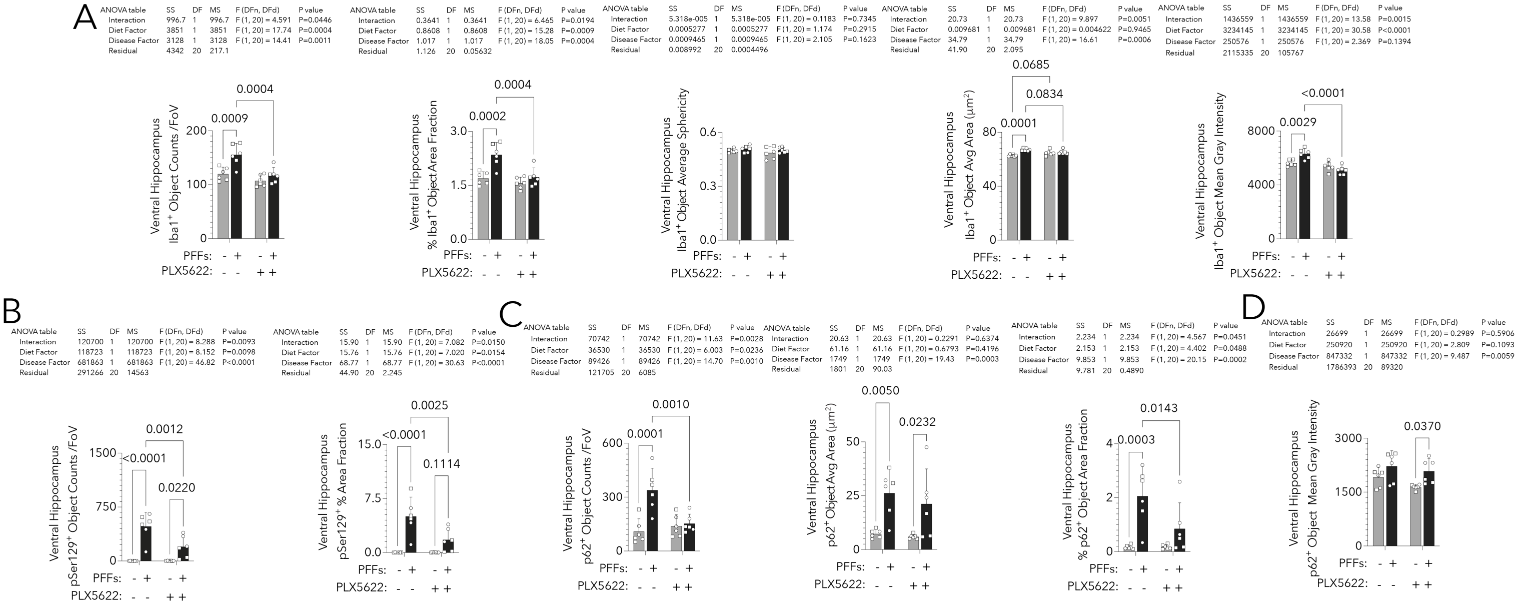


A

| ANOVA table | SS | DF | MS | F (DFn, DFd) | P value |
| --- | --- | --- | --- | --- | --- |
| Interaction | 996.7 | 1 | 996.7 | F (1, 20) = 4.591 | P=0.0446 |
| Diet Factor | 3851 | 1 | 3851 | F (1, 20) = 17.74 | P=0.0004 |
| Disease Factor | 3128 | 1 | 3128 | F (1, 20) = 14.41 | P=0.0011 |
| Residual | 4342 | 20 | 217.1 | | |

| ANOVA table | SS | DF | MS | F (DFn, DFd) | P value |
| --- | --- | --- | --- | --- | --- |
| Interaction | 0.3641 | 1 | 0.3641 | F (1, 20) = 6.465 | P=0.0194 |
| Diet Factor | 0.8608 | 1 | 0.8608 | F (1, 20) = 15.28 | P=0.0009 |
| Disease Factor | 1.017 | 1 | 1.017 | F (1, 20) = 18.05 | P=0.0004 |
| Residual | 1.126 | 20 | 0.05632 | | |

| ANOVA table | SS | DF | MS | F (DFn, DFd) | P value |
| --- | --- | --- | --- | --- | --- |
| Interaction | 5.318e-005 | 1 | 5.318e-005 | F (1, 20) = 0.1183 | P=0.7345 |
| Diet Factor | 0.0005277 | 1 | 0.0005277 | F (1, 20) = 1.174 | P=0.2915 |
| Disease Factor | 0.0009465 | 1 | 0.0009465 | F (1, 20) = 2.105 | P=0.1623 |
| Residual | 0.008992 | 20 | 0.0004496 | | |

| ANOVA table | SS | DF | MS | F (DFn, DFd) | P value |
| --- | --- | --- | --- | --- | --- |
| Interaction | 20.73 | 1 | 20.73 | F (1, 20) = 9.897 | P=0.0051 |
| Diet Factor | 0.009681 | 1 | 0.009681 | F (1, 20) = 0.004622 | P=0.9465 |
| Disease Factor | 34.79 | 1 | 34.79 | F (1, 20) = 16.61 | P=0.0006 |
| Residual | 41.90 | 20 | 2.095 | | |

| ANOVA table | SS | DF | MS | F (DFn, DFd) | P value |
| --- | --- | --- | --- | --- | --- |
| Interaction | 1436559 | 1 | 1436559 | F (1, 20) = 13.58 | P=0.0015 |
| Diet Factor | 3234145 | 1 | 3234145 | F (1, 20) = 30.58 | P<0.0001 |
| Disease Factor | 250576 | 1 | 250576 | F (1, 20) = 2.369 | P=0.1394 |
| Residual | 2115335 | 20 | 105767 | | |

B

| ANOVA table | SS | DF | MS | F (DFn, DFd) | P value |
| --- | --- | --- | --- | --- | --- |
| Interaction | 120700 | 1 | 120700 | F (1, 20) = 8.288 | P=0.0093 |
| Diet Factor | 118723 | 1 | 118723 | F (1, 20) = 8.152 | P=0.0098 |
| Disease Factor | 681863 | 1 | 681863 | F (1, 20) = 46.82 | P<0.0001 |
| Residual | 291266 | 20 | 14563 | | |

| ANOVA table | SS | DF | MS | F (DFn, DFd) | P value |
| --- | --- | --- | --- | --- | --- |
| Interaction | 15.90 | 1 | 15.90 | F (1, 20) = 7.082 | P=0.0150 |
| Diet Factor | 15.76 | 1 | 15.76 | F (1, 20) = 7.020 | P=0.0154 |
| Disease Factor | 68.77 | 1 | 68.77 | F (1, 20) = 30.63 | P<0.0001 |
| Residual | 44.90 | 20 | 2.245 | | |

C

| ANOVA table | SS | DF | MS | F (DFn, DFd) | P value |
| --- | --- | --- | --- | --- | --- |
| Interaction | 70742 | 1 | 70742 | F (1, 20) = 11.63 | P=0.0028 |
| Diet Factor | 36530 | 1 | 36530 | F (1, 20) = 6.003 | P=0.0236 |
| Disease Factor | 89426 | 1 | 89426 | F (1, 20) = 14.70 | P=0.0010 |
| Residual | 121705 | 20 | 6085 | | |

| ANOVA table | SS | DF | MS | F (DFn, DFd) | P value |
| --- | --- | --- | --- | --- | --- |
| Interaction | 20.63 | 1 | 20.63 | F (1, 20) = 0.2291 | P=0.6374 |
| Diet Factor | 61.16 | 1 | 61.16 | F (1, 20) = 0.6793 | P=0.4196 |
| Disease Factor | 1749 | 1 | 1749 | F (1, 20) = 19.43 | P=0.0003 |
| Residual | 1801 | 20 | 90.03 | | |

| ANOVA table | SS | DF | MS | F (DFn, DFd) | P value |
| --- | --- | --- | --- | --- | --- |
| Interaction | 2.234 | 1 | 2.234 | F (1, 20) = 4.567 | P=0.0451 |
| Diet Factor | 2.153 | 1 | 2.153 | F (1, 20) = 4.402 | P=0.0488 |
| Disease Factor | 9.853 | 1 | 9.853 | F (1, 20) = 20.15 | P=0.0002 |
| Residual | 9.781 | 20 | 0.4890 | | |

D

| ANOVA table | SS | DF | MS | F (DFn, DFd) | P value |
| --- | --- | --- | --- | --- | --- |
| Interaction | 26699 | 1 | 26699 | F (1, 20) = 0.2989 | P=0.5906 |
| Diet Factor | 250920 | 1 | 250920 | F (1, 20) = 2.809 | P=0.1093 |
| Disease Factor | 847332 | 1 | 847332 | F (1, 20) = 9.487 | P=0.0059 |
| Residual | 1786393 | 20 | 89320 | | |

**Figure S8: Ventral Hippocampal Histologic Measures and ANOVA Tables for Main Figures 3 and 7 (Acute Repopulation Stage)**. Eight-month-old CD1 mice were bilaterally infused in the OB/AON with 5 μg PFFs in 1 μL PBS or with 1 μL PBS. Five months later, mice were fed control or PLX5622 (1200 ppm) chow for 12 days and euthanized six weeks after withdrawal of the diet ($n = 6$ per group out of 24 total sex-balanced mice; males are squares and females are circles). See Methods for exclusion criteria. Sagittal brain sections were stained for phosphorylated αSyn (pSer129; mAb EPY1536Y), microglia (Iba1), p62, and all nuclei (Hoechst). Images captured at the same camera and software settings on an Olympus IX83 microscope were subjected to Deep Learning (cellSens Dimension; Olympus/Evident) to measure counts and morphological parameters in the ventral hippocampi. (**A**) Iba1+ object counts per field of view (FoV), % area fraction, sphericity, average area, and mean gray intensity. (**B**) pSer129+ object counts per field of view and % area fraction. (**C**) p62+ object counts per field of view, average area, and % area fraction. (**D**) p62+ object mean gray intensity. Data were analyzed by two-way ANOVA/Bonferroni and graphed as scatterplot bar graphs with means ± 95% confidence intervals. $p$ values ≤ 0.1000 are shown, and the alpha threshold for statistical significance equaled 0.0500.

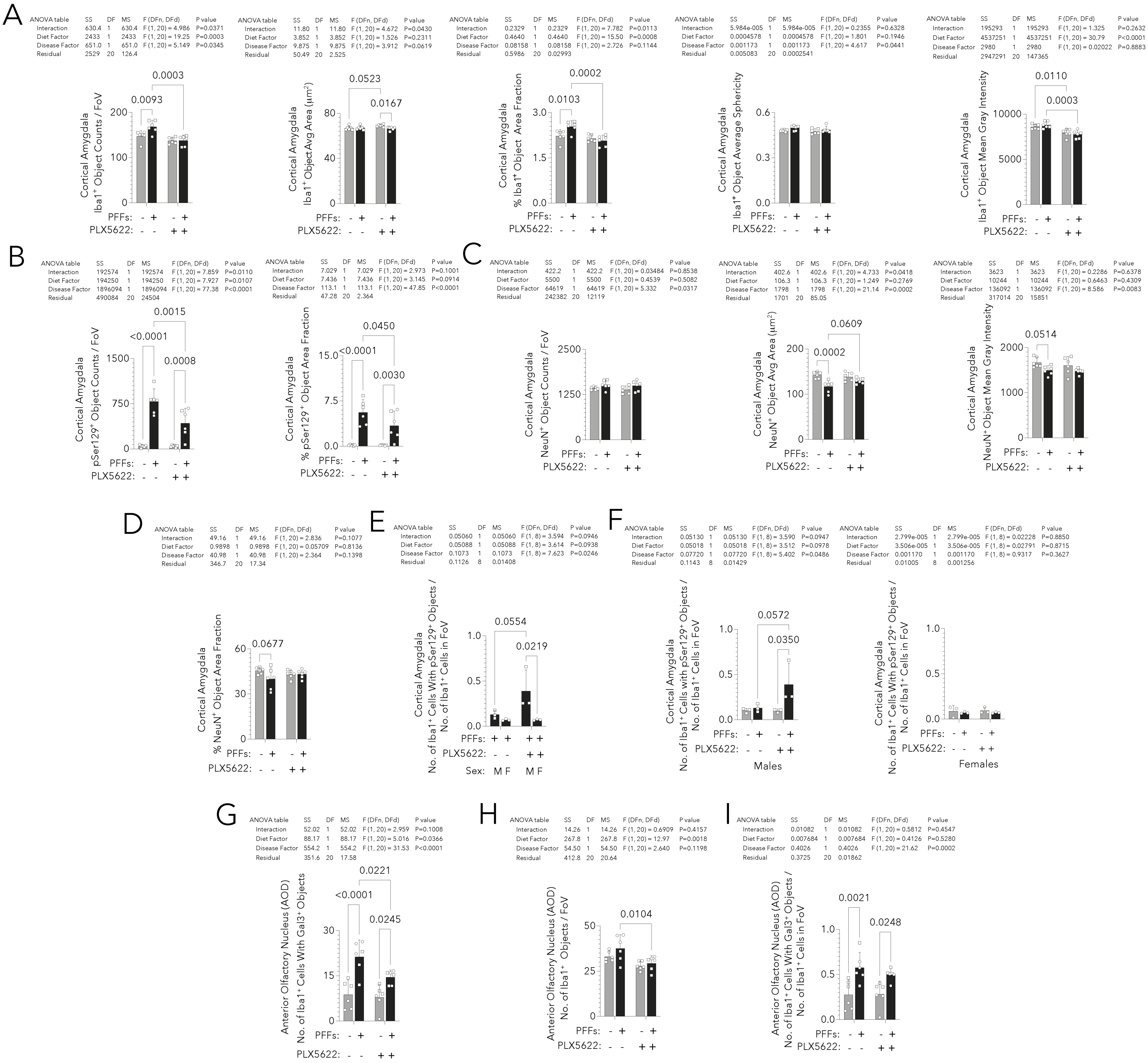

**A**

| ANOVA table | SS | DF | MS | F (DFn, DFd) | P value |
|---|---|---|---|---|---|
| Interaction | 630.4 | 1 | 630.4 | F (1, 20) = 4.986 | P=0.0371 |
| Diet Factor | 2433 | 1 | 2433 | F (1, 20) = 19.25 | P=0.0003 |
| Disease Factor | 651.0 | 1 | 651.0 | F (1, 20) = 5.149 | P=0.0345 |
| Residual | 2529 | 20 | 126.4 | | |



| ANOVA table | SS | DF | MS | F (DFn, DFd) | P value |
|---|---|---|---|---|---|
| Interaction | 11.80 | 1 | 11.80 | F (1, 20) = 4.672 | P=0.0430 |
| Diet Factor | 3.852 | 1 | 3.852 | F (1, 20) = 1.526 | P=0.2311 |
| Disease Factor | 9.875 | 1 | 9.875 | F (1, 20) = 3.912 | P=0.0619 |
| Residual | 50.49 | 20 | 2.525 | | |



| ANOVA table | SS | DF | MS | F (DFn, DFd) | P value |
|---|---|---|---|---|---|
| Interaction | 0.2329 | 1 | 0.2329 | F (1, 20) = 7.782 | P=0.0113 |
| Diet Factor | 0.4640 | 1 | 0.4640 | F (1, 20) = 15.50 | P=0.0008 |
| Disease Factor | 0.08158 | 1 | 0.08158 | F (1, 20) = 2.726 | P=0.1144 |
| Residual | 0.5986 | 20 | 0.02993 | | |



| ANOVA table | SS | DF | MS | F (DFn, DFd) | P value |
|---|---|---|---|---|---|
| Interaction | 5.984e-005 | 1 | 5.984e-005 | F (1, 20) = 0.2355 | P=0.6328 |
| Diet Factor | 0.0004578 | 1 | 0.0004578 | F (1, 20) = 1.801 | P=0.1946 |
| Disease Factor | 0.001173 | 1 | 0.001173 | F (1, 20) = 4.617 | P=0.0441 |
| Residual | 0.005083 | 20 | 0.0002541 | | |



| ANOVA table | SS | DF | MS | F (DFn, DFd) | P value |
|---|---|---|---|---|---|
| Interaction | 195293 | 1 | 195293 | F (1, 20) = 1.325 | P=0.2632 |
| Diet Factor | 4537251 | 1 | 4537251 | F (1, 20) = 30.79 | P<0.0001 |
| Disease Factor | 2980 | 1 | 2980 | F (1, 20) = 0.02022 | P=0.8883 |
| Residual | 2947291 | 20 | 147365 | | |



**B**

| ANOVA table | SS | DF | MS | F (DFn, DFd) | P value |
|---|---|---|---|---|---|
| Interaction | 192574 | 1 | 192574 | F (1, 20) = 7.859 | P=0.0110 |
| Diet Factor | 194250 | 1 | 194250 | F (1, 20) = 7.927 | P=0.0107 |
| Disease Factor | 1896094 | 1 | 1896094 | F (1, 20) = 77.38 | P<0.0001 |
| Residual | 490084 | 20 | 24504 | | |



| ANOVA table | SS | DF | MS | F (DFn, DFd) | P value |
|---|---|---|---|---|---|
| Interaction | 7.029 | 1 | 7.029 | F (1, 20) = 2.973 | P=0.1001 |
| Diet Factor | 7.436 | 1 | 7.436 | F (1, 20) = 3.145 | P=0.0914 |
| Disease Factor | 113.1 | 1 | 113.1 | F (1, 20) = 47.85 | P<0.0001 |
| Residual | 47.28 | 20 | 2.364 | | |



**C**

| ANOVA table | SS | DF | MS | F (DFn, DFd) | P value |
|---|---|---|---|---|---|
| Interaction | 422.2 | 1 | 422.2 | F (1, 20) = 0.03484 | P=0.8538 |
| Diet Factor | 5500 | 1 | 5500 | F (1, 20) = 0.4539 | P=0.5082 |
| Disease Factor | 64619 | 1 | 64619 | F (1, 20) = 5.332 | P=0.0317 |
| Residual | 242382 | 20 | 12119 | | |



| ANOVA table | SS | DF | MS | F (DFn, DFd) | P value |
|---|---|---|---|---|---|
| Interaction | 402.6 | 1 | 402.6 | F (1, 20) = 4.733 | P=0.0418 |
| Diet Factor | 106.3 | 1 | 106.3 | F (1, 20) = 1.249 | P=0.2769 |
| Disease Factor | 1798 | 1 | 1798 | F (1, 20) = 21.14 | P=0.0002 |
| Residual | 1701 | 20 | 85.05 | | |



| ANOVA table | SS | DF | MS | F (DFn, DFd) | P value |
|---|---|---|---|---|---|
| Interaction | 3623 | 1 | 3623 | F (1, 20) = 0.2286 | P=0.6378 |
| Diet Factor | 10244 | 1 | 10244 | F (1, 20) = 0.6463 | P=0.4309 |
| Disease Factor | 136092 | 1 | 136092 | F (1, 20) = 8.586 | P=0.0083 |
| Residual | 317014 | 20 | 15851 | | |



**D**

| ANOVA table | SS | DF | MS | F (DFn, DFd) | P value |
|---|---|---|---|---|---|
| Interaction | 49.16 | 1 | 49.16 | F (1, 20) = 2.836 | P=0.1077 |
| Diet Factor | 0.9898 | 1 | 0.9898 | F (1, 20) = 0.05709 | P=0.8136 |
| Disease Factor | 40.98 | 1 | 40.98 | F (1, 20) = 2.364 | P=0.1398 |
| Residual | 346.7 | 20 | 17.34 | | |



**E**

| ANOVA table | SS | DF | MS | F (DFn, DFd) | P value |
|---|---|---|---|---|---|
| Interaction | 0.05060 | 1 | 0.05060 | F (1, 8) = 3.594 | P=0.0946 |
| Diet Factor | 0.05088 | 1 | 0.05088 | F (1, 8) = 3.614 | P=0.0938 |
| Disease Factor | 0.1073 | 1 | 0.1073 | F (1, 8) = 7.623 | P=0.0246 |
| Residual | 0.1126 | 8 | 0.01408 | | |



**F**

| ANOVA table | SS | DF | MS | F (DFn, DFd) | P value |
|---|---|---|---|---|---|
| Interaction | 0.05130 | 1 | 0.05130 | F (1, 8) = 3.590 | P=0.0947 |
| Diet Factor | 0.05018 | 1 | 0.05018 | F (1, 8) = 3.512 | P=0.0978 |
| Disease Factor | 0.07720 | 1 | 0.07720 | F (1, 8) = 5.402 | P=0.0486 |
| Residual | 0.1143 | 8 | 0.01429 | | |



| ANOVA table | SS | DF | MS | F (DFn, DFd) | P value |
|---|---|---|---|---|---|
| Interaction | 2.799e-005 | 1 | 2.799e-005 | F (1, 8) = 0.02228 | P=0.8850 |
| Diet Factor | 3.506e-005 | 1 | 3.506e-005 | F (1, 8) = 0.02791 | P=0.8715 |
| Disease Factor | 0.001170 | 1 | 0.001170 | F (1, 8) = 0.9317 | P=0.3627 |
| Residual | 0.01005 | 8 | 0.001256 | | |



**G**

| ANOVA table | SS | DF | MS | F (DFn, DFd) | P value |
|---|---|---|---|---|---|
| Interaction | 52.02 | 1 | 52.02 | F (1, 20) = 2.959 | P=0.1008 |
| Diet Factor | 88.17 | 1 | 88.17 | F (1, 20) = 5.016 | P=0.0366 |
| Disease Factor | 554.2 | 1 | 554.2 | F (1, 20) = 31.53 | P<0.0001 |
| Residual | 351.6 | 20 | 17.58 | | |



**H**

| ANOVA table | SS | DF | MS | F (DFn, DFd) | P value |
|---|---|---|---|---|---|
| Interaction | 14.26 | 1 | 14.26 | F (1, 20) = 0.6909 | P=0.4157 |
| Diet Factor | 267.8 | 1 | 267.8 | F (1, 20) = 12.97 | P=0.0018 |
| Disease Factor | 54.50 | 1 | 54.50 | F (1, 20) = 2.640 | P=0.1198 |
| Residual | 412.8 | 20 | 20.64 | | |



**I**

| ANOVA table | SS | DF | MS | F (DFn, DFd) | P value |
|---|---|---|---|---|---|
| Interaction | 0.01082 | 1 | 0.01082 | F (1, 20) = 0.5812 | P=0.4547 |
| Diet Factor | 0.007684 | 1 | 0.007684 | F (1, 20) = 0.4126 | P=0.5280 |
| Disease Factor | 0.4026 | 1 | 0.4026 | F (1, 20) = 21.62 | P=0.0002 |
| Residual | 0.3725 | 20 | 0.01862 | | |



**Figure S9**: **Cortical Amygdalar Histologic Measures, Galectin-3+ Cell Counts in the Anterior Olfactory Nucleus, and ANOVA Tables for Main Figures 3, 6, 7, and 10 (Acute Repopulation Stage)**. Eight-month-old CD1 mice were bilaterally infused in the OB/AON with 5 μg PFFs in 1 μL PBS or with 1 μL PBS. Five months later, mice were fed control or PLX5622 (1200 ppm) chow for 12 days and euthanized six weeks after withdrawal of the diet ($n = 6$ per group out of 24 total sex-balanced mice; males are squares and females are circles). See Methods for exclusion criteria. Sagittal brain sections were stained for phosphorylated αSyn (pSer129; mAb EPY1536Y), microglia (Iba1), p62, and all nuclei (Hoechst). Images captured at the same camera and software settings on an Olympus IX83 microscope were subjected to Deep Learning (cellSens Dimension; Olympus/Evident) to measure counts and morphological parameters in the cortical amygdala. (**A**) Iba1+ object counts per field of view (FoV), average area, % area fraction, sphericity, and mean gray intensity. (**B**) pSer129+ object counts and % area fraction. (**C**) NeuN+ object counts per field of view, average area, and mean gray intensity. (**D**) NeuN+ object % area fraction. (**E-F**) Z stacks were captured at the same settings across groups, to count the fraction of Iba1+ cells housing pSer129+ objects within somal boundaries. The numbers of engulfed pSer129 αSyn+ objects were counted per 40× field of view, in two posteromedial cortical amygdala images per section, in two sections per mouse (four images per mouse), and expressed as a fraction of total Iba1+ cell counts in the same field of view. Data are graphed in **E** without PBS-infused mice for clarity. (**G-I**) Sagittal brain slices from the same acute repopulation cohort (6 weeks after control/PLX5622 diet withdrawal) were immunostained for Iba1 and galectin-3. Three *z* stacks of the dorsal subdivision of the anterior olfactory nucleus (AOD) were captured per mouse (72 images in total), at the same camera and exposure settings, and subjected to quantification of Iba1+ cells containing galectin-3 signal, total Iba1+ cell counts per field of view, and Iba1+ cells containing galectin-3 as a fraction of the total number of Iba1+ cells. Data were analyzed by two-way ANOVA/Bonferroni and graphed as scatterplot bar graphs with means ± 95% confidence intervals. *p* values ≤ 0.1000 are shown, and the alpha threshold for statistical significance equaled 0.0500.

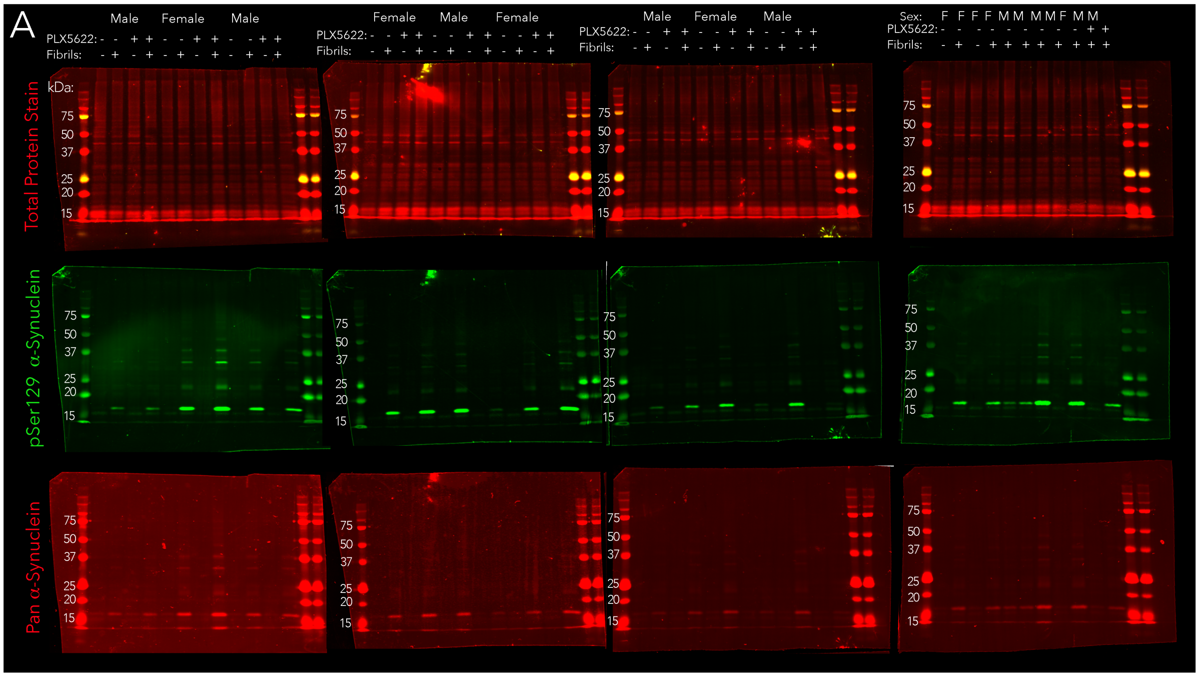


**B**

| ANOVA table | SS (Type III) | DF | MS | F (DFn, DFd) | P value |
|---|---|---|---|---|---|
| Interaction | 2.897 | 1 | 2.897 | F (1, 20) = 0.8910 | P=0.3565 |
| Diet Factor | 2.427 | 1 | 2.427 | F (1, 20) = 0.7464 | P=0.3979 |
| Disease Factor | 46.40 | 1 | 46.40 | F (1, 20) = 14.27 | P=0.0012 |
| Residual | 65.04 | 20 | 3.252 | | |

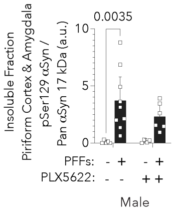


**C**

| ANOVA table | SS (Type III) | DF | MS | F (DFn, DFd) | P value |
|---|---|---|---|---|---|
| Interaction | 1.332 | 1 | 1.332 | F (1, 16) = 1.816 | P=0.1966 |
| Diet Factor | 1.643 | 1 | 1.643 | F (1, 16) = 2.240 | P=0.1540 |
| Disease Factor | 112.3 | 1 | 112.3 | F (1, 16) = 153.1 | P<0.0001 |
| Residual | 11.74 | 16 | 0.7335 | | |

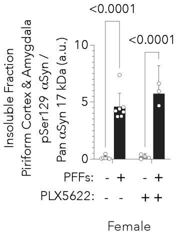


**D**

| ANOVA table | SS (Type III) | DF | MS | F (DFn, DFd) | P value |
|---|---|---|---|---|---|
| Interaction | 0.03315 | 1 | 0.03315 | F (1, 20) = 0.8833 | P=0.3585 |
| Diet Factor | 0.03277 | 1 | 0.03277 | F (1, 20) = 0.8733 | P=0.3612 |
| Disease Factor | 0.1802 | 1 | 0.1802 | F (1, 20) = 4.803 | P=0.0404 |
| Residual | 0.7505 | 20 | 0.03752 | | |

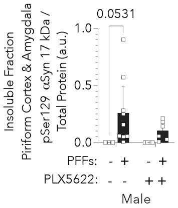


| ANOVA table | SS (Type III) | DF | MS | F (DFn, DFd) | P value |
|---|---|---|---|---|---|
| Interaction | 0.1038 | 1 | 0.1038 | F (1, 16) = 4.001 | P=0.0627 |
| Diet Factor | 0.1041 | 1 | 0.1041 | F (1, 16) = 4.012 | P=0.0624 |
| Disease Factor | 1.129 | 1 | 1.129 | F (1, 16) = 43.50 | P<0.0001 |
| Residual | 0.4152 | 16 | 0.02595 | | |

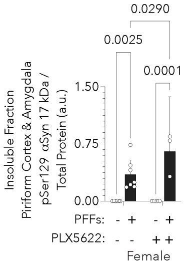


| ANOVA table | SS (Type III) | DF | MS | F (DFn, DFd) | P value |
|---|---|---|---|---|---|
| Interaction | 0.001076 | 1 | 0.001076 | F (1, 20) = 0.5472 | P=0.4681 |
| Diet Factor | 0.002065 | 1 | 0.002065 | F (1, 20) = 1.050 | P=0.3177 |
| Disease Factor | 0.0003476 | 1 | 0.0003476 | F (1, 20) = 0.1768 | P=0.6787 |
| Residual | 0.03932 | 20 | 0.001966 | | |

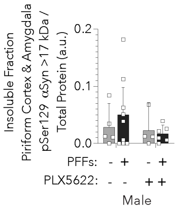


| ANOVA table | SS (Type III) | DF | MS | F (DFn, DFd) | P value |
|---|---|---|---|---|---|
| Interaction | 0.004153 | 1 | 0.004153 | F (1, 16) = 2.258 | P=0.1524 |
| Diet Factor | 0.01356 | 1 | 0.01356 | F (1, 16) = 7.375 | P=0.0153 |
| Disease Factor | 0.01913 | 1 | 0.01913 | F (1, 16) = 10.40 | P=0.0053 |
| Residual | 0.02942 | 16 | 0.001839 | | |

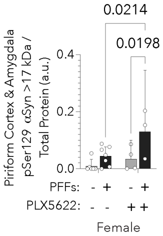


| ANOVA table | SS (Type III) | DF | MS | F (DFn, DFd) | P value |
|---|---|---|---|---|---|
| Interaction | 0.0002429 | 1 | 0.0002429 | F (1, 20) = 0.4631 | P=0.5040 |
| Diet Factor | 0.0002684 | 1 | 0.0002684 | F (1, 20) = 0.5117 | P=0.4827 |
| Disease Factor | 0.007855 | 1 | 0.007855 | F (1, 20) = 14.98 | P=0.0010 |
| Residual | 0.01049 | 20 | 0.0005245 | | |

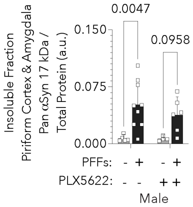


**E**

| ANOVA table | SS (Type III) | DF | MS | F (DFn, DFd) | P value |
|---|---|---|---|---|---|
| Interaction | 0.001537 | 1 | 0.001537 | F (1, 16) = 3.596 | P=0.0761 |
| Diet Factor | 0.001611 | 1 | 0.001611 | F (1, 16) = 3.770 | P=0.0700 |
| Disease Factor | 0.03076 | 1 | 0.03076 | F (1, 16) = 71.98 | P<0.0001 |
| Residual | 0.006837 | 16 | 0.0004273 | | |

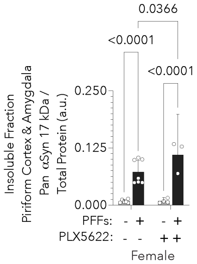


**F**

| ANOVA table | SS (Type III) | DF | MS | F (DFn, DFd) | P value |
|---|---|---|---|---|---|
| Sex | 11.89 | 1 | 11.89 | F (1, 36) = 5.577 | P=0.0237 |
| (Control Chow vs PLX Chow Withdrawal) | 0.008596 | 1 | 0.008596 | F (1, 36) = 0.004031 | P=0.9497 |
| (PBS vs PFFs) | 154.5 | 1 | 154.5 | F (1, 36) = 72.46 | P<0.0001 |
| Sex x (Control Chow vs PLX Chow Withdrawal) | 3.982 | 1 | 3.982 | F (1, 36) = 1.867 | P=0.1803 |
| Sex x (PBS vs PFFs) | 10.90 | 1 | 10.90 | F (1, 36) = 5.111 | P=0.0299 |
| (Control Chow vs PLX Chow Withdrawal) x (PBS vs PFFs) | 0.08069 | 1 | 0.08069 | F (1, 36) = 0.03783 | P=0.8469 |
| Sex x (Control Chow vs PLX Chow Withdrawal) x (PBS vs PFFs) | 3.989 | 1 | 3.989 | F (1, 36) = 1.871 | P=0.1799 |
| Residual | 76.77 | 36 | 2.133 | | |

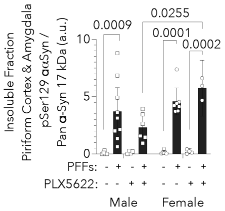


| ANOVA table | SS (Type III) | DF | MS | F (DFn, DFd) | P value |
|---|---|---|---|---|---|
| Sex | 0.005819 | 1 | 0.005819 | F (1, 36) = 12.09 | P=0.0013 |
| (Control Chow vs PLX Chow Withdrawal) | 0.0003540 | 1 | 0.0003540 | F (1, 36) = 0.7355 | P=0.3968 |
| (PBS vs PFFs) | 0.03594 | 1 | 0.03594 | F (1, 36) = 74.66 | P<0.0001 |
| Sex x (Control Chow vs PLX Chow Withdrawal) | 0.001662 | 1 | 0.001662 | F (1, 36) = 3.454 | P=0.0713 |
| Sex x (PBS vs PFFs) | 0.005010 | 1 | 0.005010 | F (1, 36) = 10.41 | P=0.0027 |
| (Control Chow vs PLX Chow Withdrawal) x (PBS vs PFFs) | 0.0003479 | 1 | 0.0003479 | F (1, 36) = 0.7229 | P=0.4008 |
| Sex x (Control Chow vs PLX Chow Withdrawal) x (PBS vs PFFs) | 0.001563 | 1 | 0.001563 | F (1, 36) = 3.248 | P=0.0799 |
| Residual | 0.01733 | 36 | 0.0004813 | | |

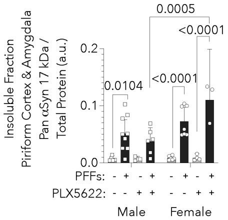


| ANOVA table | SS (Type III) | DF | MS | F (DFn, DFd) | P value |
|---|---|---|---|---|---|
| Sex | 0.2556 | 1 | 0.2556 | F (1, 36) = 7.894 | P=0.0080 |
| (Control Chow vs PLX Chow Withdrawal) | 0.01397 | 1 | 0.01397 | F (1, 36) = 0.4313 | P=0.5155 |
| (PBS vs PFFs) | 1.151 | 1 | 1.151 | F (1, 36) = 35.56 | P<0.0001 |
| Sex x (Control Chow vs PLX Chow Withdrawal) | 0.1302 | 1 | 0.1302 | F (1, 36) = 4.020 | P=0.0525 |
| Sex x (PBS vs PFFs) | 0.2541 | 1 | 0.2541 | F (1, 36) = 7.847 | P=0.0081 |
| (Control Chow vs PLX Chow Withdrawal) x (PBS vs PFFs) | 0.01373 | 1 | 0.01373 | F (1, 36) = 0.4240 | P=0.5191 |
| Sex x (Control Chow vs PLX Chow Withdrawal) x (PBS vs PFFs) | 0.1304 | 1 | 0.1304 | F (1, 36) = 4.029 | P=0.0523 |
| Residual | 1.166 | 36 | 0.03238 | | |

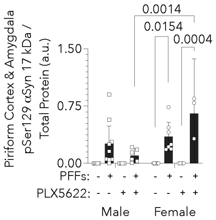


**Figure S10: Complete Sets of αSyn Immunoblots and ANOVA Tables for Main Figure 5 (Long-term Repopulation Stage)**. Eight-month-old CD1 mice were bilaterally infused in the OB/AON with 5 μg PFFs in 1 μL PBS or with 1 μL PBS. Five months later, mice were fed control or PLX5622 (1200 ppm) chow for 12 days and euthanized five months after drug withdrawal ($n$ = 11 PBS/control diet, 16 PFFs/control diet, 8 PBS/PLX5622, 11 PFF/PLX5622; males are squares and females are circles). See Methods for exclusion criteria. (**A-E**) Ultracentrifugation-based sequential extraction of insoluble αSyn in the piriform cortex and amygdala, followed by SDS-PAGE and immunoblotting for pSer129 αSyn (mAb EPY1536Y) and pan αSyn (Clone Syn1). The ~17 kDa band[2] and bands of higher molecular mass were measured separately, each as a fraction of the loading control (REVERT Total Protein). Data were analyzed by two-way ANOVA/Bonferroni and graphed as scatterplot bar graphs with means ± 95% confidence intervals. $p$ values ≤ 0.1000 are shown, and the alpha threshold for statistical significance equaled 0.0500.

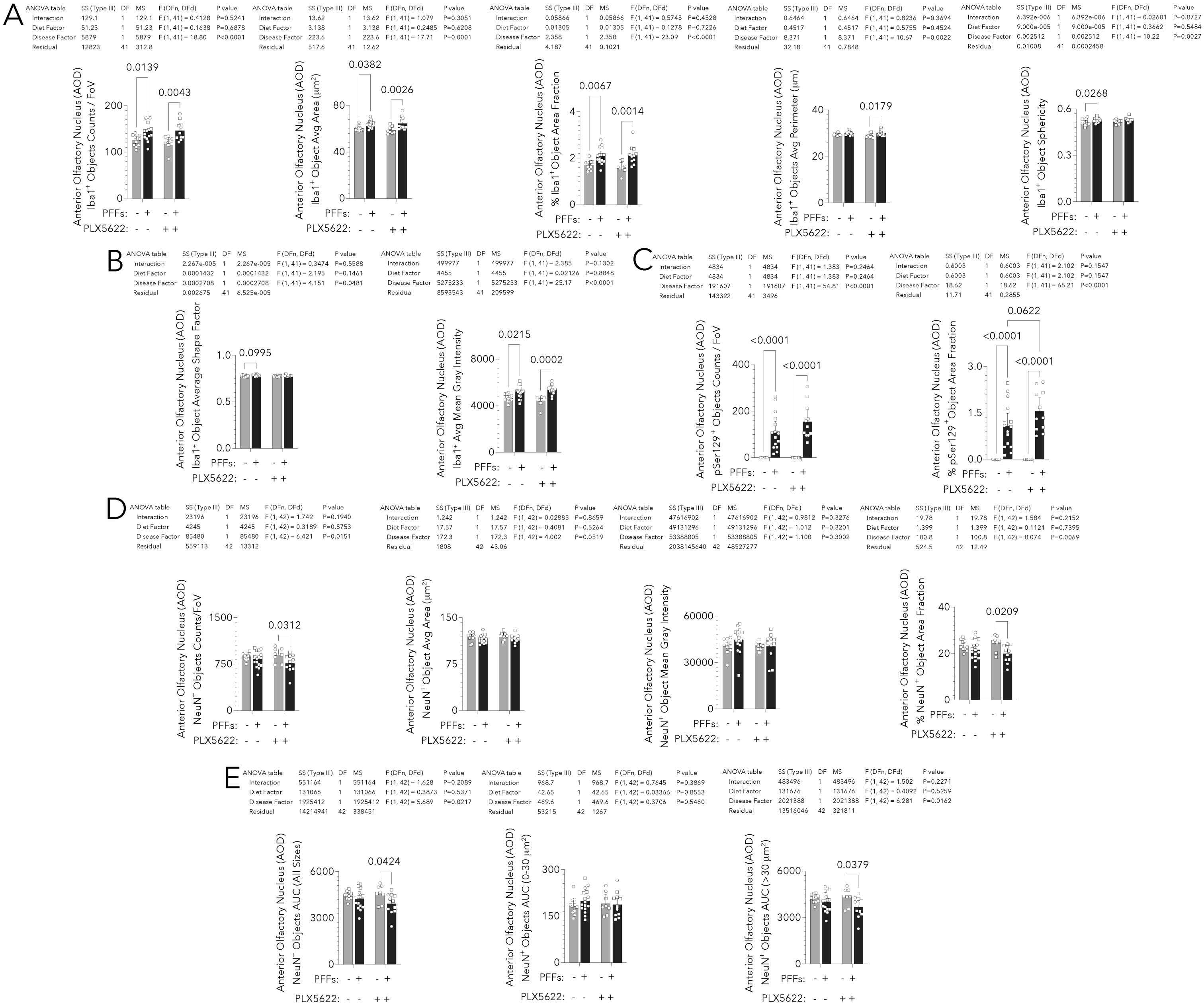


**A**

| ANOVA table | SS (Type III) | DF | MS | F (DFn, DFd) | P value |
|---|---|---|---|---|---|
| Interaction | 129.1 | 1 | 129.1 | F (1, 41) = 0.4128 | P=0.5241 |
| Diet Factor | 51.23 | 1 | 51.23 | F (1, 41) = 0.1638 | P=0.6878 |
| Disease Factor | 5879 | 1 | 5879 | F (1, 41) = 18.80 | P<0.0001 |
| Residual | 12823 | 41 | 312.8 | | |

| ANOVA table | SS (Type III) | DF | MS | F (DFn, DFd) | P value |
|---|---|---|---|---|---|
| Interaction | 13.62 | 1 | 13.62 | F (1, 41) = 1.079 | P=0.3051 |
| Diet Factor | 3.138 | 1 | 3.138 | F (1, 41) = 0.2485 | P=0.6208 |
| Disease Factor | 223.6 | 1 | 223.6 | F (1, 41) = 17.71 | P=0.0001 |
| Residual | 517.6 | 41 | 12.62 | | |

| ANOVA table | SS (Type III) | DF | MS | F (DFn, DFd) | P value |
|---|---|---|---|---|---|
| Interaction | 0.05866 | 1 | 0.05866 | F (1, 41) = 0.5745 | P=0.4528 |
| Diet Factor | 0.01305 | 1 | 0.01305 | F (1, 41) = 0.1278 | P=0.7226 |
| Disease Factor | 2.358 | 1 | 2.358 | F (1, 41) = 23.09 | P<0.0001 |
| Residual | 4.187 | 41 | 0.1021 | | |

| ANOVA table | SS (Type III) | DF | MS | F (DFn, DFd) | P value |
|---|---|---|---|---|---|
| Interaction | 0.6464 | 1 | 0.6464 | F (1, 41) = 0.8236 | P=0.3694 |
| Diet Factor | 0.4517 | 1 | 0.4517 | F (1, 41) = 0.5755 | P=0.4524 |
| Disease Factor | 8.371 | 1 | 8.371 | F (1, 41) = 10.67 | P=0.0022 |
| Residual | 32.18 | 41 | 0.7848 | | |

| ANOVA table | SS (Type III) | DF | MS | F (DFn, DFd) | P value |
|---|---|---|---|---|---|
| Interaction | 6.392e-006 | 1 | 6.392e-006 | F (1, 41) = 0.02601 | P=0.8727 |
| Diet Factor | 9.000e-005 | 1 | 9.000e-005 | F (1, 41) = 0.3662 | P=0.5484 |
| Disease Factor | 0.002512 | 1 | 0.002512 | F (1, 41) = 10.22 | P=0.0027 |
| Residual | 0.01008 | 41 | 0.0002458 | | |

**B**

| ANOVA table | SS (Type III) | DF | MS | F (DFn, DFd) | P value |
|---|---|---|---|---|---|
| Interaction | 2.267e-005 | 1 | 2.267e-005 | F (1, 41) = 0.3474 | P=0.5588 |
| Diet Factor | 0.0001432 | 1 | 0.0001432 | F (1, 41) = 2.195 | P=0.1461 |
| Disease Factor | 0.0002708 | 1 | 0.0002708 | F (1, 41) = 4.151 | P=0.0481 |
| Residual | 0.002675 | 41 | 6.525e-005 | | |

| ANOVA table | SS (Type III) | DF | MS | F (DFn, DFd) | P value |
|---|---|---|---|---|---|
| Interaction | 499977 | 1 | 499977 | F (1, 41) = 2.385 | P=0.1302 |
| Diet Factor | 4455 | 1 | 4455 | F (1, 41) = 0.02126 | P=0.8848 |
| Disease Factor | 5275233 | 1 | 5275233 | F (1, 41) = 25.17 | P<0.0001 |
| Residual | 8593543 | 41 | 209599 | | |

**C**

| ANOVA table | SS (Type III) | DF | MS | F (DFn, DFd) | P value |
|---|---|---|---|---|---|
| Interaction | 4834 | 1 | 4834 | F (1, 41) = 1.383 | P=0.2464 |
| Diet Factor | 4834 | 1 | 4834 | F (1, 41) = 1.383 | P=0.2464 |
| Disease Factor | 191607 | 1 | 191607 | F (1, 41) = 54.81 | P<0.0001 |
| Residual | 143322 | 41 | 3496 | | |

| ANOVA table | SS (Type III) | DF | MS | F (DFn, DFd) | P value |
|---|---|---|---|---|---|
| Interaction | 0.6003 | 1 | 0.6003 | F (1, 41) = 2.102 | P=0.1547 |
| Diet Factor | 0.6003 | 1 | 0.6003 | F (1, 41) = 2.102 | P=0.1547 |
| Disease Factor | 18.62 | 1 | 18.62 | F (1, 41) = 65.21 | P<0.0001 |
| Residual | 11.71 | 41 | 0.2855 | | |

**D**

| ANOVA table | SS (Type III) | DF | MS | F (DFn, DFd) | P value |
|---|---|---|---|---|---|
| Interaction | 23196 | 1 | 23196 | F (1, 42) = 1.742 | P=0.1940 |
| Diet Factor | 4245 | 1 | 4245 | F (1, 42) = 0.3189 | P=0.5753 |
| Disease Factor | 85480 | 1 | 85480 | F (1, 42) = 6.421 | P=0.0151 |
| Residual | 559113 | 42 | 13312 | | |

| ANOVA table | SS (Type III) | DF | MS | F (DFn, DFd) | P value |
|---|---|---|---|---|---|
| Interaction | 1.242 | 1 | 1.242 | F (1, 42) = 0.02885 | P=0.8659 |
| Diet Factor | 17.57 | 1 | 17.57 | F (1, 42) = 0.4081 | P=0.5264 |
| Disease Factor | 172.3 | 1 | 172.3 | F (1, 42) = 4.002 | P=0.0519 |
| Residual | 1808 | 42 | 43.06 | | |

| ANOVA table | SS (Type III) | DF | MS | F (DFn, DFd) | P value |
|---|---|---|---|---|---|
| Interaction | 47616902 | 1 | 47616902 | F (1, 42) = 0.9812 | P=0.3276 |
| Diet Factor | 49131296 | 1 | 49131296 | F (1, 42) = 1.012 | P=0.3201 |
| Disease Factor | 53388805 | 1 | 53388805 | F (1, 42) = 1.100 | P=0.3002 |
| Residual | 2038145640 | 42 | 48527277 | | |

| ANOVA table | SS (Type III) | DF | MS | F (DFn, DFd) | P value |
|---|---|---|---|---|---|
| Interaction | 19.78 | 1 | 19.78 | F (1, 42) = 1.584 | P=0.2152 |
| Diet Factor | 1.399 | 1 | 1.399 | F (1, 42) = 0.1121 | P=0.7395 |
| Disease Factor | 100.8 | 1 | 100.8 | F (1, 42) = 8.074 | P=0.0069 |
| Residual | 524.5 | 42 | 12.49 | | |

**E**

| ANOVA table | SS (Type III) | DF | MS | F (DFn, DFd) | P value |
|---|---|---|---|---|---|
| Interaction | 551164 | 1 | 551164 | F (1, 42) = 1.628 | P=0.2089 |
| Diet Factor | 131066 | 1 | 131066 | F (1, 42) = 0.3873 | P=0.5371 |
| Disease Factor | 1925412 | 1 | 1925412 | F (1, 42) = 5.689 | P=0.0217 |
| Residual | 14214941 | 42 | 338451 | | |

| ANOVA table | SS (Type III) | DF | MS | F (DFn, DFd) | P value |
|---|---|---|---|---|---|
| Interaction | 968.7 | 1 | 968.7 | F (1, 42) = 0.7645 | P=0.3869 |
| Diet Factor | 42.65 | 1 | 42.65 | F (1, 42) = 0.03366 | P=0.8553 |
| Disease Factor | 469.6 | 1 | 469.6 | F (1, 42) = 0.3706 | P=0.5460 |
| Residual | 53215 | 42 | 1267 | | |

| ANOVA table | SS (Type III) | DF | MS | F (DFn, DFd) | P value |
|---|---|---|---|---|---|
| Interaction | 483496 | 1 | 483496 | F (1, 42) = 1.502 | P=0.2271 |
| Diet Factor | 131676 | 1 | 131676 | F (1, 42) = 0.4092 | P=0.5259 |
| Disease Factor | 2021388 | 1 | 2021388 | F (1, 42) = 6.281 | P=0.0162 |
| Residual | 13516046 | 42 | 321811 | | |

**Figure S11: Myeloid Cell and Neuronal Histologic Measures, and ANOVA Tables for Main Figures 5 and 6 (Long-term Repopulation Stage)**. Eight-month-old CD1 mice were bilaterally infused in the OB/AON with 5 μg PFFs in 1 μL PBS or with 1 μL PBS. Five months later, mice were fed control or PLX5622 (1200 ppm) chow for 12 days and euthanized five months after drug withdrawal ($n$ = 11 PBS/control diet, 16 PFF/control diet, 8 PBS/PLX5622, 11 PFF/PLX5622; males are squares and females are circles). See Methods for exclusion criteria. Sagittal brain sections were then stained for phosphorylated αSyn (pSer129; mAb EPY1536Y), microglia (Iba1), neuronal nuclei (NeuN), and all nuclei (Hoechst). Images captured at the same camera and software settings on an Olympus IX83 microscope were subjected to Deep Learning (cellSens Dimension; Olympus/Evident) to measure counts and morphological parameters in the dorsal subdivisions of the anterior olfactory nucleus (AOD). (**A-B**) Iba1+ object counts per field of view (FoV) and average area, % area fraction, average perimeter, sphericity, shape factor, and mean gray intensity. (**C**) pSer129+ object counts per field of view and % area fraction. (**D**) NeuN+ object counts per field of view, average area, mean gray intensity, and % area fraction. (**E**) Areas under the curve (AUC) calculated from frequency distribution curves shown in **Figure 6H**. NeuN+ object AUC calculated for smaller-sized NeuN+ objects (0-30 μm$^2$) and larger-sized NeuN+ objects (>30 μm$^2$). Data were analyzed by two-way ANOVA/Bonferroni and graphed as scatterplot bar graphs with means ± 95% confidence intervals. $p$ values ≤ 0.1000 are shown, and the alpha threshold for statistical significance equaled 0.0500.

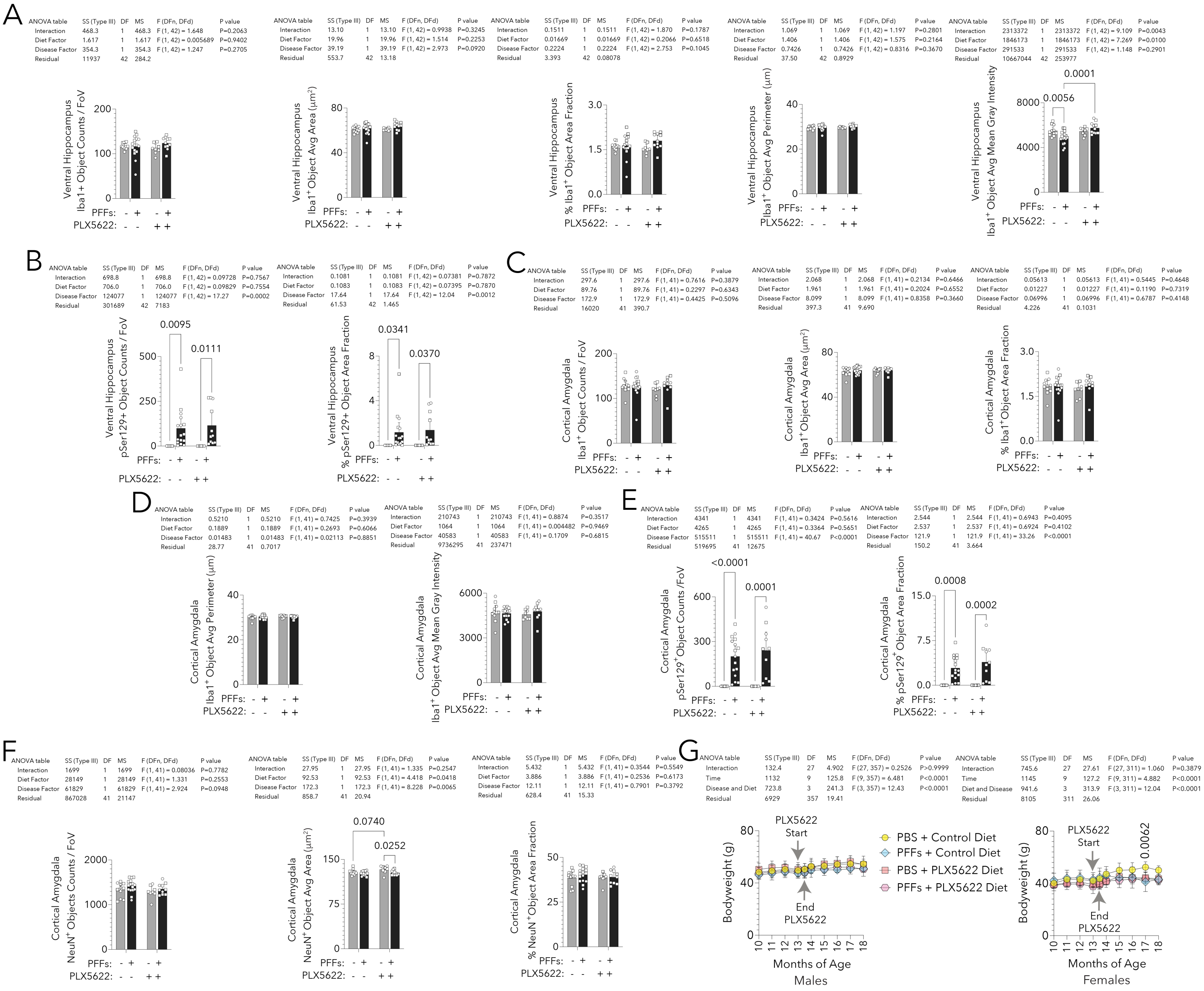


**A**

| ANOVA table | SS (Type III) | DF | MS | F (DFn, DFd) | P value |
| --- | --- | --- | --- | --- | --- |
| Interaction | 468.3 | 1 | 468.3 | F (1, 42) = 1.648 | P=0.2063 |
| Diet Factor | 1.617 | 1 | 1.617 | F (1, 42) = 0.005689 | P=0.9402 |
| Disease Factor | 354.3 | 1 | 354.3 | F (1, 42) = 1.247 | P=0.2705 |
| Residual | 11937 | 42 | 284.2 | | |

| ANOVA table | SS (Type III) | DF | MS | F (DFn, DFd) | P value |
| --- | --- | --- | --- | --- | --- |
| Interaction | 13.10 | 1 | 13.10 | F (1, 42) = 0.9938 | P=0.3245 |
| Diet Factor | 19.96 | 1 | 19.96 | F (1, 42) = 1.514 | P=0.2253 |
| Disease Factor | 39.19 | 1 | 39.19 | F (1, 42) = 2.973 | P=0.0920 |
| Residual | 553.7 | 42 | 13.18 | | |

| ANOVA table | SS (Type III) | DF | MS | F (DFn, DFd) | P value |
| --- | --- | --- | --- | --- | --- |
| Interaction | 0.1511 | 1 | 0.1511 | F (1, 42) = 1.870 | P=0.1787 |
| Diet Factor | 0.01669 | 1 | 0.01669 | F (1, 42) = 0.2066 | P=0.6518 |
| Disease Factor | 0.2224 | 1 | 0.2224 | F (1, 42) = 2.753 | P=0.1045 |
| Residual | 3.393 | 42 | 0.08078 | | |

| ANOVA table | SS (Type III) | DF | MS | F (DFn, DFd) | P value |
| --- | --- | --- | --- | --- | --- |
| Interaction | 1.069 | 1 | 1.069 | F (1, 42) = 1.197 | P=0.2801 |
| Diet Factor | 1.406 | 1 | 1.406 | F (1, 42) = 1.575 | P=0.2164 |
| Disease Factor | 0.7426 | 1 | 0.7426 | F (1, 42) = 0.8316 | P=0.3670 |
| Residual | 37.50 | 42 | 0.8929 | | |

| ANOVA table | SS (Type III) | DF | MS | F (DFn, DFd) | P value |
| --- | --- | --- | --- | --- | --- |
| Interaction | 2313372 | 1 | 2313372 | F (1, 42) = 9.109 | P=0.0043 |
| Diet Factor | 1846173 | 1 | 1846173 | F (1, 42) = 7.269 | P=0.0100 |
| Disease Factor | 291533 | 1 | 291533 | F (1, 42) = 1.148 | P=0.2901 |
| Residual | 10667044 | 42 | 253977 | | |

**B**

| ANOVA table | SS (Type III) | DF | MS | F (DFn, DFd) | P value |
| --- | --- | --- | --- | --- | --- |
| Interaction | 698.8 | 1 | 698.8 | F (1, 42) = 0.09728 | P=0.7567 |
| Diet Factor | 706.0 | 1 | 706.0 | F (1, 42) = 0.09829 | P=0.7554 |
| Disease Factor | 124077 | 1 | 124077 | F (1, 42) = 17.27 | P=0.0002 |
| Residual | 301689 | 42 | 7183 | | |

| ANOVA table | SS (Type III) | DF | MS | F (DFn, DFd) | P value |
| --- | --- | --- | --- | --- | --- |
| Interaction | 0.1081 | 1 | 0.1081 | F (1, 42) = 0.07381 | P=0.7872 |
| Diet Factor | 0.1083 | 1 | 0.1083 | F (1, 42) = 0.07395 | P=0.7870 |
| Disease Factor | 17.64 | 1 | 17.64 | F (1, 42) = 12.04 | P=0.0012 |
| Residual | 61.53 | 42 | 1.465 | | |

**C**

| ANOVA table | SS (Type III) | DF | MS | F (DFn, DFd) | P value |
| --- | --- | --- | --- | --- | --- |
| Interaction | 297.6 | 1 | 297.6 | F (1, 41) = 0.7616 | P=0.3879 |
| Diet Factor | 89.76 | 1 | 89.76 | F (1, 41) = 0.2297 | P=0.6343 |
| Disease Factor | 172.9 | 1 | 172.9 | F (1, 41) = 0.4425 | P=0.5096 |
| Residual | 16020 | 41 | 390.7 | | |

| ANOVA table | SS (Type III) | DF | MS | F (DFn, DFd) | P value |
| --- | --- | --- | --- | --- | --- |
| Interaction | 2.068 | 1 | 2.068 | F (1, 41) = 0.2134 | P=0.6466 |
| Diet Factor | 1.961 | 1 | 1.961 | F (1, 41) = 0.2024 | P=0.6552 |
| Disease Factor | 8.099 | 1 | 8.099 | F (1, 41) = 0.8358 | P=0.3660 |
| Residual | 397.3 | 41 | 9.690 | | |

| ANOVA table | SS (Type III) | DF | MS | F (DFn, DFd) | P value |
| --- | --- | --- | --- | --- | --- |
| Interaction | 0.05613 | 1 | 0.05613 | F (1, 41) = 0.5445 | P=0.4648 |
| Diet Factor | 0.01227 | 1 | 0.01227 | F (1, 41) = 0.1190 | P=0.7319 |
| Disease Factor | 0.06996 | 1 | 0.06996 | F (1, 41) = 0.6787 | P=0.4148 |
| Residual | 4.226 | 41 | 0.1031 | | |

**D**

| ANOVA table | SS (Type III) | DF | MS | F (DFn, DFd) | P value |
| --- | --- | --- | --- | --- | --- |
| Interaction | 0.5210 | 1 | 0.5210 | F (1, 41) = 0.7425 | P=0.3939 |
| Diet Factor | 0.1889 | 1 | 0.1889 | F (1, 41) = 0.2693 | P=0.6066 |
| Disease Factor | 0.01483 | 1 | 0.01483 | F (1, 41) = 0.02113 | P=0.8851 |
| Residual | 28.77 | 41 | 0.7017 | | |

| ANOVA table | SS (Type III) | DF | MS | F (DFn, DFd) | P value |
| --- | --- | --- | --- | --- | --- |
| Interaction | 210743 | 1 | 210743 | F (1, 41) = 0.8874 | P=0.3517 |
| Diet Factor | 1064 | 1 | 1064 | F (1, 41) = 0.004482 | P=0.9469 |
| Disease Factor | 40583 | 1 | 40583 | F (1, 41) = 0.1709 | P=0.6815 |
| Residual | 9736295 | 41 | 237471 | | |

**E**

| ANOVA table | SS (Type III) | DF | MS | F (DFn, DFd) | P value |
| --- | --- | --- | --- | --- | --- |
| Interaction | 4341 | 1 | 4341 | F (1, 41) = 0.3424 | P=0.5616 |
| Diet Factor | 4265 | 1 | 4265 | F (1, 41) = 0.3364 | P=0.5651 |
| Disease Factor | 515511 | 1 | 515511 | F (1, 41) = 40.67 | P<0.0001 |
| Residual | 519695 | 41 | 12675 | | |

| ANOVA table | SS (Type III) | DF | MS | F (DFn, DFd) | P value |
| --- | --- | --- | --- | --- | --- |
| Interaction | 2.544 | 1 | 2.544 | F (1, 41) = 0.6943 | P=0.4095 |
| Diet Factor | 2.537 | 1 | 2.537 | F (1, 41) = 0.6924 | P=0.4102 |
| Disease Factor | 121.9 | 1 | 121.9 | F (1, 41) = 33.26 | P<0.0001 |
| Residual | 150.2 | 41 | 3.664 | | |

**F**

| ANOVA table | SS (Type III) | DF | MS | F (DFn, DFd) | P value |
| --- | --- | --- | --- | --- | --- |
| Interaction | 1699 | 1 | 1699 | F (1, 41) = 0.08036 | P=0.7782 |
| Diet Factor | 28149 | 1 | 28149 | F (1, 41) = 1.331 | P=0.2553 |
| Disease Factor | 61829 | 1 | 61829 | F (1, 41) = 2.924 | P=0.0948 |
| Residual | 867028 | 41 | 21147 | | |

| ANOVA table | SS (Type III) | DF | MS | F (DFn, DFd) | P value |
| --- | --- | --- | --- | --- | --- |
| Interaction | 27.95 | 1 | 27.95 | F (1, 41) = 1.335 | P=0.2547 |
| Diet Factor | 92.53 | 1 | 92.53 | F (1, 41) = 4.418 | P=0.0418 |
| Disease Factor | 172.3 | 1 | 172.3 | F (1, 41) = 8.228 | P=0.0065 |
| Residual | 858.7 | 41 | 20.94 | | |

| ANOVA table | SS (Type III) | DF | MS | F (DFn, DFd) | P value |
| --- | --- | --- | --- | --- | --- |
| Interaction | 5.432 | 1 | 5.432 | F (1, 41) = 0.3544 | P=0.5549 |
| Diet Factor | 3.886 | 1 | 3.886 | F (1, 41) = 0.2536 | P=0.6173 |
| Disease Factor | 12.11 | 1 | 12.11 | F (1, 41) = 0.7901 | P=0.3792 |
| Residual | 628.4 | 41 | 15.33 | | |

**G**

| ANOVA table | SS (Type III) | DF | MS | F (DFn, DFd) | P value |
| --- | --- | --- | --- | --- | --- |
| Interaction | 132.4 | 27 | 4.902 | F (27, 357) = 0.2526 | P>0.9999 |
| Time | 1132 | 9 | 125.8 | F (9, 357) = 6.481 | P<0.0001 |
| Disease and Diet | 723.8 | 3 | 241.3 | F (3, 357) = 12.43 | P<0.0001 |
| Residual | 6929 | 357 | 19.41 | | |

| ANOVA table | SS (Type III) | DF | MS | F (DFn, DFd) | P value |
| --- | --- | --- | --- | --- | --- |
| Interaction | 745.6 | 27 | 27.61 | F (27, 311) = 1.060 | P=0.3879 |
| Time | 1145 | 9 | 127.2 | F (9, 311) = 4.882 | P<0.0001 |
| Diet and Disease | 941.6 | 3 | 313.9 | F (3, 311) = 12.04 | P<0.0001 |
| Residual | 8105 | 311 | 26.06 | | |

**Figure S12: Hippocampal and Amygdalar Histologic Measures, Bodyweights, and ANOVA Tables for Main Figures 5 and 6 (Long-term Repopulation Stage)**. Eight-month-old CD1 mice were bilaterally infused in the OB/AON with 5 μg PFFs in 1 μL PBS or with 1 μL PBS. Five months later, mice were fed control or PLX5622 (1200 ppm) chow for 12 days and euthanized five months after withdrawal of the diet ($n$ = 11 PBS/control diet, 16 PFF/control diet, 8 PBS/PLX5622, 11 PFF/PLX5622 mice; males are squares and females are circles). See Methods for exclusion criteria. Sagittal brain sections were stained for phosphorylated αSyn (pSer129; mAb EPY1536Y), microglia (Iba1), neuronal nuclei (NeuN), and all nuclei (Hoechst). Images captured at the same camera and software settings on an Olympus IX83 microscope were subjected to Deep Learning (cellSens Dimension; Olympus/Evident) to measure counts and morphological parameters in ventral hippocampi and cortical amygdalae. (**A**) Iba1+ object counts per field of view (FoV), average area, % area fraction, average perimeter, and mean gray intensity in the ventral hippocampus. (**B**) pSer129+ object counts per field of view and % area fraction in the ventral hippocampus. (**C-D**) Iba1+ object counts per field of view, average area, % area fraction, average perimeter, and mean gray intensity in the cortical amygdala. (**E**) pSer129+ object counts per field of view and % area fraction in the cortical amygdala. (**F**) NeuN+ object counts per field of view, average area, and % area fraction. (**G**) Bodyweight changes of all mice across the three cohorts. Data were analyzed by two-way ANOVA/Bonferroni and graphed as scatterplot bar graphs with means ± 95% confidence intervals. $p$ values ≤ 0.1000 are shown, and the alpha threshold for statistical significance equaled 0.0500.

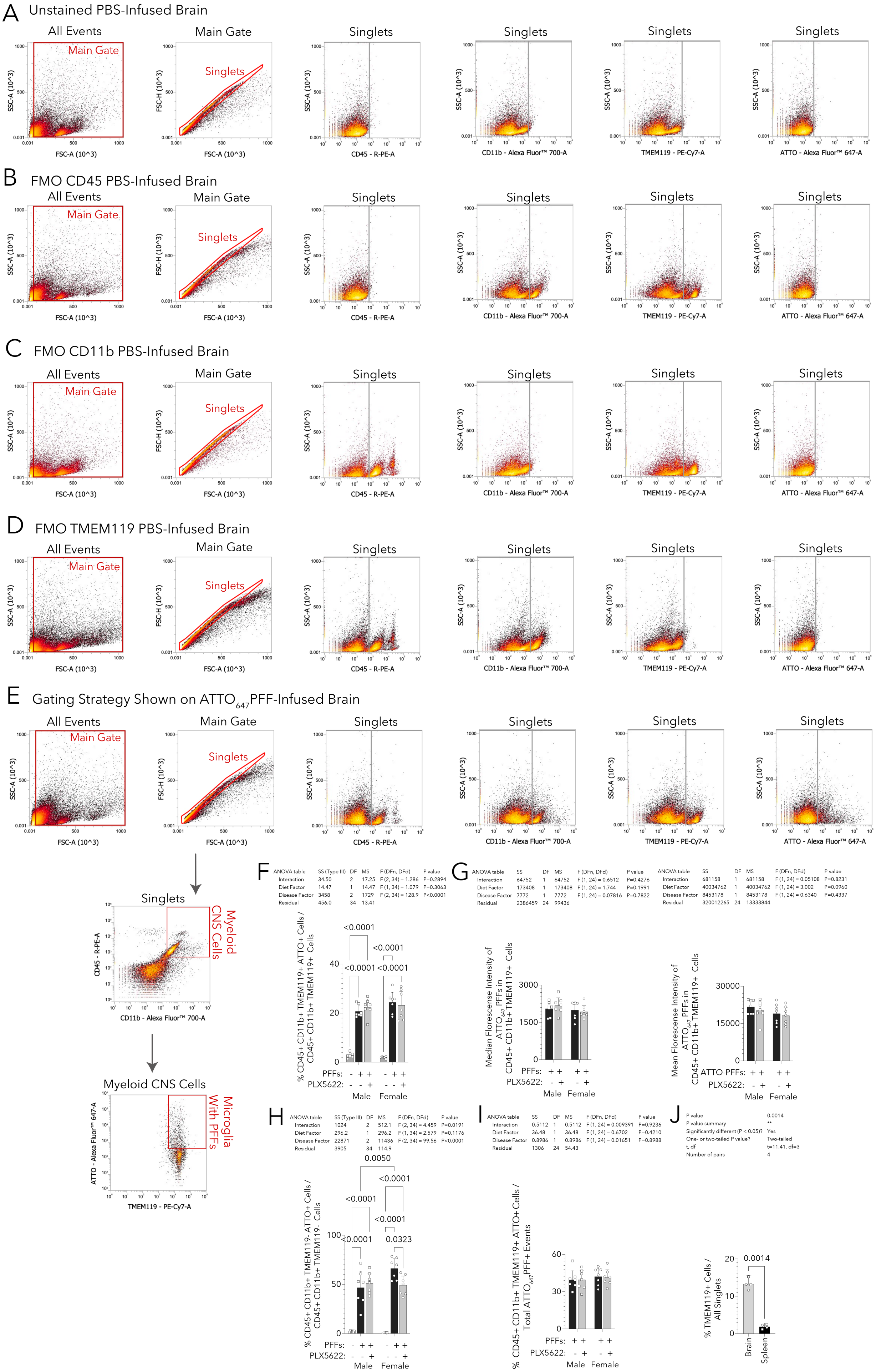



**F**

| ANOVA table | SS (Type III) | DF | MS | F (DFn, DFd) | P value |
|---|---|---|---|---|---|
| Interaction | 34.50 | 2 | 17.25 | F (2, 34) = 1.286 | P=0.2894 |
| Diet Factor | 14.47 | 1 | 14.47 | F (1, 34) = 1.079 | P=0.3063 |
| Disease Factor | 3458 | 2 | 1729 | F (2, 34) = 128.9 | P<0.0001 |
| Residual | 456.0 | 34 | 13.41 | | |



**G**

| ANOVA table | SS | DF | MS | F (DFn, DFd) | P value |
|---|---|---|---|---|---|
| Interaction | 64752 | 1 | 64752 | F (1, 24) = 0.6512 | P=0.4276 |
| Diet Factor | 173408 | 1 | 173408 | F (1, 24) = 1.744 | P=0.1991 |
| Disease Factor | 7772 | 1 | 7772 | F (1, 24) = 0.07816 | P=0.7822 |
| Residual | 2386459 | 24 | 99436 | | |



| ANOVA table | SS | DF | MS | F (DFn, DFd) | P value |
|---|---|---|---|---|---|
| Interaction | 681158 | 1 | 681158 | F (1, 24) = 0.05108 | P=0.8231 |
| Diet Factor | 40034762 | 1 | 40034762 | F (1, 24) = 3.002 | P=0.0960 |
| Disease Factor | 8453178 | 1 | 8453178 | F (1, 24) = 0.6340 | P=0.4337 |
| Residual | 320012265 | 24 | 13333844 | | |



**H**

| ANOVA table | SS (Type III) | DF | MS | F (DFn, DFd) | P value |
|---|---|---|---|---|---|
| Interaction | 1024 | 2 | 512.1 | F (2, 34) = 4.459 | P=0.0191 |
| Diet Factor | 296.2 | 1 | 296.2 | F (1, 34) = 2.579 | P=0.1176 |
| Disease Factor | 22871 | 2 | 11436 | F (2, 34) = 99.56 | P<0.0001 |
| Residual | 3905 | 34 | 114.9 | | |



**I**

| ANOVA table | SS | DF | MS | F (DFn, DFd) | P value |
|---|---|---|---|---|---|
| Interaction | 0.5112 | 1 | 0.5112 | F (1, 24) = 0.009391 | P=0.9236 |
| Diet Factor | 36.48 | 1 | 36.48 | F (1, 24) = 0.6702 | P=0.4210 |
| Disease Factor | 0.8986 | 1 | 0.8986 | F (1, 24) = 0.01651 | P=0.8988 |
| Residual | 1306 | 24 | 54.43 | | |



**J**

| | |
|---|---|
| P value | 0.0014 |
| P value summary | ** |
| Significantly different (P < 0.05)? | Yes |
| One- or two-tailed P value? | Two-tailed |
| t, df | t=11.41, df=3 |
| Number of pairs | 4 |

**Figure S13: Flow Cytometry Gating Strategy and ANOVA Tables for Main Figure 8 (Acute Repopulation Stage)**. Four-month-old CD1 mice were fed control or PLX5622 (1200 ppm) chow for 12 days and bilaterally infused in the OB/AON with two infusions of 0.53 μg (1 μL) $ATTO_{647}$ PFFs or 1 μL PBS, six weeks after dietary withdrawal. Twenty-four hours later, brain tissues without cerebella were subjected to flow cytometry, to detect microglial engulfment of ATTO-PFFs (total sex-balanced $n = 40$, PBS/control diet $n =12$, ATTO-PFF/control diet $n = 14$, and ATTO-PFF/PLX5622 $n = 14$; males are squares and females are circles). See Methods for exclusion criteria. (**A-D**) Debris with the lowest forward-scatter (FSC) and side-scatter (SSC) were excluded using the main gate, and singlets were graphed on an SSC-FSC density plot. Unstained brain tissue controls and fluorescence-minus-one (FMO) controls. (**E**) Gating strategies to distinguish microglial cells engulfing ATTO-PFFs. (**F**) Quantification of CD45+CD11b+TMEM119+ (triple-positive) microglial cells housing ATTO+ signal, as a % of total CD45+CD11b+TMEM119+ (triple-positive) microglial cell counts; (**G**) ATTO+ median and mean fluorescence intensity in CD45+CD11b+TMEM119+ (triple-positive) microglial cells. (**H**) CD45+CD11b+TMEM119- macrophage cells with ATTO+ signal, as a fraction of total CD45+CD11b+TMEM119- macrophage cell counts. (**I**) CD45+CD11b+TMEM119+ (triple-positive) microglial cells with ATTO+ signal, as a % of total ATTO+ cell counts. (**J**) Number of TMEM119+ cells as % of singlets in the brain versus spleen. Data were analyzed by two-way ANOVA/Bonferroni and graphed as scatterplot bar graphs with means ± 95% confidence intervals, with exception of **J**, which was analyzed by a two-tailed, unpaired *t* test. $p$ values ≤ 0.1000 are shown, and the alpha threshold for statistical significance equaled 0.0500.

**A**

| ANOVA table | SS | DF | MS | F (DFn, DFd) | P value |
|---|---|---|---|---|---|
| Interaction | 58624 | 1 | 58624 | F (1, 20) = 2.461 | P=0.1324 |
| Diet Factor | 321119 | 1 | 321119 | F (1, 20) = 13.48 | P=0.0015 |
| Disease Factor | 588796 | 1 | 588796 | F (1, 20) = 24.72 | P<0.0001 |
| Residual | 476343 | 20 | 23817 | | |

| ANOVA table | SS | DF | MS | F (DFn, DFd) | P value |
|---|---|---|---|---|---|
| Interaction | 0.1598 | 1 | 0.1598 | F (1, 20) = 0.1143 | P=0.7388 |
| Diet Factor | 13.31 | 1 | 13.31 | F (1, 20) = 9.523 | P=0.0058 |
| Disease Factor | 25.44 | 1 | 25.44 | F (1, 20) = 18.20 | P=0.0004 |
| Residual | 27.96 | 20 | 1.398 | | |

| ANOVA table | SS | DF | MS | F (DFn, DFd) | P value |
|---|---|---|---|---|---|
| Interaction | 0.07407 | 1 | 0.07407 | F (1, 20) = 0.1787 | P=0.6770 |
| Diet Factor | 1.993 | 1 | 1.993 | F (1, 20) = 4.810 | P=0.0403 |
| Disease Factor | 4.307 | 1 | 4.307 | F (1, 20) = 10.39 | P=0.0043 |
| Residual | 8.289 | 20 | 0.4144 | | |

| ANOVA table | SS | DF | MS | F (DFn, DFd) | P value |
|---|---|---|---|---|---|
| Interaction | 9464 | 1 | 9464 | F (1, 20) = 3.362 | P=0.0816 |
| Diet Factor | 32640 | 1 | 32640 | F (1, 20) = 11.60 | P=0.0028 |
| Disease Factor | 85038 | 1 | 85038 | F (1, 20) = 30.21 | P<0.0001 |
| Residual | 56294 | 20 | 2815 | | |

| ANOVA table | SS | DF | MS | F (DFn, DFd) | P value |
|---|---|---|---|---|---|
| Interaction | 0.6339 | 1 | 0.6339 | F (1, 20) = 0.6293 | P=0.4369 |
| Diet Factor | 13.15 | 1 | 13.15 | F (1, 20) = 13.05 | P=0.0017 |
| Disease Factor | 15.58 | 1 | 15.58 | F (1, 20) = 15.47 | P=0.0008 |
| Residual | 20.15 | 20 | 1.007 | | |

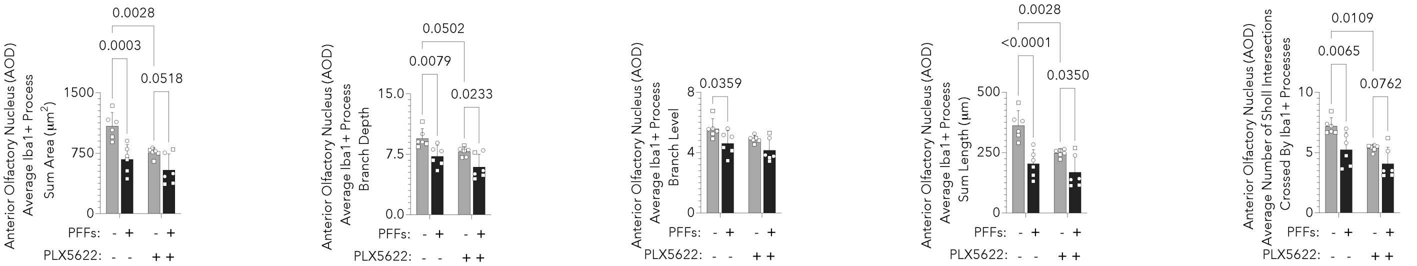


**B**

| ANOVA table | SS | DF | MS | F (DFn, DFd) | P value |
|---|---|---|---|---|---|
| Interaction | 2000 | 1 | 2000 | F (1, 20) = 1.439 | P=0.2444 |
| Diet Factor | 21282 | 1 | 21282 | F (1, 20) = 15.31 | P=0.0009 |
| Disease Factor | 24727 | 1 | 24727 | F (1, 20) = 17.79 | P=0.0004 |
| Residual | 27804 | 20 | 1390 | | |

| ANOVA table | SS | DF | MS | F (DFn, DFd) | P value |
|---|---|---|---|---|---|
| Interaction | 0.001494 | 1 | 0.001494 | F (1, 20) = 0.002437 | P=0.9611 |
| Diet Factor | 3.306 | 1 | 3.306 | F (1, 20) = 5.394 | P=0.0309 |
| Disease Factor | 7.036 | 1 | 7.036 | F (1, 20) = 11.48 | P=0.0029 |
| Residual | 12.26 | 20 | 0.6129 | | |

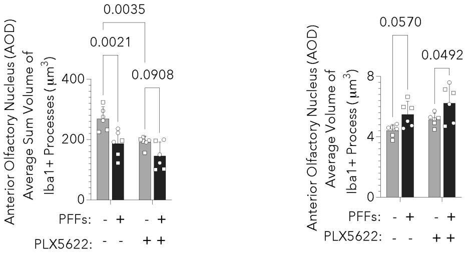


**C**

| ANOVA table | SS | DF | MS | F (DFn, DFd) | P value |
|---|---|---|---|---|---|
| Interaction | 1406977 | 1 | 1406977 | F (1, 572) = 18.44 | P<0.0001 |
| Diet Factor | 7706848 | 1 | 7706848 | F (1, 572) = 101.0 | P<0.0001 |
| Disease Factor | 14131099 | 1 | 14131099 | F (1, 572) = 185.2 | P<0.0001 |
| Residual | 43637058 | 572 | 76289 | | |

| ANOVA table | SS | DF | MS | F (DFn, DFd) | P value |
|---|---|---|---|---|---|
| Interaction | 3.835 | 1 | 3.835 | F (1, 572) = 0.6031 | P=0.4377 |
| Diet Factor | 319.5 | 1 | 319.5 | F (1, 572) = 50.25 | P<0.0001 |
| Disease Factor | 610.5 | 1 | 610.5 | F (1, 572) = 96.01 | P<0.0001 |
| Residual | 3637 | 572 | 6.359 | | |

| ANOVA table | SS | DF | MS | F (DFn, DFd) | P value |
|---|---|---|---|---|---|
| Interaction | 1.778 | 1 | 1.778 | F (1, 572) = 0.8045 | P=0.3701 |
| Diet Factor | 47.84 | 1 | 47.84 | F (1, 572) = 21.65 | P<0.0001 |
| Disease Factor | 103.4 | 1 | 103.4 | F (1, 572) = 46.77 | P<0.0001 |
| Residual | 1264 | 572 | 2.210 | | |

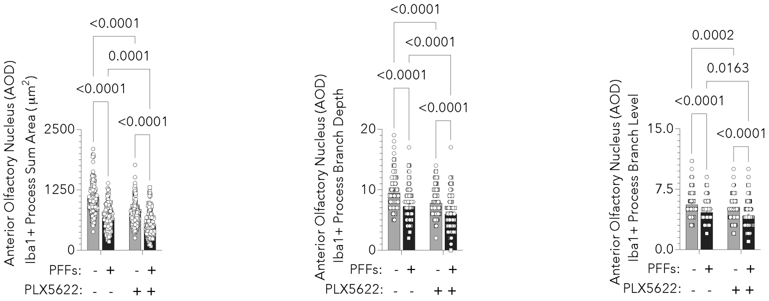


**D**

| ANOVA table | SS | DF | MS | F (DFn, DFd) | P value |
|---|---|---|---|---|---|
| Interaction | 227130 | 1 | 227130 | F (1, 572) = 24.18 | P<0.0001 |
| Diet Factor | 783367 | 1 | 783367 | F (1, 572) = 83.38 | P<0.0001 |
| Disease Factor | 2040922 | 1 | 2040922 | F (1, 572) = 217.2 | P<0.0001 |
| Residual | 5373818 | 572 | 9395 | | |

| ANOVA table | SS | DF | MS | F (DFn, DFd) | P value |
|---|---|---|---|---|---|
| Interaction | 15.21 | 1 | 15.21 | F (1, 572) = 5.543 | P=0.0189 |
| Diet Factor | 315.6 | 1 | 315.6 | F (1, 572) = 115.0 | P<0.0001 |
| Disease Factor | 374.0 | 1 | 374.0 | F (1, 572) = 136.3 | P<0.0001 |
| Residual | 1570 | 572 | 2.744 | | |

| ANOVA table | SS | DF | MS | F (DFn, DFd) | P value |
|---|---|---|---|---|---|
| Interaction | 48004 | 1 | 48004 | F (1, 572) = 10.25 | P=0.0014 |
| Diet Factor | 510778 | 1 | 510778 | F (1, 572) = 109.1 | P<0.0001 |
| Disease Factor | 593445 | 1 | 593445 | F (1, 572) = 126.7 | P<0.0001 |
| Residual | 2679089 | 572 | 4684 | | |

| ANOVA table | SS | DF | MS | F (DFn, DFd) | P value |
|---|---|---|---|---|---|
| Interaction | 0.09011 | 1 | 0.09011 | F (1, 572) = 0.02744 | P=0.8685 |
| Diet Factor | 81.33 | 1 | 81.33 | F (1, 572) = 24.76 | P<0.0001 |
| Disease Factor | 171.7 | 1 | 171.7 | F (1, 572) = 52.29 | P<0.0001 |
| Residual | 1879 | 572 | 3.284 | | |

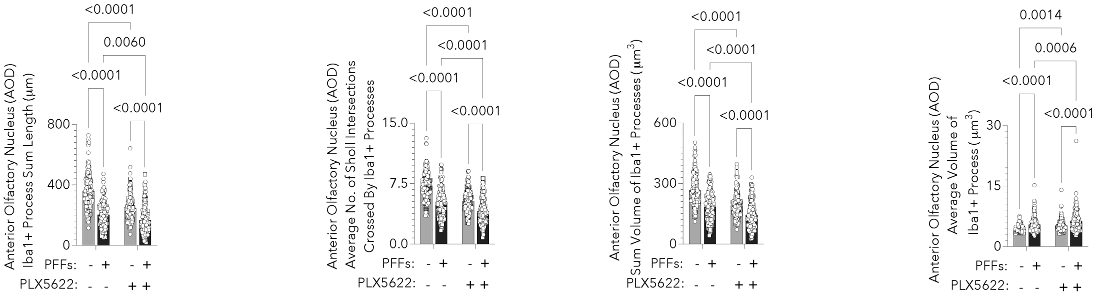


**E**

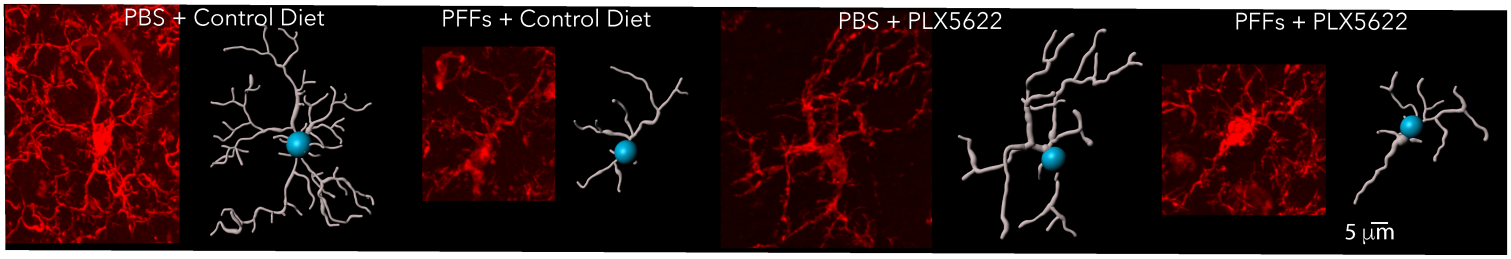


**Figure S14: Imaris Analyses of Myeloid Cell Morphologies and ANOVA Tables for Main Figure 4 (Acute Repopulation Stage)**. Sagittal brain slices from the acute repopulation cohort (7 months after PBS/PFF infusions and 6 weeks after control or PLX5622 diet withdrawal) were stained for microglia/macrophage marker Iba1 ($n$ = 6 mice per group out of 24 total sex-balanced mice; males are squares and females are circles). For exclusion criteria see Methods. Three z stack confocal images of the dorsal subdivisions of the anterior olfactory nucleus (AOD) were captured per mouse, at the same camera and exposure settings on a $Ti_2$ Eclipse inverted A1r confocal microscope under oil immersion at 40× and subjected to Imaris analyses of Iba1+ process sum length, sum area, branch depth, branch level, sum length, number of Sholl intersections crossed (at one-μm intervals), sum volume, and average volume, shown first as the average of three z stacks per mouse (**A-B**) and as individual Iba1+ object processes, per convention in the field (see Methods; **C-D**). Representative Iba1+ cells as collapsed z stacks or Imaris-generated schema are in panel **E**. Data were analyzed by two-way ANOVA/Bonferroni and graphed as scatterplot bar graphs with means ± 95% confidence intervals. $p$ values ≤ 0.1000 are shown, and the alpha threshold for statistical significance equaled 0.0500.

# A

| ANOVA table | SS (Type III) | DF | MS | F (DFn, DFd) | P value |
| --- | --- | --- | --- | --- | --- |
| (Time) | 0.001128 | 2 | 0.0005642 | F (2, 76) = 4.313 | P=0.0168 |
| (Control Chow vs PLX5622 Chow) | 5.844e-005 | 1 | 5.844e-005 | F (1, 76) = 0.4467 | P=0.5059 |
| (PBS vs PFFs) | 0.004092 | 1 | 0.004092 | F (1, 76) = 31.28 | P<0.0001 |
| (Time) x (Control Chow vs PLX5622 Chow) | 0.0002506 | 2 | 0.0001253 | F (2, 76) = 0.9579 | P=0.3883 |
| (Time) x (PBS vs PFFs) | 0.0003611 | 2 | 0.0001806 | F (2, 76) = 1.380 | P=0.2578 |
| (Control Chow vs PLX5622 Chow) x (PBS vs PFFs) | 1.219e-005 | 1 | 1.219e-005 | F (1, 76) = 0.09321 | P=0.7610 |
| (Time) x (Control Chow vs PLX5622 Chow) x (PBS vs PFFs) | 1.284e-005 | 2 | 6.418e-006 | F (2, 76) = 0.04906 | P=0.9522 |
| Residual | 0.009942 | 76 | 0.0001308 | | |

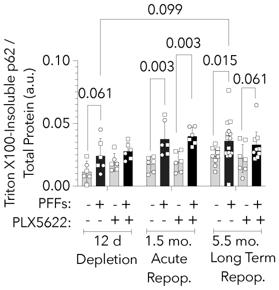


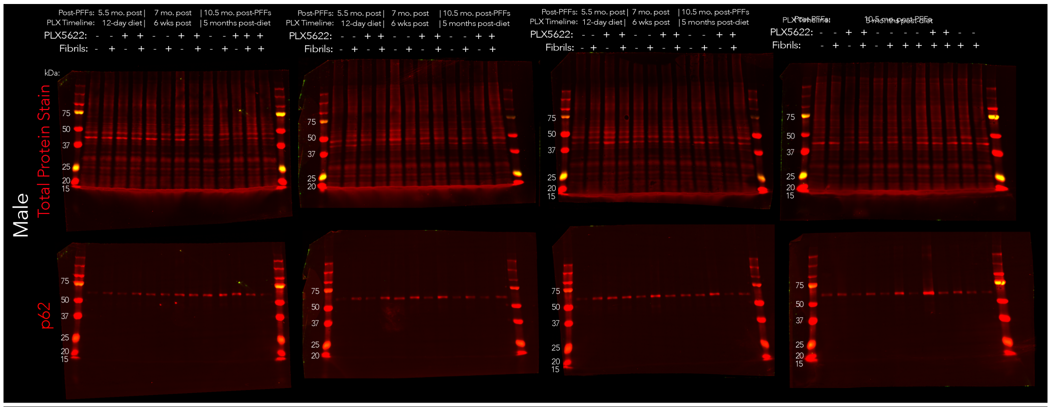


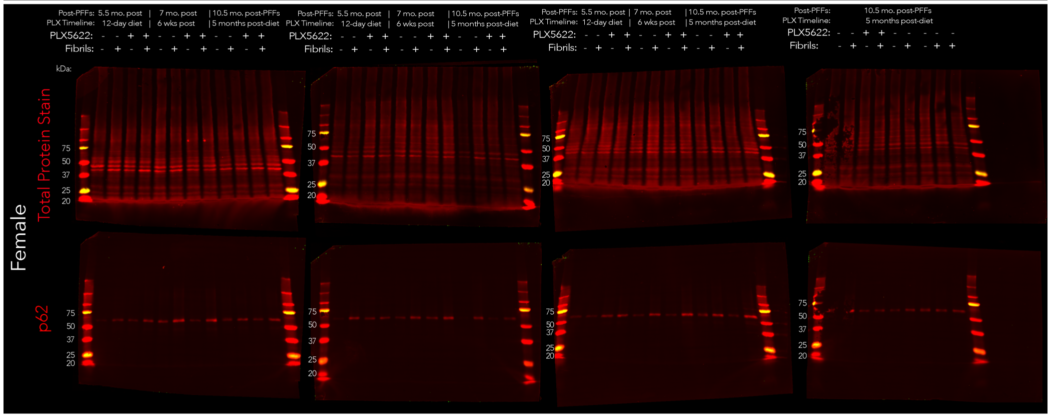


# B

| ANOVA table | SS (Type III) | DF | MS | F (DFn, DFd) | P value |
| --- | --- | --- | --- | --- | --- |
| (Time) | 232.3 | 2 | 116.2 | F (2, 80) = 12.33 | P<0.0001 |
| (Control Chow vs PLX5622 Chow) | 0.5133 | 1 | 0.5133 | F (1, 80) = 0.05450 | P=0.8160 |
| (PBS vs PFFs) | 1276 | 1 | 1276 | F (1, 80) = 135.5 | P<0.0001 |
| (Time) x (Control Chow vs PLX5622 Chow) | 3.851 | 2 | 1.925 | F (2, 80) = 0.2044 | P=0.8155 |
| (Time) x (PBS vs PFFs) | 158.0 | 2 | 78.99 | F (2, 80) = 8.386 | P=0.0005 |
| (Control Chow vs PLX5622 Chow) x (PBS vs PFFs) | 1.249 | 1 | 1.249 | F (1, 80) = 0.1326 | P=0.7167 |
| (Time) x (Control Chow vs PLX5622 Chow) x (PBS vs PFFs) | 3.519 | 2 | 1.760 | F (2, 80) = 0.1868 | P=0.8300 |
| Residual | 753.5 | 80 | 9.419 | | |

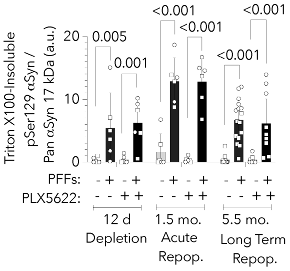


| ANOVA table | SS (Type III) | DF | MS | F (DFn, DFd) | P value |
| --- | --- | --- | --- | --- | --- |
| (Time) | 238.0 | 2 | 119.0 | F (2, 77) = 12.29 | P<0.0001 |
| (Control Chow vs PLX5622 Chow) | 0.3962 | 1 | 0.3962 | F (1, 77) = 0.04091 | P=0.8402 |
| (PBS vs PFFs) | 1275 | 1 | 1275 | F (1, 77) = 131.6 | P<0.0001 |
| (Time) x (Control Chow vs PLX5622 Chow) | 3.759 | 2 | 1.879 | F (2, 77) = 0.1941 | P=0.8240 |
| (Time) x (PBS vs PFFs) | 149.7 | 2 | 74.85 | F (2, 77) = 7.728 | P=0.0009 |
| (Control Chow vs PLX5622 Chow) x (PBS vs PFFs) | 1.053 | 1 | 1.053 | F (1, 77) = 0.1088 | P=0.7425 |
| (Time) x (Control Chow vs PLX5622 Chow) x (PBS vs PFFs) | 3.796 | 2 | 1.898 | F (2, 77) = 0.1959 | P=0.8225 |
| Residual | 745.8 | 77 | 9.685 | | |

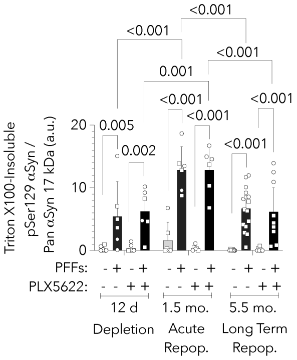


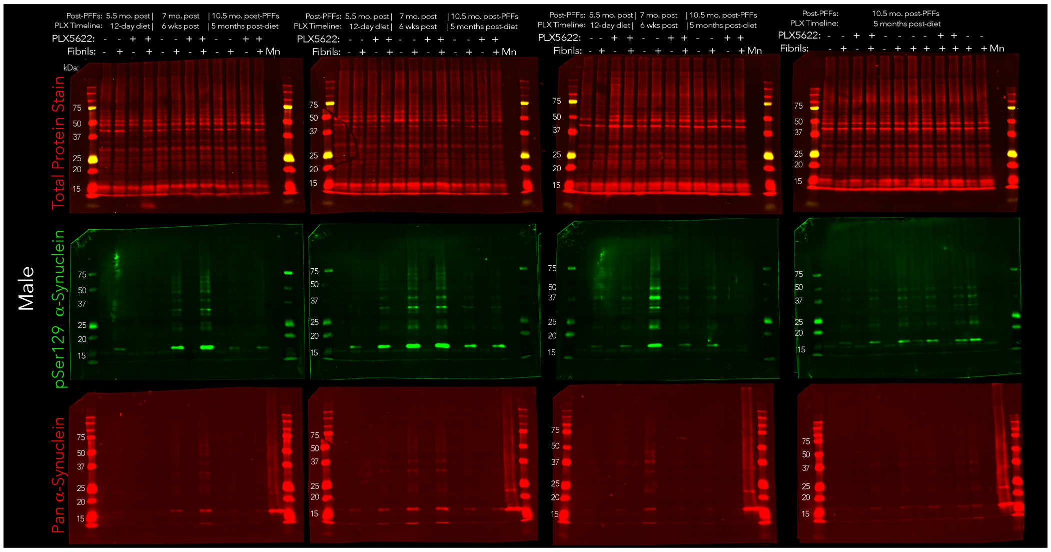


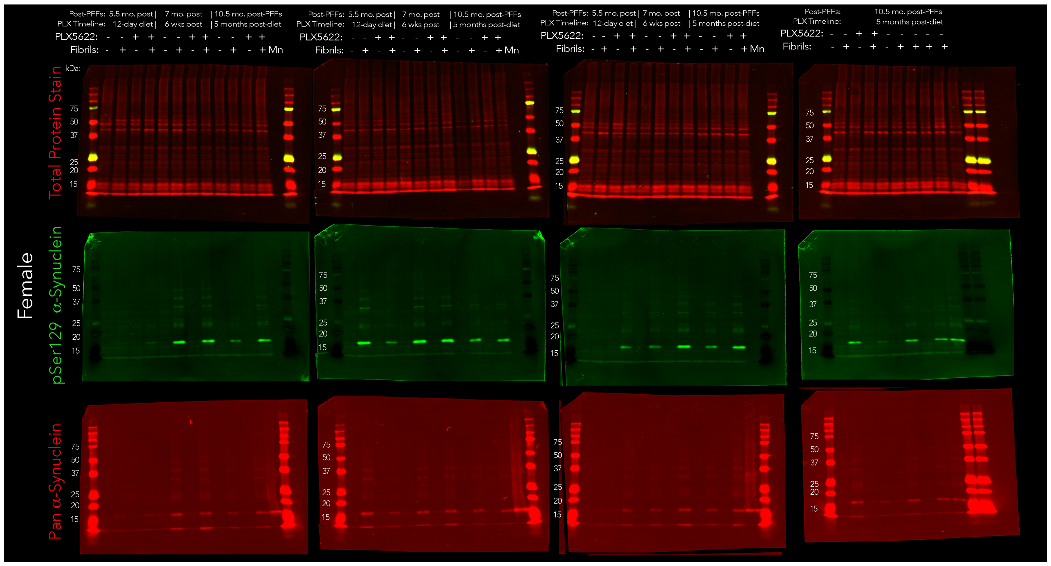

**Figure S15: Complete Sets of αSyn and p62 Blots, and ANOVA Tables for Main Figures 5 and 8 (All Three Stages)**. All ultracentrifuged/fractionated samples from all three staged cohorts were rerun side-by-side on SDS-PAGE to assess insoluble p62 (**A**) and pSer129 αSyn (mAb EPY1536Y) / pan αSyn (Clone Syn1) (**B**) in piriform cortex and amygdala extracts as a function of survival (time), diet, and infusate, using three-way ANOVA/Bonferroni testing in SPSS ($n = 24$ mice, 6 per group for acute depletion and acute repopulation cohorts; 40-44 mice for long term repopulation stage: 9-11 PBS/control diet, 15-16 PFF/control diet, 7-8 PBS/PLX5622, and 9 PFF/PLX5622; males are squares and females are circles). For the exclusion criteria, see Methods. Recombinant αSyn monomers (Mn) were loaded in the last lane of the blots shown in **B**. The pan αSyn band below 15 kDa may be a cleavage product but was not quantified, as full-length αSyn monomers migrate through denaturing gels at ~17 kDa.[2] Data were analyzed by two-way ANOVA/Bonferroni and graphed as scatterplot bar graphs with means ± 95% confidence intervals. $p$ values ≤ 0.1000 are shown, and the alpha threshold for statistical significance equaled 0.0500.

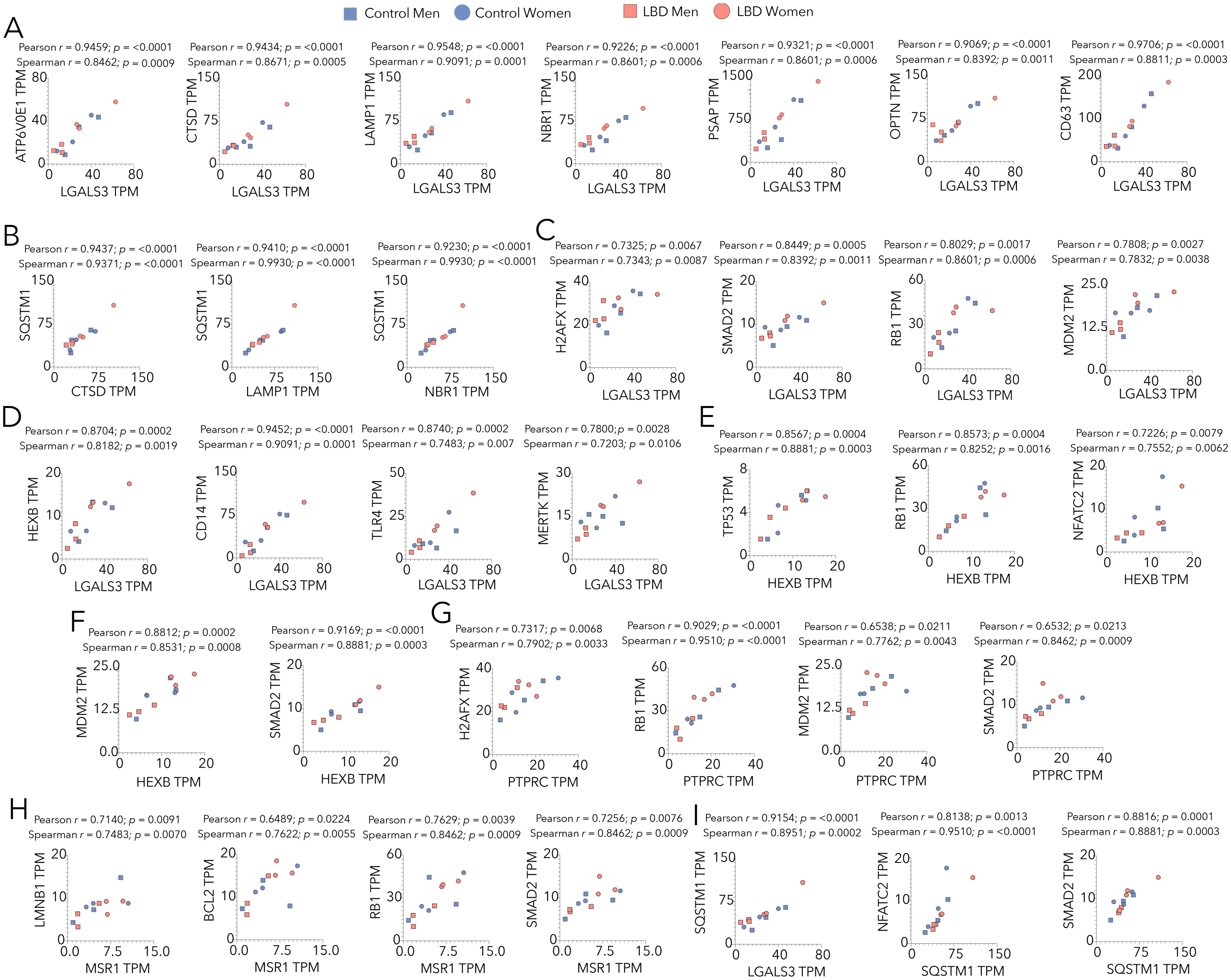


**Figure S16: Correlation Analyses of Human Olfactory Bulb Bulk-RNAseq Data (Related to Figure 9)**. Pearson and Spearman correlations of autophagy- and senescence-related transcripts (**A-C**) and their links with myeloid cell-related transcripts (**D-I**). Transcripts per million (TPMs) were analyzed from our prior bulk RNA-sequencing of the postmortem olfactory bulb of six patients with Lewy body disease and six unaffected controls[3] (publicly available in GSE297212).

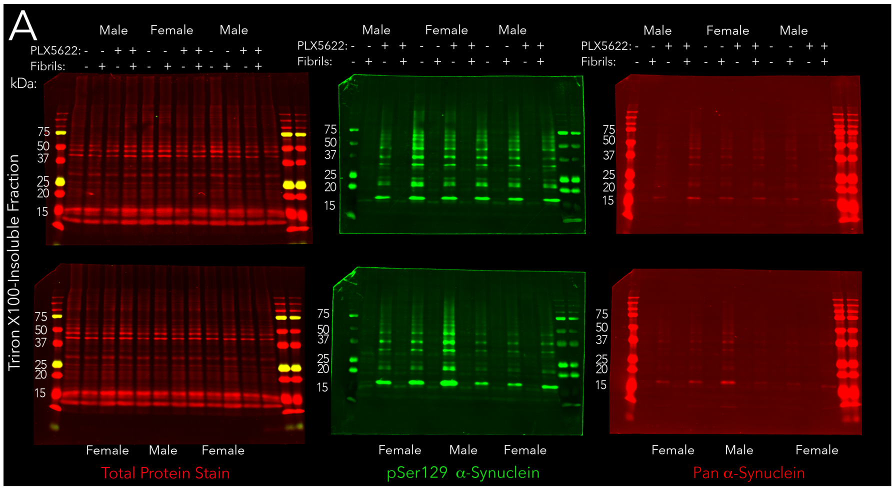


| ANOVA table | SS | DF | MS | F (DFn, DFd) | P value |
| --- | --- | --- | --- | --- | --- |
| Interaction | 5.282e-006 | 1 | 5.282e-006 | F (1, 20) = 0.1748 | P=0.6803 |
| Diet Factor | 6.702e-006 | 1 | 6.702e-006 | F (1, 20) = 0.2218 | P=0.6428 |
| Disease Factor | 0.0004516 | 1 | 0.0004516 | F (1, 20) = 14.94 | P=0.0010 |
| Residual | 0.0006043 | 20 | 3.022e-005 | | |

| ANOVA table | SS (Type III) | DF | MS | F (DFn, DFd) | P value |
| --- | --- | --- | --- | --- | --- |
| Interaction | 7.793e-006 | 1 | 7.793e-006 | F (1, 19) = 2.054 | P=0.1680 |
| Diet Factor | 6.290e-006 | 1 | 6.290e-006 | F (1, 19) = 1.658 | P=0.2133 |
| Disease Factor | 0.0002466 | 1 | 0.0002466 | F (1, 19) = 65.02 | P<0.0001 |
| Residual | 7.207e-005 | 19 | 3.793e-006 | | |

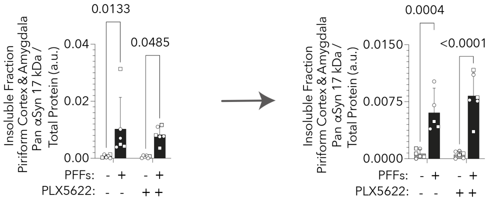


| ANOVA table | SS | DF | MS | F (DFn, DFd) | P value |
| --- | --- | --- | --- | --- | --- |
| Interaction | 0.0005875 | 1 | 0.0005875 | F (1, 20) = 0.1782 | P=0.6775 |
| Diet Factor | 0.0005284 | 1 | 0.0005284 | F (1, 20) = 0.1602 | P=0.6932 |
| Disease Factor | 0.04983 | 1 | 0.04983 | F (1, 20) = 15.11 | P=0.0009 |
| Residual | 0.06595 | 20 | 0.003298 | | |

| ANOVA table | SS | DF | MS | F (DFn, DFd) | P value |
| --- | --- | --- | --- | --- | --- |
| Interaction | 0.002597 | 1 | 0.002597 | F (1, 20) = 0.3011 | P=0.5893 |
| Diet Factor | 0.002576 | 1 | 0.002576 | F (1, 20) = 0.2987 | P=0.5907 |
| Disease Factor | 0.08673 | 1 | 0.08673 | F (1, 20) = 10.05 | P=0.0048 |
| Residual | 0.1725 | 20 | 0.008626 | | |

| ANOVA table | SS (Type III) | DF | MS | F (DFn, DFd) | P value |
| --- | --- | --- | --- | --- | --- |
| Interaction | 0.001433 | 1 | 0.001433 | F (1, 19) = 2.392 | P=0.1384 |
| Diet Factor | 0.001449 | 1 | 0.001449 | F (1, 19) = 2.418 | P=0.1365 |
| Disease Factor | 0.03992 | 1 | 0.03992 | F (1, 19) = 66.62 | P<0.0001 |
| Residual | 0.01138 | 19 | 0.0005992 | | |

| ANOVA table | SS | DF | MS | F (DFn, DFd) | P value |
| --- | --- | --- | --- | --- | --- |
| Interaction | 3.410e-006 | 1 | 3.410e-006 | F (1, 20) = 0.1508 | P=0.7018 |
| Diet Factor | 1.551e-005 | 1 | 1.551e-005 | F (1, 20) = 0.6861 | P=0.4173 |
| Disease Factor | 0.0003722 | 1 | 0.0003722 | F (1, 20) = 16.46 | P=0.0006 |
| Residual | 0.0004521 | 20 | 2.261e-005 | | |

| ANOVA table | SS | DF | MS | F (DFn, DFd) | P value |
| --- | --- | --- | --- | --- | --- |
| Interaction | 0.3701 | 1 | 0.3701 | F (1, 20) = 0.1846 | P=0.6721 |
| Diet Factor | 0.008889 | 1 | 0.008889 | F (1, 20) = 0.004433 | P=0.9476 |
| Disease Factor | 776.5 | 1 | 776.5 | F (1, 20) = 387.3 | P<0.0001 |
| Residual | 40.10 | 20 | 2.005 | | |

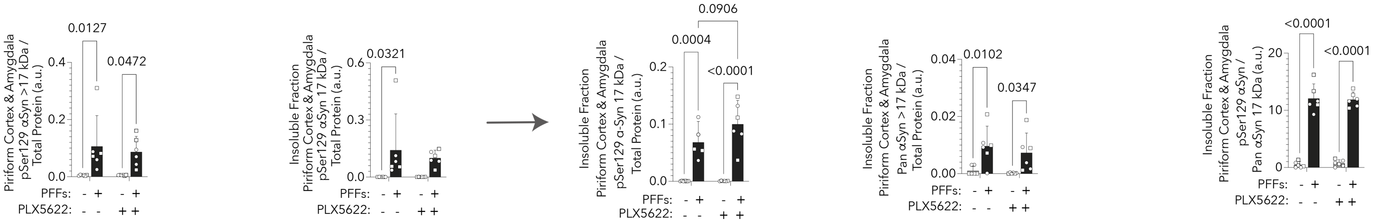


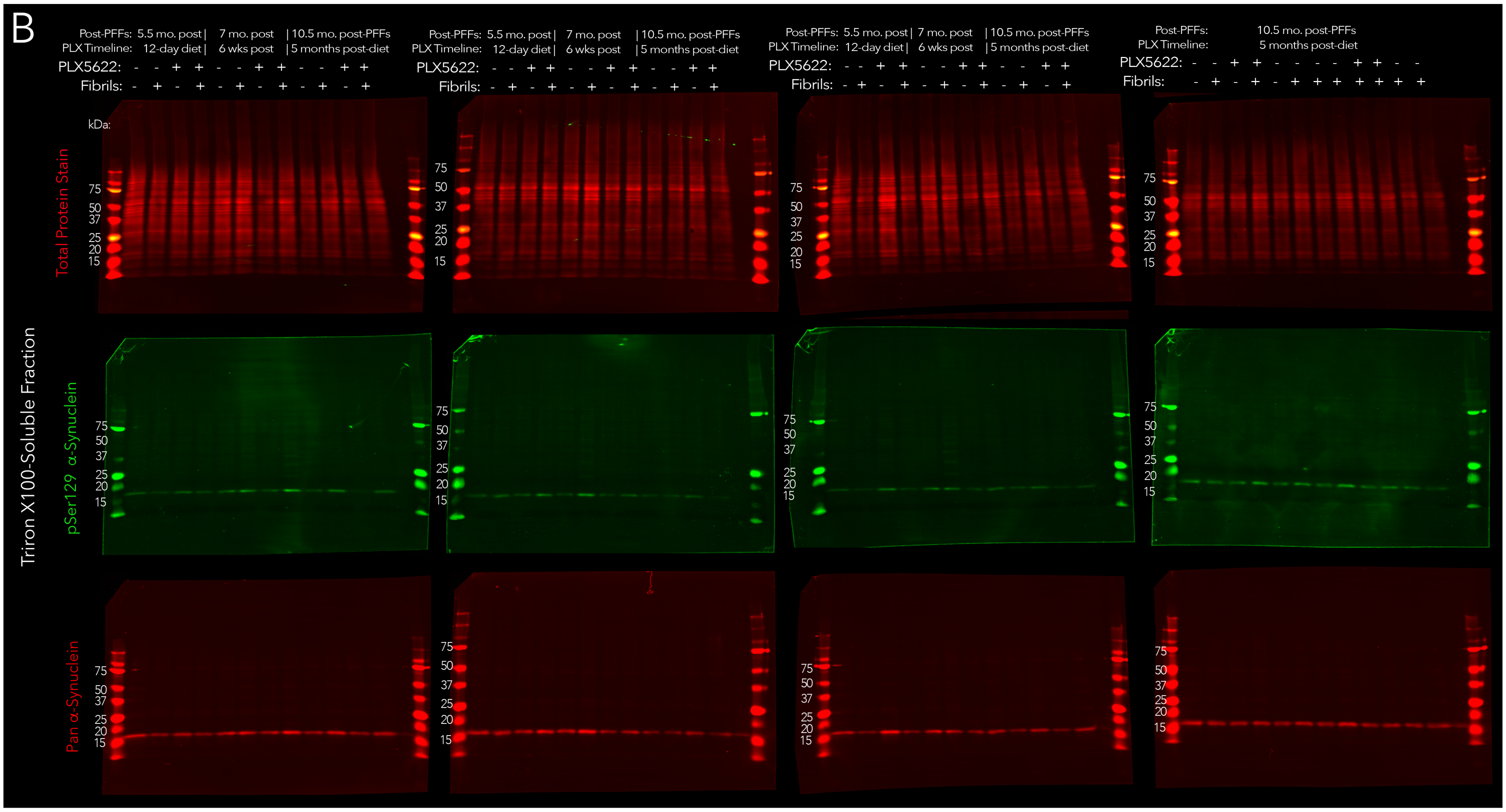


| ANOVA table | SS | DF | MS | F (DFn, DFd) | P value |
| --- | --- | --- | --- | --- | --- |
| Interaction | 4.949e-006 | 1 | 4.949e-006 | F (1, 8) = 4.036 | P=0.0794 |
| Diet Factor | 3.635e-006 | 1 | 3.635e-006 | F (1, 8) = 2.964 | P=0.1234 |
| Disease Factor | 1.523e-005 | 1 | 1.523e-005 | F (1, 8) = 12.42 | P=0.0078 |
| Residual | 9.810e-006 | 8 | 1.226e-006 | | |

| ANOVA table | SS | DF | MS | F (DFn, DFd) | P value |
| --- | --- | --- | --- | --- | --- |
| Interaction | 0.0003792 | 1 | 0.0003792 | F (1, 8) = 2.730 | P=0.1371 |
| Diet Factor | 0.0001646 | 1 | 0.0001646 | F (1, 8) = 1.185 | P=0.3081 |
| Disease Factor | 0.002488 | 1 | 0.002488 | F (1, 8) = 17.91 | P=0.0029 |
| Residual | 0.001111 | 8 | 0.0001389 | | |

| ANOVA table | SS | DF | MS | F (DFn, DFd) | P value |
| --- | --- | --- | --- | --- | --- |
| Interaction | 0.0001187 | 1 | 0.0001187 | F (1, 8) = 1.341 | P=0.2802 |
| Diet Factor | 0.0001545 | 1 | 0.0001545 | F (1, 8) = 1.745 | P=0.2230 |
| Disease Factor | 5.929e-005 | 1 | 5.929e-005 | F (1, 8) = 0.6697 | P=0.4369 |
| Residual | 0.0007082 | 8 | 8.852e-005 | | |

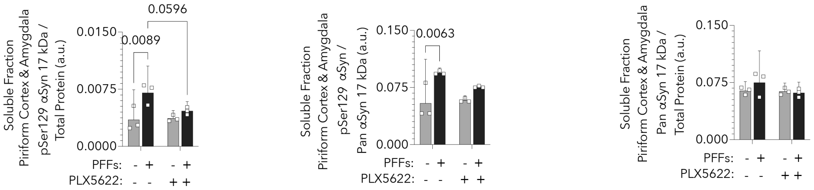

**Figure S17: Complete Sets of αSyn Immunoblots (Insoluble and Soluble Fractions) and ANOVA Tables for Main Figure 3 (Acute Repopulation Stage)**. Eight-month-old CD1 mice were bilaterally infused in the OB/AON with 5 μg PFFs in 1 μL PBS or with 1 μL PBS. Five months later, mice were fed control or PLX5622 (1200 ppm) chow for 12 days and euthanized six weeks after withdrawal of the diet ($n = 6$ per group out of 24 total sex-balanced mice; males are squares and females are circles). See Methods for exclusion criteria. (**A**) Ultracentrifugation and sequential extraction of insoluble αSyn in the piriform cortex and amygdala followed by immunoblotting with pSer129 (mAb EPY1536Y) and pan αSyn antibodies (Clone Syn1). The signal of the ~17 kDa band[2] and bands of higher molecular mass were measured separately, as a fraction of the loading control (REVERT Total Protein). (**B**) Soluble fractions of all three staged cohorts were subjected to SDS-PAGE and immunoblotting with pSer129 (mAb EPY1536Y) and pan αSyn antibodies (Clone Syn1). Male mice of the acute depletion and long-term repopulation stages and female mice of all stages showed high variation in the soluble fraction, with no net change with PLX5622 treatment (not shown). Quantification of the ~17 kDa band[2] as a fraction of the loading control (REVERT Total Protein) is shown for the acute repopulation stage. Data were analyzed by two-way ANOVA/Bonferroni and graphed as scatterplot bar graphs with means ± 95% confidence intervals. $p$ values ≤ 0.1000 are shown, and the alpha threshold for statistical significance equaled 0.0500. Arrows are placed between graphs that show datapoints before (left) and after (right) the Rout outlier test was applied at Q = 1%.

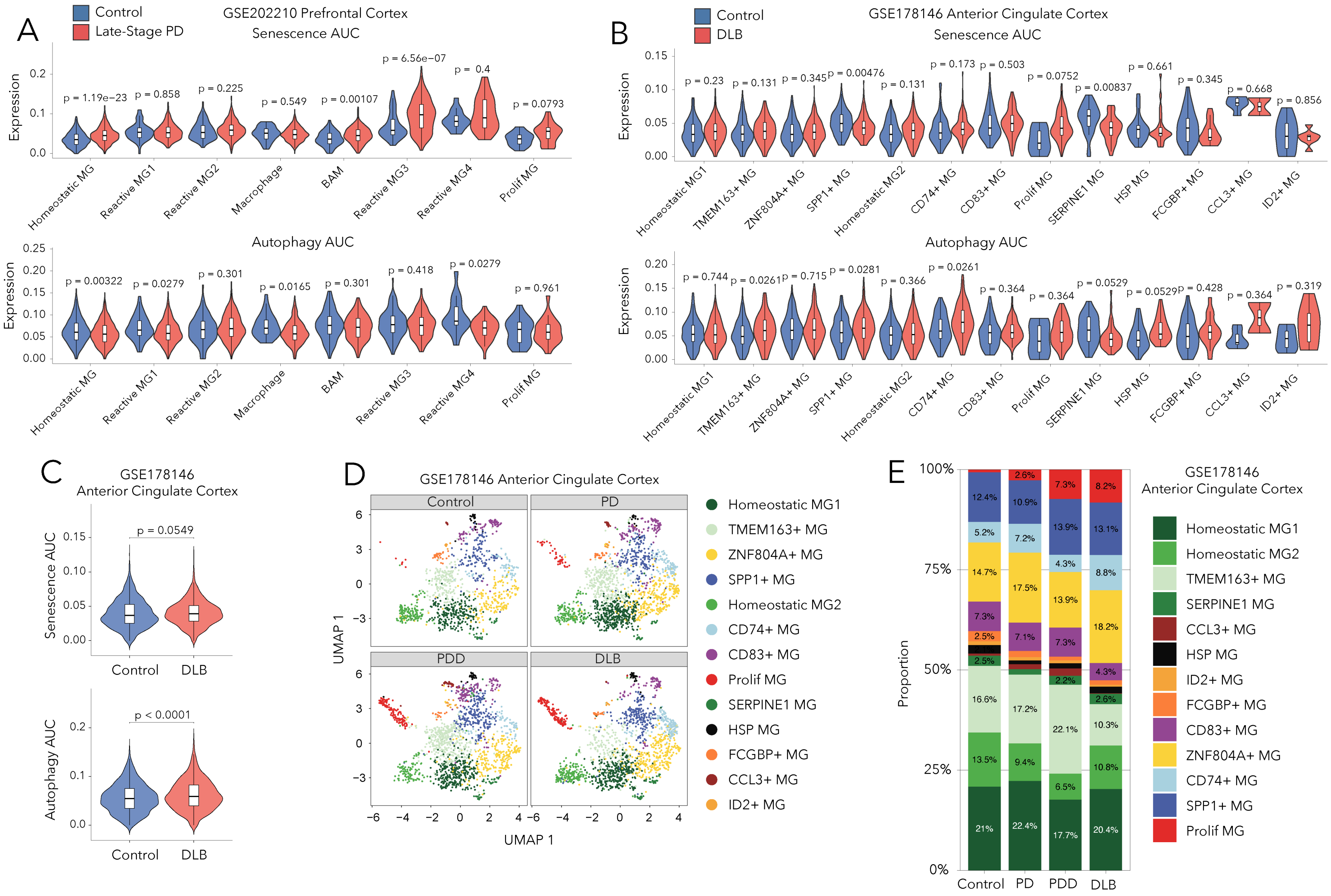


**Figure S18: Transcriptomic Analyses of Human Microglia in Lewy Body Disorders** (**Related to Main Figure 9**). (**A-B**) Violin plots with embedded box-and-whisker plots of AUCell scores of senescence-related[4] or autophagy-related[3] markers (see **Table S3**) within human myeloid single-cell subclusters in the dorsolateral prefrontal cortices of six late-stage PD patients versus six unaffected control subjects[5] (reanalysis of GSE202210) in **A**, or in the anterior cingulate cortices of seven DLB patients versus seven control subjects[6] (reanalysis of GSE178146) in **B**. (**C**) Violin plots of AUCell scores of senescence-related[4] or autophagy-related[3] markers in all microglial single-cell subclusters from DLB versus control samples in GSE178146. Panels **A-C** include the two-tailed *p* values of Mann-Whitney *U* tests (Bonferroni-adjusted in **A-B**). (**D-E**) Subclustering of single microglia in Uniform Manifold Approximation and Projection (UMAP) scatterplots and % microglial cells per subcluster, based on our reanalysis of GSE178146. Microglia, MG; Parkinson’s disease, PD; dementia with Lewy bodies, DLB. See Methods for analytic details.

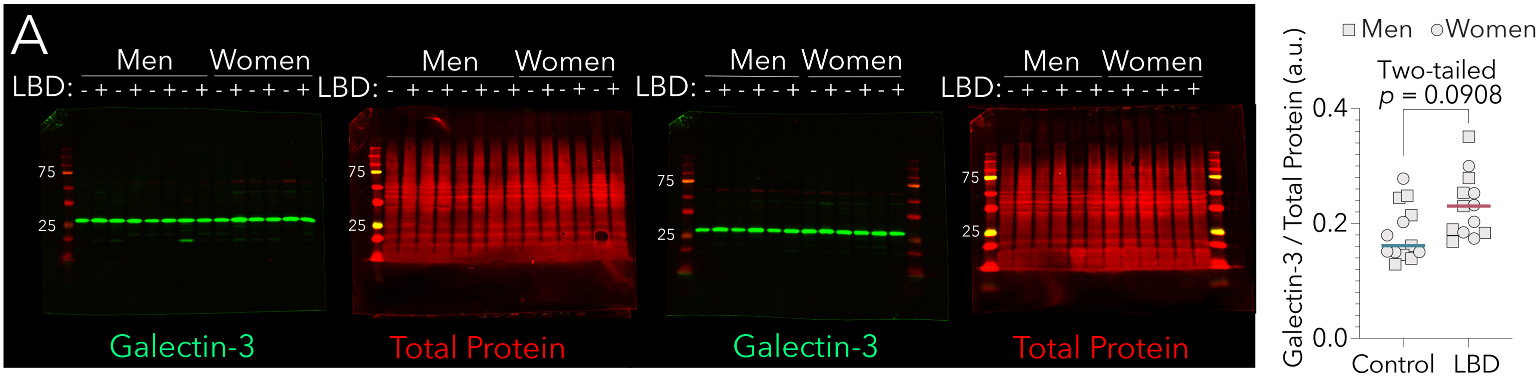


**Figure S19: Complete Sets of Galectin-3 Immunoblots on Human Olfactory Bulb Samples (Related to Figure 10E).** (**A**) Human OB/AON tissue extracts (control and LBD patients, $n = 26$; 13 per group) were run on SDS-PAGE to assess galectin-3 (~28 kDa band) as a fraction of the loading control (REVERT Total Protein). Data are graphed as scatterplots (medians in blue and red) analyzed by the two-tailed Mann-Whitney $U$ test. Demographic details of patients are in **Table S4.** Blots were also labeled in the 700 nm channel for p62 (faint red band), but no statistically significant changes in p62 were noted in these whole-fraction lysates. Blots were slightly brightened relative to the ones in the main text to visualize membrane boundaries.

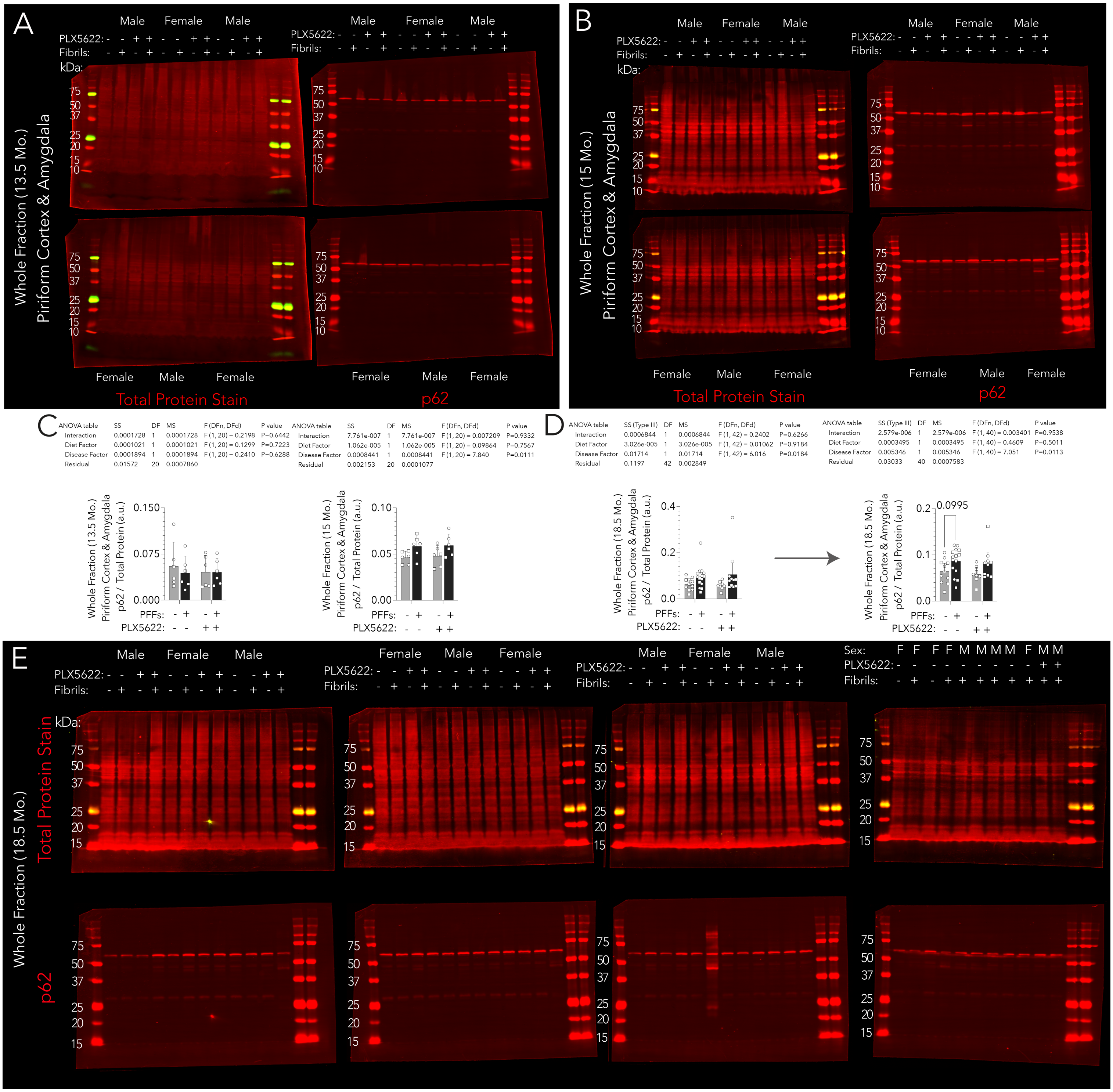


**C**

| ANOVA table | SS | DF | MS | F (DFn, DFd) | P value |
|---|---|---|---|---|---|
| Interaction | 0.0001728 | 1 | 0.0001728 | F (1, 20) = 0.2198 | P=0.6442 |
| Diet Factor | 0.0001021 | 1 | 0.0001021 | F (1, 20) = 0.1299 | P=0.7223 |
| Disease Factor | 0.0001894 | 1 | 0.0001894 | F (1, 20) = 0.2410 | P=0.6288 |
| Residual | 0.01572 | 20 | 0.0007860 | | |

| ANOVA table | SS | DF | MS | F (DFn, DFd) | P value |
|---|---|---|---|---|---|
| Interaction | 7.761e-007 | 1 | 7.761e-007 | F (1, 20) = 0.007209 | P=0.9332 |
| Diet Factor | 1.062e-005 | 1 | 1.062e-005 | F (1, 20) = 0.09864 | P=0.7567 |
| Disease Factor | 0.0008441 | 1 | 0.0008441 | F (1, 20) = 7.840 | P=0.0111 |
| Residual | 0.002153 | 20 | 0.0001077 | | |

**D**

| ANOVA table | SS (Type III) | DF | MS | F (DFn, DFd) | P value |
|---|---|---|---|---|---|
| Interaction | 0.0006844 | 1 | 0.0006844 | F (1, 42) = 0.2402 | P=0.6266 |
| Diet Factor | 3.026e-005 | 1 | 3.026e-005 | F (1, 42) = 0.01062 | P=0.9184 |
| Disease Factor | 0.01714 | 1 | 0.01714 | F (1, 42) = 6.016 | P=0.0184 |
| Residual | 0.1197 | 42 | 0.002849 | | |

| ANOVA table | SS (Type III) | DF | MS | F (DFn, DFd) | P value |
|---|---|---|---|---|---|
| Interaction | 2.579e-006 | 1 | 2.579e-006 | F (1, 40) = 0.003401 | P=0.9538 |
| Diet Factor | 0.0003495 | 1 | 0.0003495 | F (1, 40) = 0.4609 | P=0.5011 |
| Disease Factor | 0.005346 | 1 | 0.005346 | F (1, 40) = 7.051 | P=0.0113 |
| Residual | 0.03033 | 40 | 0.0007583 | | |

**Figure S20: Complete Sets of p62 Whole Fraction Immunoblots and ANOVA Tables for Main Figure 8.** (**A**) Piriform cortex and amygdala tissue extracts from the acute depletion stage cohort (5.5 months after PBS/PFF infusions and following 12 days of control/PLX5622 diet administration) were subjected to SDS-PAGE and immunoblotting for p62 (~62 kDa) as a fraction of the loading control (REVERT Total Protein; $n = 6$ sex-balanced mice per group for a total $n$ of 24). (**B**) Piriform cortex and amygdala tissue extracts from the acute repopulation cohort (7 months after PBS/PFF infusions and 6 weeks after control/PLX5622 diet withdrawal) were subjected to SDS-PAGE and immunoblotting for p62 (~62 kDa) as a fraction of the loading control (REVERT Total Protein; $n = 6$ sex-balanced mice per group for a total $n$ of 24). (**C**) Two-way ANOVA of the depletion and acute repopulation stage cohorts shown in **A** and **B**. (**D-E**) Piriform cortex and amygdala tissue extracts from the long-term repopulation cohort (10.5 months after PBS/PFF infusions and 5 months after control/PLX5622 diet withdrawal) were subjected to SDS-PAGE and immunoblotting for p62 (~62 kDa) as a fraction of the loading control (REVERT Total Protein; $n = 11$ PBS/control diet, 16 PFF/control diet, 8 PBS/PLX5622, 11 PFF/PLX5622 mice). For exclusion criteria and premature deaths, see the Methods section and **Table S1**.
